# Environment and anthropogenic selection jointly predict microbiome organization in sourdough

**DOI:** 10.64898/2026.12.08.772330

**Authors:** Annina R. Meyer, Jan Patrick Tan, Michelle Neugebauer, Rodrigo Hernandez Velazquez, Vinzent Risch, Larissa Kälin, Nima Fouladi Ghareshiran, Thomas Gettemans, Chiara Viretto, Emanuela-Catalina Ionetic, Medana Zamfir, Stefan Weckx, Luc De Vuyst, Rossana Coda, Laura Nyström, Nicholas A. Bokulich

## Abstract

Human-managed microbial ecosystems experience strong anthropogenic selection, yet the persistence of environmental information and its relevance for community function remain unresolved. Combining co-designed citizen science with a sequencing-efficient hybrid multi-omics framework, we analyzed 660 European sourdoughs, integrating microbial, metabolomic, environmental and fermentation data. Despite repeated propagation and heterogeneous household practices, sourdough ecosystems retained pronounced environmental signatures across spatial, seasonal and functional dimensions. Environmentally associated fungi exhibited the strongest geographic signatures, although their ecological and functional relevance within sourdough remains uncharacterized, whereas bacterial communities were more closely associated with fermentation practices. Nevertheless, microbial communities formed five recurring ecological configurations extending across functional potential and biosynthetic repertoires, with selective associations with metabolomic profiles and sensory phenotypes. These findings reveal three interconnected ecological patterns in human-managed food fermentation ecosystems: environmental information persists despite anthropogenic selection, microbial communities organize into recurring ecological configurations, and these configurations are reflected across functional and phenotypic states.

## Introduction

Microbial communities are structured by environmental filtering, dispersal limitation and host-associated selection. Biogeographic studies spanning soil, marine and host-associated habitats have consistently identified environmental gradients as major determinants of microbial community composition^1^. Yet, whether environmental signatures persist in human-maintained microbial ecosystems, such as in food production, remains less understood, as recurrent anthropogenic selection may reinforce, modify or override environmental influences.

Fermented foods provide a tractable model for investigating environmental and anthropogenic selection. Compared with other human-managed microbial ecosystems such as built environments, fermentations undergo rapid microbial growth and repeated community assembly through dispersal and ecological filtering^2^. Sourdough starters are particularly informative because repeated backslopping imposes recurrent selection while introducing microorganisms through freshly added flour, water, the surrounding built environment and human handling^3,4^. This provides an opportunity to investigate whether environmental source information persists despite sustained anthropogenic selection and whether distinct microbial assemblages are associated with differences in fermentation function. Disentangling household-scale fermentation practices from geographic, climatic and sociocultural influences requires extensive sampling, while linking these processes to ecosystem function additionally requires integrating taxonomic, functional and metabolomic information.

Achieving such integration at continental scale presents substantial methodological challenges. Although marker-gene sequencing enables large-scale surveys, obtaining high-resolution multi-omics datasets for every sample remains prohibitively expensive^5^, limiting the scalability of multi-omics studies. Combining representative shotgun metagenomic sequencing with predictive multi-omics integration offers a scalable alternative to integrating functional information while reducing sequencing requirements, whereas citizen science (CS) enables geographically distributed sampling and metadata collection at scales rarely achievable through conventional laboratory studies^6^.

Here, we combine continent-wide CS with a data-guided, sequencing-efficient hybrid multi-omics framework to investigate environmental and anthropogenic influences on sourdough microbiomes. Integrating amplicon sequencing, shotgun metagenomics, metabolomics and extensive environmental and fermentation metadata, we examine associations between geographic, climatic, sociocultural and fermentation-related factors and microbial community composition and diversity. We further investigate recurring microbial community configurations and their relationships with functional potential, metabolic signatures, sensory characteristics and biosynthetic repertoires. Together, our study provides a framework for investigating environmental persistence under recurrent anthropogenic selection and its interplay with microbial community organization and ecosystem function.

## Results

### Citizen science enables continental-scale multi-omics of sourdough ecosystems

Building on the HealthFerm sourdough initiative^7^, we established a CS framework and collected 660 sourdoughs across 19 European countries, accompanied by standardized participant metadata on ingredients, fermentation practices, indoor environments and sociocultural factors, and complemented by agricultural, climatic and environmental datasets (Table S1). Samples were characterized using bacterial 16S rRNA (v4) gene and fungal internal transcribed spacer (ITS1) sequencing, untargeted liquid chromatography-tandem mass spectrometry (LC-MS/MS) metabolomics and targeted shotgun metagenomics (Fig. 1a).

**Figure 1.**
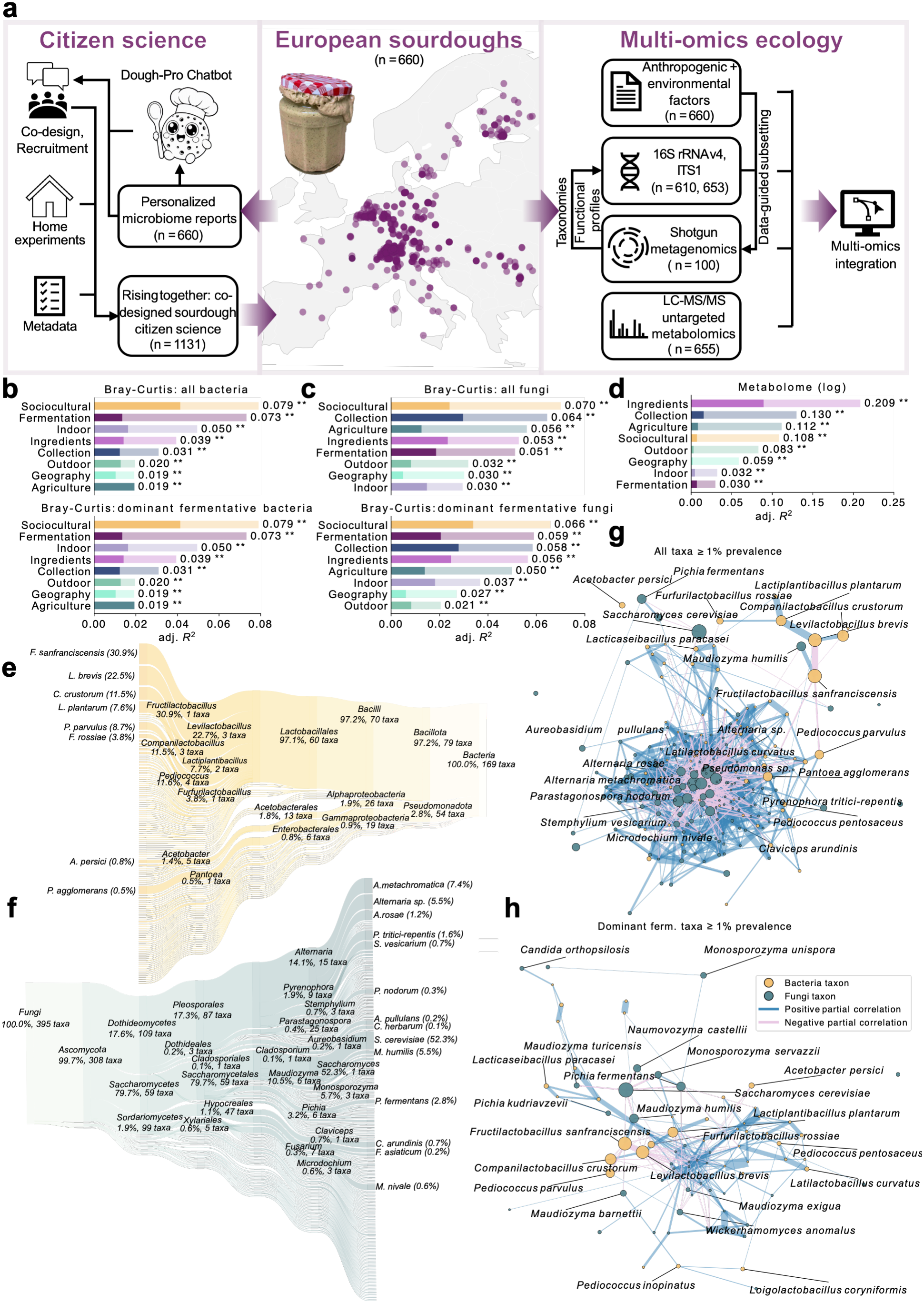
Closed-loop citizen science enables continental-scale multi-omics analysis of sourdough ecosystems. **a**, Overview of the multi-omics framework integrating citizen science, representative shotgun metagenomic sequencing, predictive extrapolation, and environmental modelling. **b-d**, Distance-based redundancy analysis (dbRDA) and blockwise variance partitioning of bacterial communities (**b**; Bray-Curtis dissimilarities of 16S V4 k-mer profiles), fungal communities (**c**; Bray-Curtis dissimilarities of ITS k-mer profiles), and LC-MS/MS metabolomic profiles (**d**; Euclidean distances of log-transformed metabolite intensities). Bacterial and fungal analyses include all taxa (top) or dominant fermentative taxa (bottom; Lactobacillales and Acetobacterales for bacteria, Saccharomycetales and Debaryomycetales for fungi). Metadata variables were grouped into eight conceptual blocks: ingredients, fermentation, sociocultural, agriculture, indoor, outdoor, geography, and collection bias. Marginal (total) and unique (adjusted for other blocks) effect sizes are shown, with significance indicated for marginal effects after Benjamini-Hochberg false discovery rate (BH-FDR) correction (P values: * < 0.05, ** < 0.01, *** < 0.001). **e,f**, Sankey diagrams highlighting core bacterial **(e)** and fungal **(f)** clades. Branch widths reflect weighted prevalence-abundance importance (core score; Eq. 8), while node labels indicate mean relative abundance (%) and the number of taxa within each clade. **g,h**, Sparse cross-kingdom conditional association networks inferred using graphical lasso on centered log-ratio (CLR)-transformed abundances of all taxa (n = 603) **(g)** or dominant fermentative taxa (n = 593) (**h**). Edges represent non-zero partial correlations, with widths proportional to association strength; node size reflects core score (Eq. 8).

Additionally, we implemented closed-loop CS connecting participatory study design and sample contribution with individualized feedback of microbiome results (Fig. 1a). Personalized multilingual reports and an interactive chatbot enabled participants to explore their sourdough microbiomes in the context of the wider cohort (Fig. S1; Supplementary Notes).

### Fermentation practices and environmental exposures jointly structure sourdough microbiomes

Environmental and anthropogenic factors showed distinct associations across sourdough omics layers (Fig. 1b-d; Fig. S2). Bacterial community composition exhibited the strongest marginal associations with sociocultural (R² = 0.079), fermentation (R² = 0.073) and indoor environmental factors (R² = 0.050; Fig. 1b). In contrast, fungal communities showed stronger associations with sociocultural (R² = 0.070), agricultural (R² = 0.056) and ingredient-related factors (R² = 0.053; Fig. 1c). Metabolomic profiles were predominantly associated with ingredients (R² = 0.209), followed by agricultural (R² = 0.111) and sociocultural factors (R² = 0.108; Fig. 1d).

Fermentation temperature, backslopping frequency, dough age, flour type, milling grade and inoculum fraction consistently ranked among the strongest predictors of microbial diversity and metabolomic composition (Fig. S3-S6). Fungal communities and metabolomes additionally exhibited associations with broader environmental factors, including fungicide use, organic farming area, biodiversity proxies and population density (Fig. S3; Fig. S5-S6). Geographic position was significantly associated with all omics layers, with stronger associations for fungi than bacteria, while country of origin ranked among the strongest individual predictors of microbial and metabolomic variation (Fig. S4-S6).

Across microbial datasets, Bray-Curtis dissimilarities generally captured more metadata-associated variation than Jaccard distances (Fig. S2), suggesting that differences in relative abundance contribute substantially to ecosystem differentiation beyond taxon turnover alone. Collection-associated factors, including transport duration and processing batch, showed comparatively modest associations, particularly for metabolomic profiles (Fig. S4-S6), consistent with previous controlled transport experiments^8^.

### Data-guided hybrid sequencing improves taxonomic resolution at scale

We developed a hybrid sequencing framework combining representative sample selection with metagenome-informed taxonomic weights for marker-gene classification. Using microbiota-based k-medoids clustering with genetic algorithm optimization to balance microbial diversity, geographic representation and metadata coverage (Fig. S7), we selected 100 sourdoughs for metagenome sequencing while retaining the diversity and metadata distributions of the full cohort (Fig. S8).

Metagenome-derived taxonomic profiles from reads, contigs and metagenome-assembled genomes (MAGs) were subsequently used to generate sourdough-specific priors for naïve Bayes classifiers (Fig. S9a)^9,10^. For bacteria, the proportion of amplicon sequence variants (ASVs) assigned at species level increased from 25.1% with uniform priors to 73.8% with average taxonomic priors and 76.7% with metagenome-informed priors (Fig. S9b,c). Metagenome-informed weighting additionally increased concordance between amplicon- and shotgun-derived species profiles, with abundance correlations increasing from 0.88-0.90 with uniform priors and 0.90-0.92 with average priors to 0.94-0.97 with metagenome-derived priors (Fig. S9e). Fungal ITS ASV species-level classification similarly improved from 78.9% to 93.3% using sourdough-weighted classifiers (Fig. S10-S12).

### Microbial dominance and network centrality diverge in sourdough microbiomes

Using a composite prevalence-abundance metric (core score; Eq. 8; Fig. 1e,f), we identified bacterial communities dominated by Lactobacillaceae (∼97% of reads), with *Fructilactobacillus sanfranciscensis, Levilactobacillus brevis, Lactiplantibacillus plantarum, Pediococcus parvulus* and *Furfurilactobacillus rossiae* among the highest-scoring core species (Fig. 1e). Notably, *Companilactobacillus crustorum* also emerged as a core species, extending previous descriptions of core sourdough microbiota^3^.

Fungal communities were dominated by Saccharomycetales (79.7%) but retained substantial non-Saccharomycetales diversity. Pleosporales alone accounted for 17.3% of fungal reads and comprised 87 taxa, including *Alternaria* (14.1%) and *Pyrenophora* (1.9%) (Fig. 1f). Fungal trait annotations identified prevalent filamentous fungi, many classified as plant-associated pathogens (Fig. S14), suggesting persistent signatures from flour- or environment-associated fungi.

Sparse cross-kingdom association networks revealed a contrasting pattern: dominant fermentative taxa generally occupied peripheral positions, whereas non-Saccharomycetales fungi formed densely connected modules (Fig. 1g; Fig. S15a,b,e,f). This pattern persisted in networks restricted to fermentative taxa, where highly abundant species were generally less central than lower-abundance (but prevalent) community members (Fig. 1h; Fig. S15c,d,g,h). Non-*Saccharomyces* fungi exhibited greater centrality in household sourdoughs, while fermentations from professional bakers showed denser association networks (Fig. S15). Notably, *F. sanfranciscensis* showed predominantly negative associations, except with *Maudiozyma humilis* (Fig. 1g,h), consistent with previous observations^3,11^.

### Fungal communities encode biogeographic structure more strongly than bacterial communities

Random forest (RF) models predicted country of origin more accurately than flour type across data layers (Fig. 2a; Fig. S16). Fungal profiles substantially outperformed bacterial profiles in geographic prediction (macro-averaged area under the receiver operating characteristic curve (macro-AUC) = 0.80 versus ∼0.59), while metadata achieved the highest predictive performance (macro-AUC = 0.89). Restricting fungal profiles to dominant fermentative fungi reduced geographic predictive performance to a macro-AUC of 0.61, indicating that fungi outside the dominant fermentative orders contributed substantially to geographic discrimination. Model interpretation via SHapley Additive exPlanations (SHAP) analysis further highlighted regionally informative non-Saccharomycetales taxa, including *Alternaria, Stemphylium* and *Septoriella* in Finland (northern Europe), and *Cladosporium* and *Microdochium* in Switzerland (central Europe; Fig. 2b,c).

**Figure 2.**
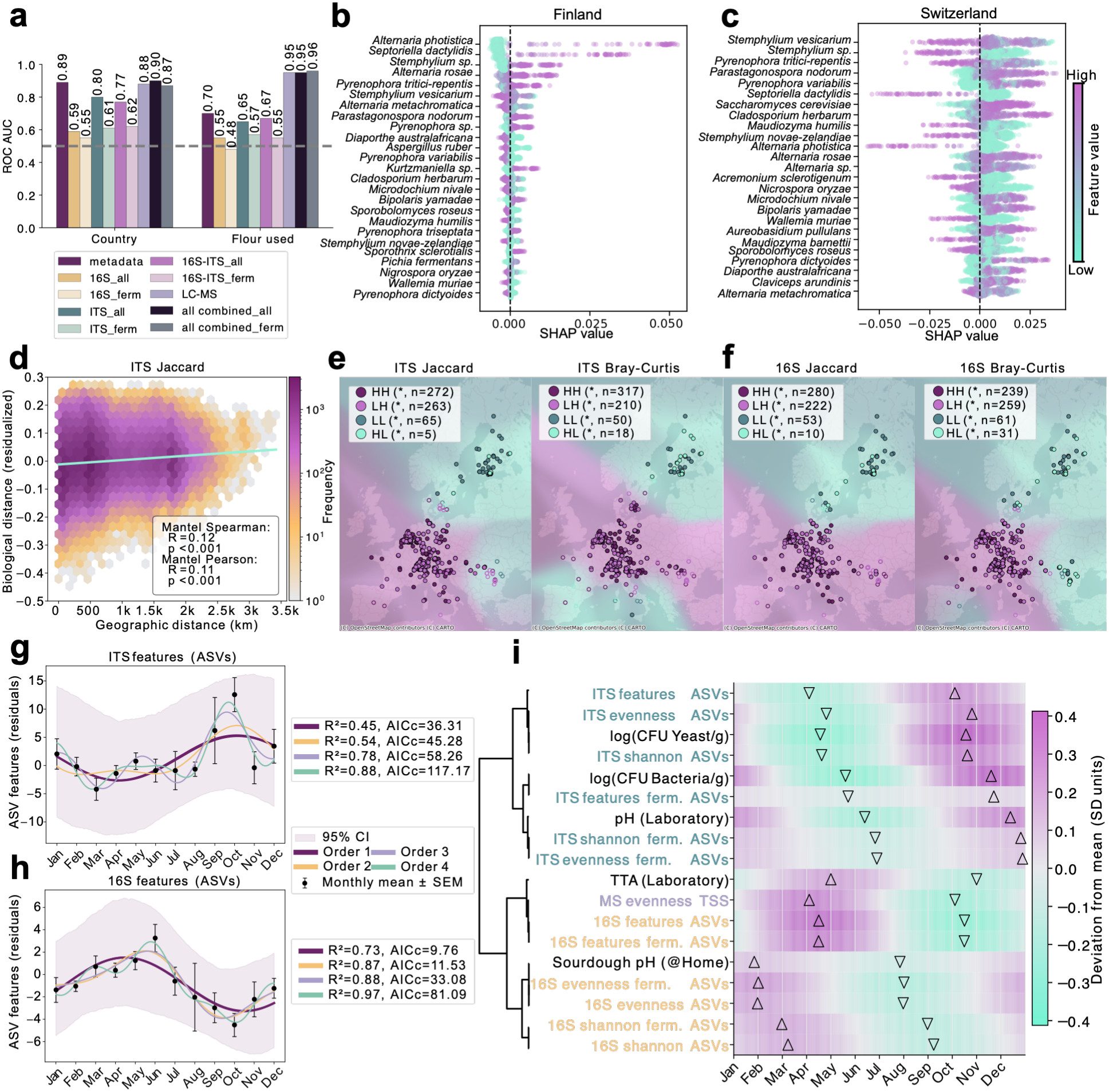
Biogeographic structure and seasonal dynamics of sourdough ecosystems. **a**, Random forest classification performance (ROC AUC) for predicting country of origin and flour type using metadata, bacterial (16S), fungal (ITS), combined microbial, metabolomic (LC-MS/MS), and integrated multi-omics profiles. Microbial models include all taxa (_all) or only dominant fermentative taxa (_ferm; Lactobacillales, Acetobacterales, Saccharomycetales, and Debaryomycetales). **b,c**, Class-specific SHAP feature attributions for fungal ITS models predicting country of origin, showing the highest-ranking features by mean absolute SHAP value for Finland **(b)** and Switzerland **(c)**. **d**, Fungal distance-decay relationship between geographic distance (km) and Jaccard dissimilarity, shown at OTU resolution (strongest correlation across taxonomic resolutions; Fig. S17). **e,f**, Local spatial autocorrelation (Local Moran’s I) and inferred pan-European gradients in fungal **(e)** and bacterial **(f)** beta-diversity, based on Jaccard and Bray-Curtis dissimilarities of amplicon sequence variant (ASV) profiles. Local high diversity hot spots indicate high local dissimilarity surrounded by high values (HH) or low values (LH), whereas cold spots indicate low local dissimilarity surrounded by low values (LL) or high values (HL). **g,h**, Seasonal variation in fungal **(g)** and bacterial **(h)** diversity fitted using first-order Fourier models, selected based on month-level R² and corrected Akaike information criterion (AICc). Shaded areas indicate bootstrapped 95% confidence intervals. **i**, Clustering of seasonal patterns across fungal and bacterial diversity metrics and associated ecosystem properties, including culturable microbial counts (CFU), pH, total titratable acidity (TTA) and metabolomic evenness. Triangles indicate months of seasonal maxima and minima.

Distance-decay analyses further supported stronger fungal spatial structuring (Fig. 2d; Fig. S17). Fungal community dissimilarity increased significantly with geographic distance even after adjustment for fermentation and ingredient-related covariates (Fig. S17c vs. d), particularly for presence-absence-based Jaccard distances (R² up to 0.11; P < 0.05), whereas bacterial communities exhibited no significant distance-decay relationships (Fig. S17a,b). Local spatial autocorrelation analyses further revealed geographically structured variation in microbial beta-diversity, with clusters of lower local dissimilarity in northern Europe and higher local dissimilarity across parts of central and southern Europe (Fig. 2e,f; Fig. S18). Metabolomic profiles also exhibited significant, albeit weaker, geographic structuring (Fig. S17e,f), raising the possibility that spatially structured microbial communities and metabolic profiles reflect shared environmental or ingredient-associated influences.

### Seasonal signatures emerge across microbial and fermentation phenotypes

Confounder-adjusted Fourier regression identified seasonal variation in microbial, metabolic and physicochemical measurements, suggesting seasonally varying environmental influences (Fig. 2g-i; Fig. S19-S21). Fungal and bacterial richness followed opposing seasonal patterns: fungal richness peaked in autumn and declined toward spring (R² = 0.45; Fig. 2g), whereas bacterial richness peaked in spring and reached its minimum in autumn (R² = 0.73; Fig. 2h).

Across data layers, seasonal trajectories clustered into temporally aligned patterns between diversity, colony-forming units (CFUs), and total titratable acidity (TTA) (Fig. 2i). Seasonal amplitudes tended to increase with latitude, although these trends were not statistically significant (Fig. S22).

### Microbial community classes recur amid geographic differentiation

Despite detectable environmental and anthropogenic associations, measured metadata explained only a limited fraction of microbiome variation. Clustering bacterial and fungal profiles of dominant fermentative taxa identified five recurring sourdough community classes (Fig. 3a; Fig. S23), suggesting convergence toward distinct compositional configurations. These classes were broadly distributed across Europe, with limited geographic differentiation apart from a southern skew in class 4 (Fig. 3b,c; Fig. S24). Class membership was not associated with transport duration or distance, although class 4 was associated with higher shipment temperatures (Fig. S24).

**Figure 3.**
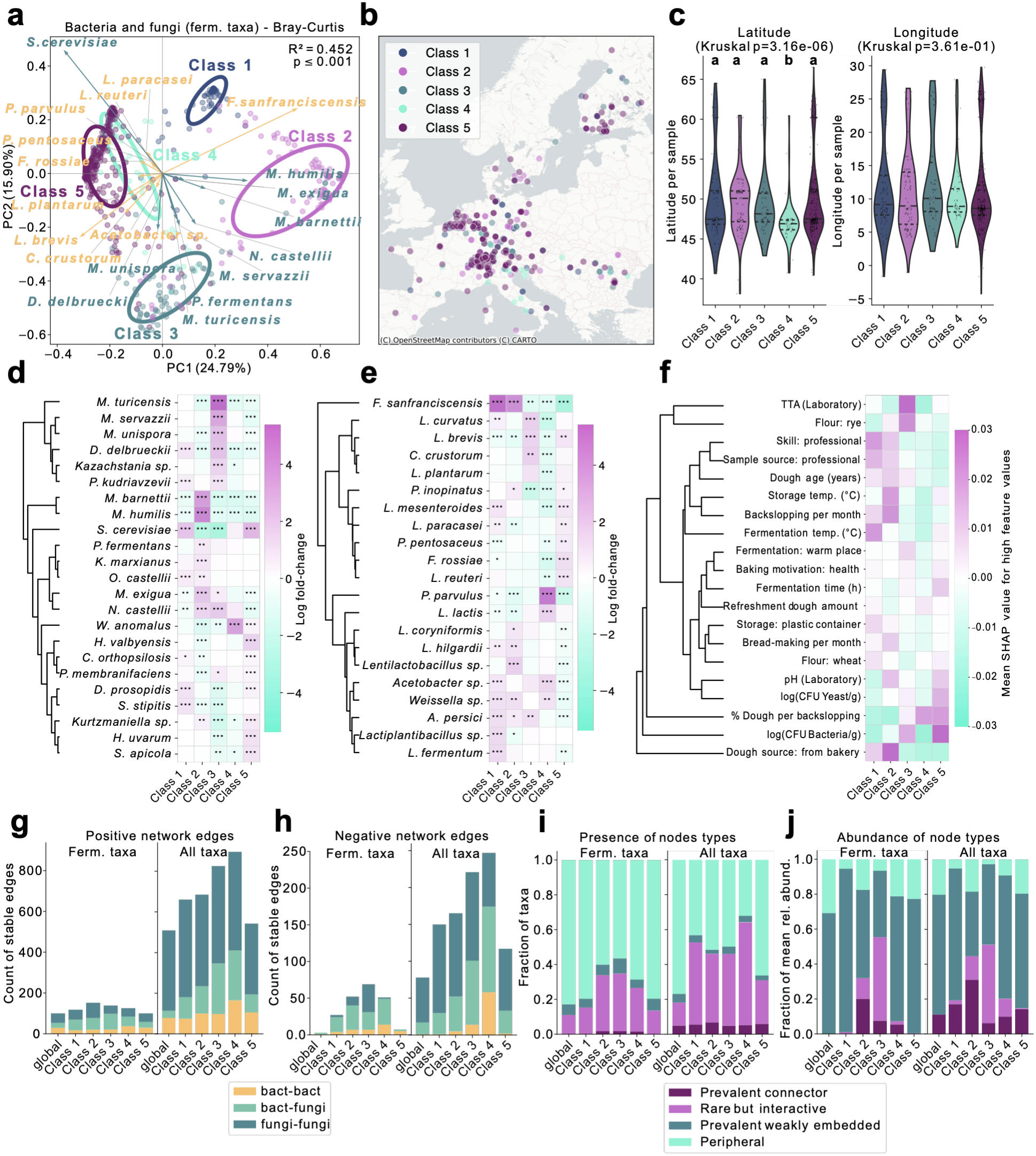
Sourdough microbiota form five distinct community classes with characteristic ecological organization. **a**, Principal coordinates analysis (PCoA) of Bray-Curtis dissimilarities based on combined bacterial and fungal profiles of dominant fermentative taxa (n = 593). Ellipses indicate 95% confidence intervals; PERMANOVA R² quantifies variation explained by community class. Arrows indicate the 10 bacterial and 10 fungal taxa most strongly correlated with the ordination axes, scaled by correlation strength. **b**, Geographic distribution of community classes across Europe. **c**, Latitude and longitude distributions by class. Kruskal-Wallis and pairwise Mann-Whitney U tests were performed with BH-FDR correction; shared letters indicate no significant pairwise difference. **d,e**, Class-enriched fungal **(d)** and bacterial **(e)** species identified using ANCOM-BC2 (BH-FDR-adjusted P values: * < 0.05, ** < 0.01, *** < 0.001). **f**, Class-specific SHapley Additive exPlanations (SHAP) values for random forest predictions from metadata. Heatmap colors indicate mean SHAP values among samples with high feature values (≥90th percentile for continuous features; presence for binary features). Positive and negative values indicate contributions toward or away from the respective class predictions. Features were hierarchically clustered based on their class-specific SHAP profiles using Euclidean distance and average linkage. **g,h**, Counts of stable positive **(g)** and negative **(h)** graphical lasso associations (≥70% bootstrap support), grouped into bacterial-bacterial, fungal-fungal and cross-kingdom edges. **i,j**, Ecological node archetypes defined by prevalence (≥50%) and weighted connectivity (sum of absolute edge weights), classified as prevalent connectors, rare but interactive, prevalent but weakly connected, or peripheral. Proportions are based on taxon counts **(i)** or mean relative abundance **(j)**. **g-j**, Results are shown for dominant fermentative taxa (left) and all taxa (right), across individual classes and the global network (c = −1).

Differential abundance analyses revealed distinct fungal signatures, including *Saccharomyces cerevisiae* in class 1, *Maudiozyma* and *Naumovozyma* spp. in class 2, diverse non-*S. cerevisiae* yeasts including *Maudiozyma turicensis* and *Monosporozyma servazzii* in class 3, *Wickerhamomyces anomalus* in class 4, and mixed yeast assemblages including *S. cerevisiae* in class 5 (Fig. 3d; Fig. S25). Bacterial assemblages likewise differed across classes: classes 1 and 2 were enriched in *F. sanfranciscensis* alongside *Pseudomonadota*, whereas class 4 was characterized by *P. parvulus*. Classes 3 and 5 contained more diverse bacterial assemblages, including *L. brevis, C. crustorum* and *F. rossiae*, and exhibited higher bacterial evenness and Shannon diversity (Fig. 3e; Fig. S25-S26).

Community-class membership was predictable from fermentation and ingredient-associated metadata (Fig. S27). Metadata-only RF models achieved class-specific AUCs of 0.72-0.81, with production setting (household vs. professional), participant experience and fermentation practices -including inoculum fraction, flour type, backslopping frequency, and fermentation and storage temperatures -among the most informative predictors (Fig. 3f; Fig. S28-S30).

Class-specific association networks retained cohort-wide organization (Fig. 3g,h), with dominant fermentative taxa occupying peripheral positions and lower-abundance taxa exhibiting greater centrality (Fig. S31-S32). Fungal-fungal and cross-kingdom associations accounted for much of the connectivity across classes, with fungi exhibiting higher centrality than bacteria (Fig. 3g-j; Fig. S31-S33).

### Community classes associate with distinct functional and metabolic states

To characterize functional variation across the sourdough cohort without metagenome sequencing every sample, we developed a k-nearest-neighbor (kNN) framework trained on paired amplicon and metagenome-derived functional profiles from a representative subset (Fig. 4a; Fig. S34). Across sourdough and two independent gut microbiome datasets, this ecosystem-specific approach outperformed PICRUSt2^12,13^, achieving higher correlations between predicted and observed KO or pathway profiles in sourdoughs (0.959 versus 0.686 sample-sample profile correlations; union-raw evaluation), alongside improvements in F1 scores (Fig. 4b; Fig. S35-S36).

**Figure 4.**
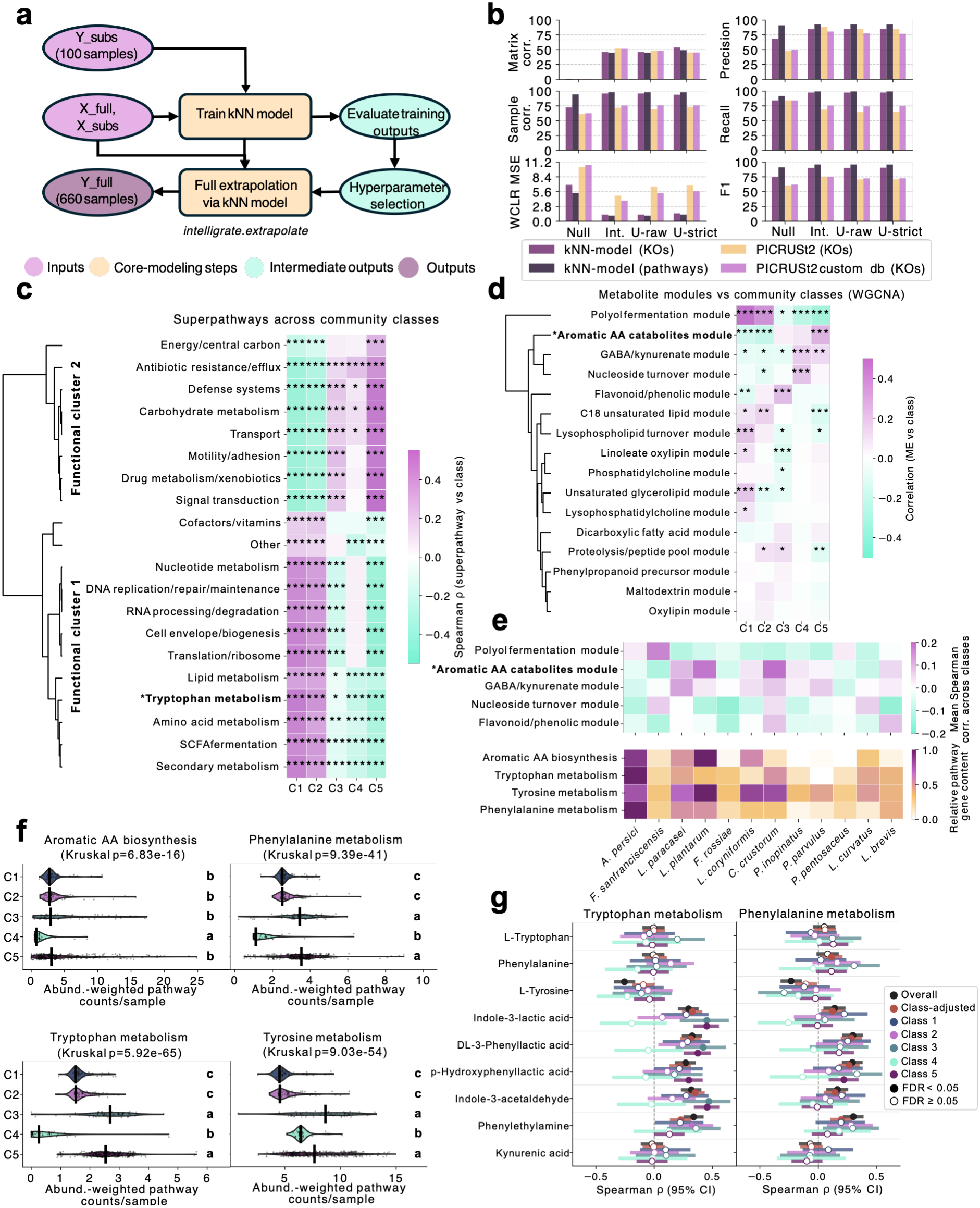
Data-guided hybrid sequencing enables functional extrapolation revealing distinct multi-omics functional regimes. **a**, Overview of intelligrate.extrapolate, using paired 16S amplicon and metagenome data to train a k-nearest-neighbour (kNN) model for functional extrapolation across the complete dataset. **b**, Prediction accuracy against shotgun-derived functional profiles, compared with PICRUSt2 (standard and sourdough-specific databases) and null models (cohort mean), using correlation, error and classification metrics across intersection, raw union and strict union evaluation schemes. **c**, Hierarchical clustering of Spearman correlations between predicted KEGG pathway abundances (collapsed to superpathways) and binary microbial community-class membership (one-versus-rest), identifying two functional regimes (n = 593). **d**, Differences in mean WGCNA metabolite module eigengene values between each microbial community class and all remaining samples (one-versus-rest), sorted by most to least class distinguishing enrichments from top to bottom. Statistical significance was assessed using Welch’s t-tests with BH-FDR correction across modules within each class (n = 587). **c,d**, Tryptophan metabolism and the aromatic amino acid catabolite module are highlighted in bold, respectively; asterisks indicate BH-FDR-adjusted P < 0.05, 0.01 and 0.001 (*, **, ***). **e**, Species-level associations with selected metabolite modules (top; mean within-class Spearman correlations) and aromatic amino acid pathways (bottom; mean gene counts per species genome across recovered MAGs, min-max normalized per pathway allowing comparison across species). **f**, Abundance-weighted pathway gene counts across community classes (n = 593). Kruskal-Wallis and pairwise Mann-Whitney U tests were performed with BH-FDR correction; shared letters indicate no significant pairwise differences. **g**, Spearman correlations between metabolite abundances and pathway gene counts for tryptophan and phenylalanine metabolism, calculated overall, within each class and after class adjustment (partial rank correlations controlling for class membership, n = 587). Filled circles indicate BH-FDR-adjusted P < 0.05.

Predicted functional profiles distinguished two broad regimes across the five microbial community classes (Fig. 4c). Classes 1-2 were enriched in growth- and maintenance-associated functions, including translation, replication and short-chain fatty acid fermentation, whereas classes 3-5 showed greater representation of carbohydrate utilization, defense systems, signal transduction and antibiotic resistance functions. Independently measured LC-MS/MS metabolomics revealed more selective class-associated differences (Fig. 4d; Table S5): polyol fermentation metabolites showed the greatest variation across classes and were enriched in classes 1-2, whereas aromatic amino acid catabolites showed the second strongest variation and were enriched in classes 3-5.

Metabolite modules exhibited distinct taxonomic associations (Fig. 4e; Fig. S38-S39). Polyol fermentation and aromatic amino acid catabolite modules were predominantly associated with individual dominant fermentative bacterial taxa, with limited additional explanatory contributions from pairwise terms. Polyol fermentation was associated primarily with *F. sanfranciscensis, A. persici* and *P. pentosaceus*, whereas aromatic amino acid catabolites were associated with a broader range of *Lactobacillaceae*, including *L. paracasei, L. plantarum, L. coryniformis, C. crustorum, P. inopinatus* and *L. brevis* (Fig. 4e top), which also exhibited comparatively high genomic representation of aromatic amino acid metabolic pathways. In contrast, the flavonoid/phenolic module was more strongly associated with filamentous fungi such as *Alternaria* spp. (Fig. S38e,f).

Given the potential relevance of aromatic amino acid derivatives to microbial interactions and food chemistry, we examined their metabolic potential across classes. Abundance-weighted genomic estimates revealed significant differences in phenylalanine, tyrosine and tryptophan metabolism among community classes (Fig. 4f; Table S6), with enrichment in classes 3 and 5 and depletion in class 4.

These genomic predictions were supported by associations with independently measured metabolites (Fig. 4g; Fig. S40). Higher pathway abundance correlated positively with indole-3-lactic acid, phenyllactic acid (PLA), p-hydroxyphenyllactic acid, indole-3-acetaldehyde and phenylethylamine, whereas precursor amino acids (L-tryptophan, phenylalanine, and L-tyrosine) showed weak or negative associations. Notably, predicted phenylalanine metabolism correlated positively with PLA abundance (Spearman’s ρ = 0.296), including after adjustment for community class (partial ρ = 0.283; BH-FDR-adjusted P < 0.05).

### Integrated ecosystem states associate with sourdough aroma phenotypes

Multiple factor analysis (MFA) integrating bacterial and fungal species profiles, metabolomes and inferred functional profiles revealed multi-omics configurations corresponding to the five microbial community classes (Fig. 5a; Fig. S41). The primary axis separated microbiomes enriched in *F. sanfranciscensis, Maudiozyma* yeasts, polyol-associated metabolites and fermentation-related functions from more diverse bacterial assemblages associated with carbohydrate utilization and transport functions (Fig. S41f). These configurations also aligned with fermentation practices, separating frequently refreshed professional sourdoughs from household fermentations, while flour type contributed to the second axis (Fig. S41g). Community classes explained 68.2% of variation in the first five MFA dimensions (PERMANOVA R² = 0.682, P ≤ 0.001; Fig. 5a), indicating strong correspondence between taxonomy-derived classes and integrated multi-omics profiles.

**Figure 5.**
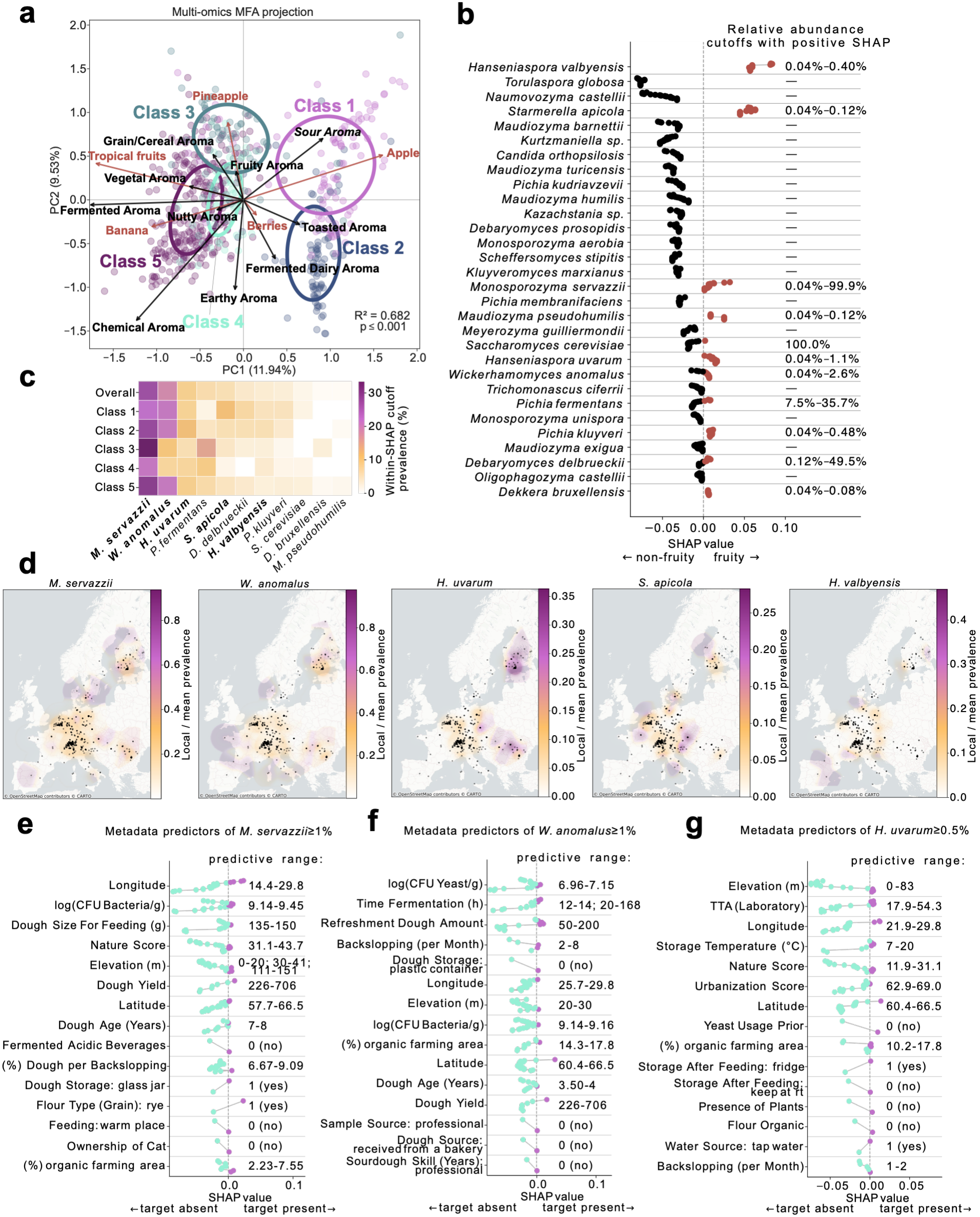
Integrative multi-omics analysis identifies predictors of fruity aroma in sourdough ecosystems. **a**, Multiple factor analysis (MFA) integrating bacterial and fungal amplicon sequence variants (ASVs) (dominant fermentative taxa), metabolomic features and extrapolated KEGG Ortholog (KO) profiles. Samples are colored by community class, with 95% confidence ellipses. Arrows indicate sensory descriptors associated with the first two dimensions, highlighting fruity descriptors in brown. PERMANOVA R² indicates variation explained by community class using Bray-Curtis dissimilarities calculated from the first five MFA dimensions (n = 587). **b**, SHAP contributions of the 30 most influential fungal taxa in random forest predictions of citizen-reported fruity aroma (n = 494). Points represent mean SHAP values across increasing relative abundance quantile thresholds (5% increments, calculated among samples with nonzero abundance). Brown indicates positive contributions toward predicting fruitiness; corresponding abundance ranges are indicated. **c**, Prevalence of fungal taxa within their SHAP-derived fruitiness-associated abundance ranges, overall and by community class. Taxa are ordered by overall prevalence from left to right, with the most prominent predictors highlighted in bold (n = 593). **d**, Spatial prevalence of selected fruitiness-associated fungi within their SHAP-derived abundance ranges (n = 637): *Monosporozyma servazzii, Wickerhamomyces anomalus, Hanseniaspora uvarum, Starmerella apicola* and *Hanseniaspora valbyensis*. **e-g**, Environmental factors and fermentation practices associated with higher abundances of fruitiness-associated fungi (n = 637): *M. servazzii* ≥1% **(e)**, *W. anomalus* ≥1% **(f)** and *H. uvarum* ≥0.5% **(g).** The 15 most influential predictors are shown, with positive SHAP values indicating conditions that increase the model-predicted likelihood of reaching these abundance thresholds. Corresponding predictive ranges are indicated for each factor, based on average SHAP contributions across intervals of continuous variables or categories of binary variables.

We next examined associations between microbial profiles and citizen-reported fruitiness^7^. Fungal profiles predicted fruitiness more accurately than bacterial profiles, although discrimination remained modest (ROC AUC = 0.62 versus 0.55; Fig. S42a). RF feature attribution identified several positively associated yeasts, including *Hanseniaspora valbyensis, Starmerella apicola, Monosporozyma servazzii, Hanseniaspora uvarum* and *Wickerhamomyces anomalus* (Fig. 5b). Among these, *M. servazzii, W. anomalus* and *H. uvarum* were particularly prevalent within their fruitiness-associated abundance ranges (Fig. 5c). While *W. anomalus* has previously been associated with fruity sourdough aroma^14^, these findings also identify *M. servazzii* and *H. uvarum*, previously linked to fruity ester production in wine^15–17^, as a candidate aroma-associated yeast in sourdough.

The five prominent fruitiness-associated fungi exhibited distinct spatial distributions across Europe (Fig. 5d), with *H. uvarum* particularly enriched in northern and eastern regions. Metadata-based RF models identified shared geographic and species-specific fermentation predictors (Fig. 5e-g; Fig. S42b-f). All three focal yeasts were associated with northern and eastern European locations, while *M. servazzii* and *W. anomalus* were additionally associated with higher dough yields. Species-specific predictors included rye substrates for *M. servazzii*; longer fermentation, less frequent backslopping and household maintenance for *W. anomalus*; and infrequent backslopping, higher TTA and no prior yeast use for *H. uvarum*. Metadata-based models achieved ROC AUCs of 0.76 (*M. servazzii*), 0.76 (*W. anomalus*) and 0.82 (*H. uvarum*), for predicting elevated abundances of these fungi.

### Sourdough community classes harbor extensive unexplored biosynthetic potential

Given the pronounced ecological signatures of non-Saccharomycetales fungi, we investigated their contribution to microbiota-metabolome correspondence. Including these environmentally associated fungi improved correspondence with metabolomic profiles (Procrustes M² = 0.80 versus 0.99 for dominant fermentative taxa; Mantel correlation = 0.29 versus 0.01), particularly in presence-absence-based comparisons (Fig. S43a,b). Bacterial-metabolome correspondence remained weaker and was largely unaffected by restricting analyses to fermentative taxa (Fig. S43c,d). Thus, environmentally associated fungi captured metabolomic variation not represented by dominant fermentative microorganisms.

To characterize sourdough biosynthetic potential, we annotated biosynthetic gene clusters (BGCs) from shotgun-assembled metagenomes (contig level) using antiSMASH^18^ (Fig. 6a-f; Fig. S44; Table S7). Many predicted BGCs lacked recognizable homologues (36.1% of bacterial clusters), revealing substantial uncharacterized biosynthetic potential (Fig. 6a). Excluding fragmented clusters, predicted BGCs encompassed terpenes, terpene precursors, polyketides, nonribosomal peptides and ribosomally synthesized and post-translationally modified peptides (RiPPs), with uncharacterized terpene-precursor clusters particularly prominent in bacteria (Fig. 6b,d). Non-Saccharomycetales fungal families harbored higher proportions of uncharacterized BGCs than dominant sourdough yeasts, although fungal BGC recovery was comparatively limited (Fig. 6c).

**Figure 6.**
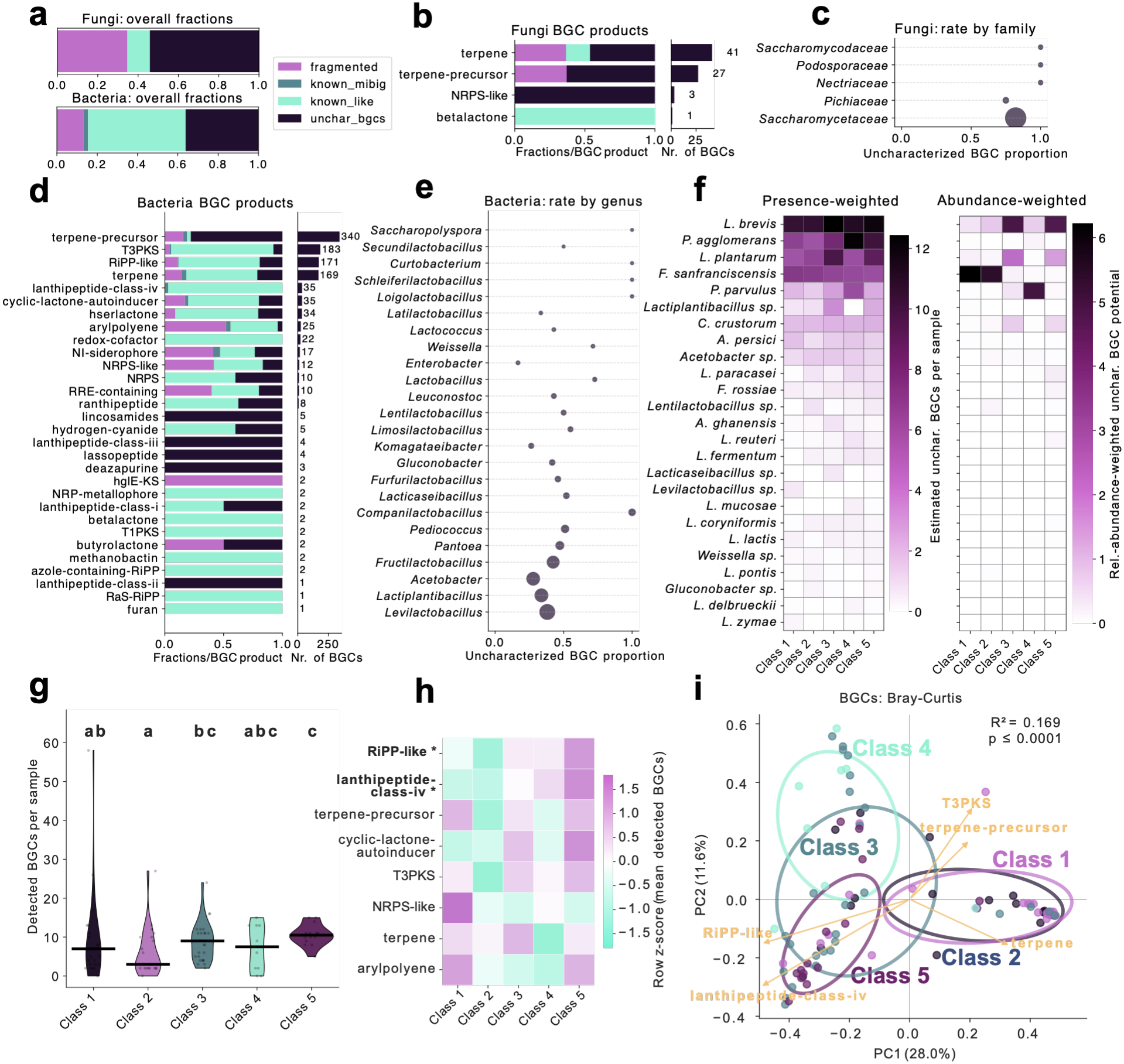
Specialized metabolism and uncharacterized biosynthetic potentialacross sourdough microbiomes. **a**, Biosynthetic gene clusters (BGCs) identified from assembled metagenomes of 100 sourdough samples using antiSMASH, classified as fragmented, known (MIBiG match), known-like (ClusterBlast/SubClusterBlast similarity) or uncharacterized (“biosynthetic dark matter”). **b-e**, Predicted BGC product classes in fungal **(b)** and bacterial **(d)** metagenomes (n = 100), and proportions of uncharacterized BGCs across fungal families **(c)** and bacterial genera **(e)**; dot sizes indicate total BGC counts. **f**, Mean species contributions to class-level uncharacterized BGC load, conditional on species presence (left) or weighted by species relative abundance (right), weighting is based on the presence and abundance across the full cohort with bacterial marker gene data (n = 593). **g**, Richness of detected, non-fragmented BGCs (bacterial and fungal combined) across community classes; horizontal lines indicate medians. Shared letters indicate no significant differences in pairwise Mann-Whitney U tests following BH-FDR correction. **h**, Differences in predicted BGC product-category profiles across community classes, based on detected non-fragmented BGC counts. Heatmap colors represent row-standardized class means, and asterisks indicate significant differences across classes (Kruskal-Wallis tests, BH-FDR-adjusted P < 0.05). **i**, Principal coordinates analysis (PCoA) of Bray-Curtis dissimilarities calculated from relative abundances of grouped non-fragmented BGCs. Points represent individual sourdoughs, colored by community class with 95% confidence ellipses. PERMANOVA R² indicates the proportion of variation associated with community class. BGC repertoire analyses in **g-i** were restricted to non-fragmented regions identified in the shotgun metagenomes (bacterial and fungal BGCs combined; n = 100).

Biosynthetic potential differed across taxa and community classes (Fig. 6e,f). Dominant fermenters, including *L. brevis*, *F. sanfranciscensis* and *L. plantarum,* accounted for much of the predicted biosynthetic repertoire, whereas *Companilactobacillus* spp. harboured a particularly high proportion of uncharacterized BGCs. *Pantoea agglomerans* contributed prominently to presence-weighted estimates of uncharacterized BGC load, whereas abundance-weighted estimates emphasized dominant fermenters, particularly *F. sanfranciscensis* in classes 1-2 (Fig. 6f; Fig. S45). Thus, uncharacterized biosynthetic potential was distributed across both dominant and less abundant taxa.

We next examined whether biosynthetic repertoires differed among community classes (Fig. 6g-i). Non-fragmented BGC richness differed significantly (Kruskal-Wallis, P = 0.0083), with lower richness in class 2 than in classes 3 and 5 (Fig. 6g). Predicted BGC product profiles also differed, particularly RiPP-like and class IV lanthipeptide clusters (BH-FDR-adjusted P < 0.05; Fig. 6h). Community class explained 16.9% of variation in BGC repertoire composition (Bray-Curtis PERMANOVA, P < 0.001; Fig. 6i), with consistent associations for presence-absence profiles (Jaccard PERMANOVA, R² = 0.116, P < 0.001; Fig. S46). Multivariate dispersion did not differ significantly among classes (PERMDISP, P > 0.13; Fig. S46). Together, these findings reveal extensive unexplored biosynthetic potential across sourdough microbiomes, with community classes capturing distinct but only partially differentiated biosynthetic repertoires.

## Discussion

Combining closed-loop citizen science and multi-omics, we showed that human-managed food microbiomes retain environmental signatures despite recurrent anthropogenic selection. Fungal communities and metabolomes exhibited stronger geographic and seasonal signatures than bacteria (Figs. 1-2), indicating that repeated propagation and fermentation-associated selection do not erase environmentally structured variation^3,19^. Without flour provenance and processing information, agricultural associations cannot be disentangled between regional environmental exposure and ingredient sourcing or both^20,21^. Repeated introduction of flour-associated fungi during backslopping could preserve geographic signatures without their active establishment in sourdough, highlighting the distinction between environmental information and ecological activity.

Building on previous observations that environmentally associated fungi strengthen geographic signatures in sourdoughs^3^, we show that their relevance extends beyond biogeography: these fungi also occupied central positions in inferred association networks and improved microbiome-metabolome correspondence (Figs. 1-2; Fig. S43), extending ecological characterization beyond dominant fermenters^3,22^, and paralleling rare-biosphere concepts^23,24^. Their associations with flavonoid and phenolic metabolites may reflect shared cereal origins or plant defence responses^25^ rather than fungal activity. Nevertheless, their documented metabolic capabilities^26–28^ warrant testing whether these fungi contribute to fermentation chemistry or primarily reflect ingredient provenance.

Despite heterogeneous environmental exposures and management practices, sourdough microbiomes organized into five recurring bacterial-fungal configurations (Fig. 3). Their geographic recurrence suggests that fermentation-associated selection constrained community assembly. Comparable configurations occur in other microbial ecosystems^29–31^, but whether they represent alternative stable states, convergent assembly trajectories or historical contingency remains unresolved. Longitudinal sampling and perturbation experiments could test whether configurations converge under standardized conditions or persist through community history and priority effects.

Community configurations differed markedly in functional potential but more selectively in measured metabolites and sensory phenotypes, suggesting distinct genetic capabilities without necessarily determining their realization (Figs. 4-5). Aromatic amino acid metabolism exemplified this differentiation: Classes 3 and 5 exhibited the highest predicted tryptophan metabolism pathway abundances, with positive correlations between predicted aromatic amino acid metabolic pathways and LC-MS/MS-measured catabolites, including indole-3-lactic acid and DL-3-phenyllactic acid (Fig. 4). These associations link predicted metabolic potential to fermentation chemistry, identifying pathways and consortia for experimental modification of aromatic amino acid catabolism. Fungal predictors of fruity aroma included *Monosporozyma servazzii*, an underexplored sourdough aroma candidate associated with ester production in wine^15,16^, alongside established aroma-associated yeasts^14^. Distinct associations with fermentation conditions suggest complementary strategies for phenotype-guided fermentation: *M. servazzii* was associated with rye, whereas *W. anomalus* was associated with longer fermentation and infrequent backslopping (Fig. 5). Targeted inoculation under modified fermentation conditions could test whether specific yeasts reproducibly enhance fruity aroma.

Unexplored biosynthetic potential extended beyond environmentally associated microorganisms to established fermenters, with high proportions of uncharacterized BGCs in *Companilactobacillus* revealing overlooked biosynthetic diversity even among core sourdough bacteria (Fig. 6). Greater biosynthetic richness in classes 3 and 5 than in class 2 suggests distinct reservoirs of specialized metabolic potential. Together with recent findings in other food fermentations^32,33^, these results motivate strain-resolved characterization and targeted BGC investigation to examine whether community-specific biosynthetic repertoires contribute to microbial interactions or previously unrecognized fermentation metabolites.

These insights were enabled by integrating closed-loop citizen science, representative shotgun metagenomics, ecosystem-specific taxonomic priors and community-level functional extrapolation, which outperformed evaluated reference-based approaches (Figs. 1, 4). Although cross-sectional sampling and computational inference limit causal interpretation, our findings identify specific microbial taxa, metabolic pathways and fermentation conditions for experimental investigation of community assembly and phenotype formation. Together, our findings connect environmental persistence, recurring community configurations and functional differentiation in human-managed ecosystems, identifying experimentally testable targets for steering fermentation outcomes.

## Methods

### Citizen science study design and participant feedback

Sourdough sample and metadata collection were conducted within the HealthFerm citizen science project^7^, in which sourdough enthusiasts from all over Europe (n = 1131) were recruited for study co-design, sample contribution and home experimentation. The present study includes 660 sourdough samples of which 574 originated from household settings and 73 from professional settings, with information on sample origin unavailable for the remaining 13 samples. To maintain participant engagement and communicate individual study results, personalized reports were generated in seven languages using a custom, template-based reporting pipeline. Reports integrated participant metadata, laboratory measurements, bacterial and fungal community profiles, and comparisons with the broader study cohort, accompanied by educational resources provided through the HealthFerm blog (https://healthferm.eu/news-and-events/blog). An interactive GPT-based chatbot (Dough-Pro) was developed to assist participants in interpreting their reports and answering fermentation-related questions. Participant feedback on the citizen science experience, personalized reports, and chatbot was collected through a Microsoft Forms survey accessible via Dough-Pro and the report distribution email (Fig. S1). Further details of the reporting pipeline and chatbot implementation are provided in the Supplementary Notes and the associated GitHub repository (https://github.com/bokulich-publications/personalized-microbiome-reporting).

### Sourdough sample processing and sequencing library preparation

DNA and metabolite extractions were prepared from 1:1 sourdough dilutions in molecular-grade water (after storage of already 1:1 diluted sourdoughs at -80°C). DNA was extracted using the MagMAX™ Microbiome Ultra Nucleic Acid Isolation Kit (Thermo Fisher Scientific, Massachusetts, USA) on the KingFisher Apex platform, following the sourdough optimized protocol previously described^8^. pH and TTA were measured from dilutions of 10 g of sourdough in 100 g of non-sterile deionized water, and CFUs for lactic acid bacteria and yeasts were determined by serial dilutions plated on de Man-Rogosa-Sharpe (MRS) agar and Yeast Extract-Peptone-Glucose (YPG) agar, respectively and incubated aerobically at 30 °C and 80% relative humidity for 48 h before calculating CFU per gram. Marker gene library preparation followed the HighALPS protocol^34^ using UDI-linked EMP primers for bacterial 16S rRNA-V4 region 515F (5′-GTGYCAGCMGCCGCGGTAA-3′) and 806R (5′-GGACTACNVGGGTWTCTAAT-3′)^35,36^ and UDI-linked fungal primers targeting the internal transcribed spacer ITS1 region using BITS (5′-ACCTGCGGARGGATCA-3′) and B58S3 (5′-GAGATCCRTTGYTRAAAGTT-3′) primers^37^. Marker gene libraries (16S and ITS) were combined and sequenced with 300 bp paired-end reads on the Illumina NextSeq 2000 (600-cycle kit), including a 20% PhiX spike-in, at the Functional Genomics Center Zürich, Switzerland. Shotgun metagenomic libraries re-used the same DNA extractions as for marker gene libraries, and were prepared and sequenced by Microsynth AG, Switzerland on the Illumina NovaSeq X platform (2x150 bps, on 25B and 10B flow cells, respectively).

### Marker gene amplicon sequence processing

#### Fungal ITS amplicons

Raw paired-end ITS sequences were processed using QIIME 2 version 2024.10^38^. Primers and adapters were trimmed with the cutadapt trim-paired plugin^39^ and denoised via dada2 denoise-single plugin ^40^ without truncation (--p-trunc-len 0), a maximum expected error of 4.0, and a minimum parent abundance fold-difference of 4.0. Reads shorter than 50 nt were filtered out and for further filter purposes, taxonomy was assigned with the classify-sklearn action of the q2-feature-classifier plugin^9^ against the customized UNITE v10.99 reference database^41^ curated via RESCRIPt^42^. Contaminant filtering was applied^43^ (decontam-combined action of the q2-quality-control plugin) followed by removal of rare ASVs (<10 reads across all samples). Reads assigned to non-fungal sequences, fruiting body-associated taxa and unclassified phyla were removed as previously described^44^. Subsequently, closed-reference operational taxonomic units (OTUs) were generated as a comparative layer to ASVs by clustering denoised ASV representative sequences against the UNITE v10.99 reference database at ≥90% sequence identity using the vsearch cluster-features-closed-reference plugin^45^, against the same UNITE v10.99 database, excluding singletons. OTU-unmatched reads were discarded. ASVs remaining unclassified at phylum level were discarded and both ASV and OTU tables were rarefied to 4150 reads per sample, resulting in a final dataset of 653/660 samples.

#### Bacterial 16S rRNAv4 amplicons

Paired-end 16S rRNAv4 amplicon sequences were processed using the dada2 denoise-paired plugin in QIIME 2. Reads were truncated at 150 bp in both directions to remove low-quality regions, primers, and adapters. Denoising used dada2 (via the q2-dada2 plugin) with a maximum expected error threshold of 2.0 and a minimum fold-parent-over-abundance threshold of 4.0. All reads were ≥50 bp, so no additional length filtering was required. Taxonomic classification was performed using the classify-sklearn action of the q2-feature-classifier plugin^9^ trained on a custom SILVA 138.2 SSU NR99 reference database^46^, restricted to EMP 515f/806r amplicon regions and prepared using RESCRIPt^42^. All non-bacterial sequences were filtered out (e.g., mitochondria, chloroplasts, archaea, eukaryotes) followed by removal of rare ASVs (<10 reads across all samples). Denoised ASV representative sequences were additionally clustered into closed-reference OTUs at 97% sequence identity using the vsearch cluster-features-closed-reference plugin against SILVA 138.2. Both ASV and OTU tables were subsequently rarefied to 1200 reads per sample, resulting in a final dataset of 610/660 samples.

### Shotgun metagenome sequence processing

Shotgun metagenomic paired-end reads were processed using the nf-moshpit Nextflow workflow (MOSHPIT) executed in a Singularity container (moshpit-2025.4-test04.sif) and additional processing was performed in the general qiime moshpit-2025.7 environment^47^.

#### Read preprocessing, quality control and de novo assembly

Reads were preprocessed with fastp adapter trimming and quality filtering (minimum qualified base quality of Phred 30), without deduplication, and pre-processing results summarized with multiqc for inspection^48,49^. Subsequently, per-sample de novo assembly was performed with MEGAHIT via qiime assembly assemble-megahit^50,51^, using the meta-large preset and k-mer sizes 21, 29, 39, 59, 79, 99, 119, and 141. Contigs shorter than 500 bp were removed prior to downstream analyses.

#### Contig binning and metagenome-assembled genome quality assessment

Metagenome-assembled genomes (MAGs) were generated by binning contigs using MetaBAT via moshpit annotate bin-contigs-metabat^52,53^, using a fixed random seed (42) and multi-threading. Prokaryotic MAG quality was assessed using BUSCO with the bacteria_odb12 lineage dataset (genome mode, retained MAGs with >50% completeness and <10% contamination)^54^.

#### Read mapping to contigs and MAGs

To support binning and downstream abundance estimation, assembled contigs and MAGs were indexed using qiime assembly index-contigs and qiime assembly index-derep-mags with Bowtie2 (seed = 42), respectively^55^. Quality-controlled reads were mapped to indexed contigs using qiime assembly map-reads, and qiime annotate estimate-abundance was used to produce per-sample contig and MAG abundances, expressed as transcripts per million (seed = 42, TPM).

#### Taxonomic classification of reads, contigs and MAGs

Shotgun metagenomic reads, contigs, and MAGs were taxonomically classified using Kraken2 through the MOSHPIT interface (qiime annotate classify-kraken), consistently employing the PlusPFP reference database. Read-based abundances were subsequently estimated using Bracken with the same reference database and without applying a minimum coverage^56,57^ (Fig. S13).

#### Functional annotation of contigs and MAGs

Functional annotation was performed for contigs and MAGs using eggNOG resources configured in the nf-moshpit workflow. Ortholog search and annotation steps were executed against DIAMOND ortholog^58^ and eggNOG annotation database^59^. Downstream extraction focused on primarily KEGG Orthology (KO) and pathway (PWY) annotations, retaining hits with maximum e-value 10^-4^. For functional interpretation, KOs and KEGG pathways were assigned to curated functional superpathways using a deterministic annotation pipeline combining exact gene-symbol matching, TFIDF-based text classification with logistic regression, and rule-based keyword matching. Entries with missing annotation text or low-confidence superpathway assignments were flagged for manual verification against KEGG definitions and primary literature. Full methodological details, including classification parameters and rules, are provided in the Supplementary Notes, with reproducible notebooks available in the associated GitHub repository.

#### Biosynthetic gene cluster detection with antiSMASH

Biosynthetic gene clusters (BGCs) were identified from assembled metagenomic contigs using antiSMASH (v8.0.4)^18^. For bacterial assemblies, antiSMASH was run in bacterial mode (--taxon bacteria) with metagenome-aware gene prediction using Prodigal in metagenomic mode (--genefinding-tool prodigal-m)^60^. To increase coverage of fragmented BGCs, contigs >500 bps were retained (--minlength 500) thereby avoiding discarding potentially fragmented BGCs a priori. Subsequently, short and fragmented BGCs were classified and quantified as such, and removed after running antiSMASH prior to dark matter quantification. antiSMASH was run with multi-database and domain/HMM refinement enabled, including KnownClusterBlast and MIBiG comparison^61^ (--cc-mibig, --cb-knownclusters, --cb-general, --cb-subclusters). For fungal assemblies, protein-encoding genes were predicted first using MetaEuk (via metaeuk easy-predict)^62^ against a UniRef100 MMseqs2 database^63,64^. antiSMASH was then run in fungal mode (--taxon fungi) using the externally provided gene models (--genefinding-gff3 <METAEUK GFF3> and --genefinding-tool none), otherwise with the same configurations.

Region-level information was extracted from antiSMASH outputs to record genomic coordinates, predicted product class, region length, number of coding sequences (CDSs), contig length, and distance to contig edges. Similarity to known biosynthetic gene clusters was assessed using antiSMASH ClusterBlast, SubClusterBlast, and KnownClusterBlast outputs, extracting summary statistics including cumulative BLAST scores, mean amino-acid identity, coverage, and MIBiG matches. Regions were classified using deterministic criteria into four categories: fragmented, known (MIBiG), known-like (uncurated), or dark matter (Table S7). Fragmented regions were defined based on short length or proximity to contig edges. Non-fragmented regions were classified as known if they matched curated MIBiG clusters, as known-like if they showed strong similarity to previously observed clusters in ClusterBlast or SubClusterBlast, and as dark matter otherwise. Classified regions were aggregated by predicted product class and taxonomic rank using contig-level taxonomy annotations.

### Marker gene -shotgun metagenome integrations

#### Genetic algorithm for representative subset selection (intelligrate.subset)

To select 100 representative samples for shotgun metagenomic sequencing while preserving the microbial diversity and metadata distributions of the larger cohort, we developed intelligrate.subset, a distance-based subset optimization framework. Sample-to-sample dissimilarities were calculated using Bray-Curtis distances on total-sum-scaled marker-gene profiles. K-medoids clustering was initially performed to identify representative samples in marker-gene space, with the number of clusters (k = 10) selected based on silhouette scores^65^, Davies-Bouldin indices^66^, and gap statistics^67^ (Fig. S7). The resulting solution was subsequently refined using a genetic algorithm that minimized the mean distance from all samples to their nearest selected representative while incorporating optional penalties for imbalanced metadata distributions, including geographic origin and flour characteristics. The optimization was performed over 100 generations, retaining the best-performing solutions. The resulting 100-sample subset was used for shotgun metagenomic sequencing. Further methodological details are provided in the Supplementary Notes (Figs. S7-S8). The framework is implemented in the publicly available Python package intelligrate, with documentation and tutorials available on GitHub (https://github.com/anninameyer/Intelligrate).

#### Metagenome-informed taxonomic classification of marker-gene sequences

To improve the taxonomic classification of short-read marker-gene sequences using habitat-specific reference information, we generated separate bacterial and fungal taxonomic class weights from the representative 100-sample shotgun metagenomic subset using q2-clawback^10^, derived from paired marker gene -shotgun metagenomic data (n = 100) using the clawback generate-class-weights workflow. For read-based weights, a shotgun-derived feature table was aggregated across samples without within-sample normalization, and taxon weights were computed as relative frequencies, with a small uniform prior added to unobserved taxa (unobserved-weight = 1e-6). Contig-based weights were generated from contig-level feature tables derived from assembled shotgun reads, and MAG-based weights from MAG-level feature tables constructed by grouping contigs into dereplicated genome bins. The contig feature table was grouped by taxid prior to weight computation to decrease feature duplication and feature table dimension, and increase computational efficiency.

For 16S rRNA gene classifiers, SILVA reference sequences were reclassified against the Kraken2 PlusPFP database to harmonize bacterial nomenclature with the NCBI taxonomy used for shotgun-read, contig, and MAG classification allowing optimal classifier-weight compatibility. For ITS classifiers, we generated a hybrid taxonomy that retained informative UNITE annotations while replacing ambiguous or unresolved labels with their NCBI classifications. Following classification, exact species-level assignments within *Kazachstania* were updated according to the revised phylogenomic classification of Saccharomycetaceae proposed by Liu et al.^68^, with genus and species labels changed consistently; *Kazachstania* assignments unresolved to species level were retained unchanged. The exact strategy for reproducible mapping is deposited in the code in GitHub.

#### Marker-based functional profile extrapolation (intelligrate.extrapolate)

To infer functional profiles for samples without shotgun metagenomic data, we developed intelligrate.extrapolate, a non-parametric framework predicting shotgun-derived functional composition from marker-gene features. Amplicon-derived k-mer profiles were centered-log ratio (CLR)-transformed and embedded into 128 dimensions using truncated singular value decomposition (SVD), from which functional profiles were predicted using kernel-weighted k-nearest-neighbor regression trained on paired marker-gene and shotgun metagenomic samples (n = 100). The final models for full extrapolation used 44 neighbors for KO and 28 for pathway prediction, with a kernel bandwidth multiplier of 0.4, latent functional dimensions of 15 and 12, respectively, and a metric-learning ridge penalty of 1. Out-of-distribution shrinkage toward the training-set mean was enabled. Model performance was evaluated using nested cross-validation (five outer and three inner folds), prioritizing preservation of between-sample functional dissimilarities. Following evaluation, final models were trained on all paired samples to extrapolate functional profiles across the larger cohort, while out-of-fold predictions were retained for paired samples. This approach was used for downstream analyses involving CLR- or total-sum-scaled (TSS) functional profiles (Fig. 4c; 5a; S41; S42). Benchmarking was performed using previously processed datasets obtained from Douglas et al.^12^, comprising Indian human microbiome data (ENA accession PRJNA397112) and primate microbiome data (Qiita study 11212). Further methodological details, including preprocessing, hyperparameter optimization and regularization strategies, are provided in the Supplementary Notes (and Fig. S34-S37), and the implementation is available in the intelligrate Python package (https://github.com/anninameyer/Intelligrate).

#### Abundance-weighted estimation of pathway and biosynthetic potential

For analyses requiring estimates of total functional potential per sample rather than CLR- or TSS-transformed profiles, taxon-specific pathway gene counts derived from shotgun metagenomic data (bacterial MAGs) were integrated with bacterial relative abundances obtained from 16S rRNA gene sequencing. Pathway gene counts were assigned using averaged species-level reference profiles (averaged across MAGs from the same species) where available, with genus-level averages used as a fallback. Sample-level functional potential was then calculated as the sum of taxon relative abundances multiplied by their corresponding pathway gene counts. This approach was applied to aromatic amino acid metabolism pathways, providing abundance-weighted estimates of community genomic functional potential (Fig. 4f,g).

### Analysis of sourdough metabolites

#### Sample extraction

In a 96-well deep well plate, 100 ± 10 mg of sample (after storage of already 1:1 diluted sourdoughs in molecular grade water at -80°C) was diluted with 1 mL of ice-cold 80% acetonitrile (ACN) (OptimaTM, Fisher Chemical, New Jersey, USA) containing 0.2 ng/µL Val-Tyr-Val. The plates were heat-sealed and shaken at 2000 rpm and 10 °C for 10 min, after which they were spun down at 4500 x *g*, for 30 min at 10 °C. 200 µL were transferred to two 96-well microtiter plates (one for positive and negative acquisition mode), and all samples were pooled to make quality control (QC) samples. All plates were dried by centrifugal evaporation and stored at -80 °C until data acquisition. A day before acquisition, extracts were resuspended with 80% ACN, shaken for 2000 rpm and 10 °C for 10 min, and spun at 2000 x *g*, for 30 min at 10 °C. All samples were injected within 36 h post-resuspension.

#### High-throughput untargeted metabolomics (LC-MS/MS)

All mobile phases and modifiers were bought from Fisher Chemical (New Jersey, USA). Untargeted LC-MS/MS metabolomics was performed with an Acquity I-Class UHPLC system coupled to a Xevo G2-XS qToF (Waters, Milford, Massachusets, USA) operated with MassLynx 4.1. Samples were randomized within each batch. Prior to sample injections, twenty QC injections were injected for conditioning while solvent blanks were injected at the beginning and every 30 injections to check for carryover. QC samples were also injected after every 10 sample injections. Polar and nonpolar metabolites were separated using an Acquity Premier HSS T3 Column with VanGuard FIT (50 mm × 2.1 mm i.d.; 1.8 μm particle size, Waters)^69^. The previously reported method was modified as follows: The column oven was kept at 45 °C with a gradient consisting of water with 0.2% formic acid (eluent A) and ACN with 0.1% formic acid (eluent B) with a ramped flow rate. The gradient was 4.9 min: 0-1 min: 1% B, 0.3 mL/min; 0.5-2 min: 1% → 60% B, 0.3 mL/min; 2-4 min: 60% → 95% B, 0.3 mL/min → 0.5 mL/min; 4-4.9 min: 95% B, 0.5 mL/min; 4.9-5.0 min: 95% → 1% B, 0.5 mL/min; 5.0-5.9 min: 1% B, 0.5 mL/min → 0.3 mL/min; 5.9-6.0 min: 1% B, 0.3 mL/min; 6.0-6.5 min: 1% B, 0.3 mL/min. All plates were maintained at 5 °C and injected at 2 µL across the analysis.

Data-dependent acquisition (DDA) was done with the following ESI parameters: capillary voltage +1 kV and -1 kV for positive and negative ionization modes, sampling cone 30 V, source offset 50 V, source temperature 130 °C, desolvation temperature 500 °C, cone gas 50 L/h, desolvation gas 1000 L/h. Lockmass correction was performed by infusing 200 pg/µL Leucin Enkephalin (Waters) every 60 s at a flow rate of 10 µL/min and a lockspray capillary voltage of 2 kV. Following recommended best practice^70^, MS1 scans were taken at a scan rate of 0.1 s and top 3 ions fragmented with a collision energy ramp at a scan rate of 0.1 s. Three rounds of iterative exclusion were performed in QC samples to broaden MS2 coverage (modified script^71^).

Raw files were centroid transformed and converted to mzML format using MSConvert. Spectra were preprocessed by MS-DIAL version 4.9.221218 and features were annotated against an in-house MS/MS database^72^. Reference-matched features were carefully manually annotated and took into consideration duplicate features, adducts, in-source fragments, and biological likeliness.

## Metadata enrichments with publicly available data

### Environmental and socioeconomic context

To characterize the environmental and socioeconomic context of each sourdough sampling site, we integrated high-resolution spatial and statistical datasets on land cover, climate, population density, agricultural practices, economic productivity, and biodiversity.

Land use was derived from the ESA WorldCover dataset (10 m resolution, version 2, 2021) via the Terrascope API, using a 500 m sampling buffer^73^. Population density was obtained from WorldPop’s 2020 population density dataset (100 m resolution), using a 100 m sampling buffer^74^. Climatic variables were extracted from CHELSA-EUR11 V2.1 (∼1 km resolution), including four bioclimatic variables (bio01d, bio04d, bio12d, bio15d) for 2020^75^. Additionally, hourly 2 m air temperatures were retrieved from ERA5 (ECMWF/Copernicus Climate Data Store)^76^ for each unique sampling location and sample receipt date. Daily mean temperatures upon sample arrival were calculated from 24 hourly observations within a 0.5° × 0.5° geographic window centered on each sampling location.

Country-level socioeconomic and agricultural indicators were obtained from Eurostat^77^ and the European Environment Agency^78^, including GDP per capita, organic farming area, agricultural land use, pesticide application, fertilizer input, and the Farmland Bird Index. Pesticide and fertilizer inputs were normalized by agricultural land area. Additionally, local species richness estimates for mammals, birds, and amphibians were extracted from global terrestrial biodiversity maps (∼10 km resolution) provided by BiodiversityMapping.org^79^. Exact dataset identifiers, spatial processing procedures, and normalization methods are provided in Table S1.

### Environmental classifications

To characterize the local environmental context of each sampling site, we constructed four continuous composite indices from proportional land-cover fractions and population density. The approach was inspired by cumulative environmental indices such as the Human Footprint, which integrate differently weighted spatial layers to represent multidimensional environmental conditions^80,81^. Rather than applying established settlement-level urban-rural classifications, we used continuous, locally resolved scores to retain environmental heterogeneity among sampling sites within the same broader settlement type. This distinction was particularly relevant in densely sampled urban areas, where geographically proximate sites may differ substantially in surrounding built, agricultural, vegetated, or aquatic land cover. Weights were defined *a priori* as heuristic coefficients for the contribution of each land-cover class to the environmental dimension represented by the respective index. Positive weights were assigned to land-cover classes characteristic of a given environmental dimension, whereas contrasting land-cover classes received negative weights. The resulting indices were therefore intended as relative descriptors of fine-grained, local environmental context.

Let Ci, Bi, Wi, Gi, Si, Ti, Hi, Mi, Vi, and Pi denote, respectively, the proportional land-cover fractions of cropland, built-up area, open water, grassland, shrubland, tree cover, herbaceous wetland, mangroves, bare/sparse vegetation, and normalized population density around sample i. Composite environmental scores were calculated as weighted linear combinations:

- Agricultural Score: dominated by cropland, with positive contributions from grassland and shrubland and negative contributions from built-up and aquatic land.

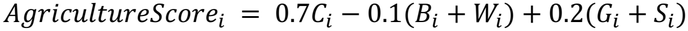

- Urbanization Score: dominated by built-up area and population density, with negative contributions from vegetative cover.

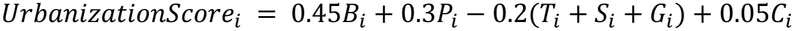

- Water Environment Score: dominated by open water and wetland cover, with negative contributions from built-up, bare/sparse, and agricultural land.

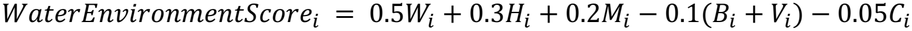

- Nature Score: dominated by tree, shrub, and grassland cover and negatively weighted for built-up area, population density, and cropland.

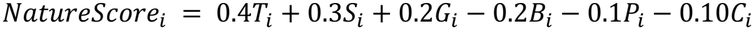

Subsequently, scores were normalized (0-100). Based on Urbanization Score, sites were categorized as Urban (≥ 65), Suburban (35-64), or Rural (< 35). These categories were not intended to reproduce established urban-rural classification systems, but rather used as simplified descriptors of the continuous score enabling integrated, multivariate analyses of microbial biogeography across the continent but also on a very fine-grained, local scale.

## Statistical analysis

### Microbial diversity analyses

Alpha-diversity (richness, evenness and Shannon entropy) and beta-diversity (Jaccard distance and Bray-Curtis dissimilarity) metrics were computed using the q2-diversity and q2-kmerizer^82^ plugins in QIIME 2. Beta-diversity analyses were performed using ASV-, OTU-, and ASV-derived k-mer feature representations, considering either all identified taxa or dominant fermentation-associated taxa (Lactobacillales and Acetobacterales for bacteria; Saccharomycetales and Debaryomycetales for fungi).

### Variance partitioning

To quantify relative contributions of anthropogenic and environmental factors to microbiota and metabolome variation via distance-based variance partitioning using vegan (R)^83^, metadata variables were grouped into eight conceptual blocks: ingredients, fermentation, sociocultural factors, agriculture, indoor and outdoor environments, geography, and collection bias. Variables assigned to each block, their data types and missingness are reported in Table S2. For the metabolome, filtered feature tables (prevalence threshold of 3, missing values imputed as 0) were log transformed and Euclidean distance matrices computed. Metadata predictor blocks were further organised into four super-blocks (Sociocultural/Agriculture, Fermentation/Ingredients, Outdoor/Geography, Indoor). Because vegan::varpart requires complete predictor matrices, missing metadata values were imputed jointly across blocks using missForest, a non-parametric approach accommodating mixed continuous and categorical data (seed = 42, maxiter = 15, ntree = 100)^84^, after which the imputed matrix was split back into the original blocks. Missingness was low across most metadata blocks (<5%), with the exception of agriculture (9.46%), where missingness was concentrated in a subset of pesticide-use variables for which country-level data were unavailable (Table S2). We therefore used variance partitioning primarily to assess broad contributions of metadata domains; individual associations highlighted by these analyses were subsequently evaluated using the corresponding observed, non-imputed metadata.

For more granular effect estimates, we fitted distance-based redundancy analysis models (dbRDA) using vegan::capscale with the distance matrices as the response. For each metadata block, marginal (total) effects were estimated using an uncontrolled model (dist ∼ block), whereas unique (block-adjusted) effects were estimated by conditioning on all remaining metadata blocks (dist ∼ block + Condition(other blocks)). Model-level significance was assessed by permutation ANOVA (vegan::anova.cca; 199 permutations). Within each block, term-wise contributions were obtained from permutation ANOVA by terms (by = "terms"), with marginal block-level P-values adjusted using the BH-FDR procedure. P-values for term-wise tests were corrected within each block using the Benjamini-Hochberg false discovery rate (BH-FDR) procedure. Additionally, feature spaces were visualized by using principal coordinate analysis (PCoA) or Principal Component Analysis (PCA) to reduce the dimensionality. Top correlated features and metadata variables were overlaid in feature space: Pearson correlations between each variable and the first two PCoA or PCA axes were used to determine direction and magnitude of association, with top contributors visualized as scaled vectors. Complementary associations between individual metadata variables and microbial or metabolomic dissimilarities were assessed using PERMANOVA (scikit-bio) for categorical predictors and Spearman Mantel correlations for numerical predictors. Analyses were performed across alternative feature representations and transformations using observed (non-imputed metadata) with P-values adjusted using the BH-FDR procedure (Figs. S4-S6)^83,85^.

For alpha-diversity in microbiota data (16S and ITS), associations between metadata predictors and metrics were assessed using linear regression models implemented in Python (statsmodels). For each alpha-diversity metric, we fitted ordinary least-squares (OLS) models with an intercept and evaluated predictors block-wise according to the same predefined metadata structure as for the variance partitioning across beta-diversity metrics. Variable-specific contributions within each metadata block were quantified using a drop-one model comparison approach. For each predictor, a reduced model excluding the focal variable was compared with the full block model using a nested F-test, and partial R² was calculated as:

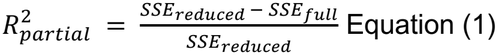

where SSE denotes the residual sum of squares. P-values were obtained from the nested F-test and adjusted within each block using the BH-FDR procedure. Marginal direction signs per variable were calculated as follows: for binary predictors, direction was defined as the sign of the difference in median alpha-diversity between presence (x = 1) and absence (x ≠ 1) groups. For numeric predictors, direction was defined as the sign of the Pearson correlation between the predictor and the alpha-diversity metric.

### Distance decays and confounder adjustment

Pairwise geographic distances (km) were computed from sample latitude/longitude using great-circle distances (geopy)^86^ and stored as symmetric distance matrices. For each microbiota beta-diversity metric (Jaccard and Bray-Curtis), distance matrices were computed for 16S v4 and ITS profiles using alternative feature representations (ASVs, OTUs, and k-mer profiles; where applicable restricted to dominant fermentative taxa). For metabolomic profiles, Euclidean distance matrices were additionally computed using total-sum-scaled (TSS), log-transformed, and z-score-standardized metabolite intensities. Distance-decay strength was assessed using Mantel tests (scikit-bio; 999 permutations) with both Spearman and Pearson correlations between geographic and biological distance matrices. For visualization and effect size estimation, we additionally vectorized the upper triangle of each aligned distance matrix (excluding the diagonal) and fitted a linear model of biological distance as a function of geographic distance (SciPy linregress), reporting the slope and coefficient of determination (R²). Density of pairwise comparisons was visualized using hexagonal binning. To address confounding by non-spatial differences in fermentation practices and sample metadata, we constructed a metadata-based distance matrix from mixed categorical and continuous covariates using a Gower distance implementation^87^ with per-pair handling of missing values (numerical variables min-max scaled; categorical variables compared as matches/mismatches; distances computed as the weighted mean over non-missing features). Confounder variables included flour type (grain), flour milling grade, flour organic, feeding storage location, dough source, sample source, dough storage container, storage after feeding, dough storage cover, yeast usage prior, dough yield, percentage dough per backslopping, dough age (years), storage temperature (°C), temperature during feeding (°C), and time feeding/fermentation (h). Biological distance matrices were then revisualized by regressing their upper-triangle vectors on the nuisance distance vector by OLS and reconstructing a residual distance matrix from model residuals. Mantel tests and linear distance-decay fits were repeated using the residualized biological distances to assess geographic associations after adjustment for measured differences in fermentation practices and sample metadata.

### Local spatial autocorrelations

To identify geographic regions characterized by locally homogeneous or heterogeneous microbiota compositions, we first defined a radius-dependent measure of local β-diversity from each microbiota distance matrix. For each β-diversity matrix (Jaccard or Bray-Curtis; ASV-, OTU-, or k-mer-based as indicated) and each tested geographic radius r (1-3500 km), neighbouring samples were identified from geographic coordinates using haversine distances. For each sample *i*, local β-diversity at radius *r* was defined as its mean biological dissimilarity to all samples within the corresponding geographic neighbourhood:

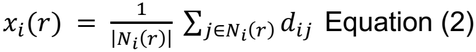

where *N_i_*(*r*) denotes the set of samples located within radius *r* of sample *i*, and *d_ij_* denotes the β-diversity dissimilarity between samples *i* and *j*. Thus, low *x_i_*(*r*) indicates that a sample is compositionally similar to its geographic neighbours, whereas high *x_i_*(*r*) indicates greater local microbiome heterogeneity. Spatial autocorrelation of these local β-diversity values was subsequently evaluated at the same geographic radius using Local Moran’s I, a Local Indicator of Spatial Association^88^. For each radius, a spatial weights matrix was constructed from the same radius-defined neighbourhoods, assigning equal weights to all neighbours followed by row standardization. Local Moran’s I was calculated for each sample using PySAL/esda with 999 permutations, and permutation-derived *P* values were adjusted for multiple testing using the BH-FDR procedure^89^. Significant local spatial associations were classified according to the standard LISA quadrants based on the sign of each sample’s standardized local β-diversity and its spatial lag: high-high (HH), low-low (LL), high-low (HL), or low-high (LH). HH and LL indicate spatial clusters of locally high and low β-diversity, respectively, whereas HL and LH indicate spatial outliers. The analysis was repeated across all tested radii. For visualization, sample locations were overlaid with Gaussian kernel density estimates (KDEs) stratified by LISA cluster type and rendered on geographic basemaps.

### Seasonality models on cross-sectional data

Seasonality in alpha-diversity (observed features, Pielou’s evenness) and fermentation traits (pH, TTA, CFUs) were modelled using harmonic regression with sine and cosine terms^90^, with month encoded cyclically as:

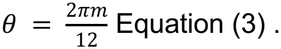

Fourier series models (intercept + sine/cosine harmonics, orders n=1-4) were fitted by ordinary least squares (statsmodels), with order selected by adjusted R² and Akaike information criterion (AIC). To account for uneven monthly sampling and confounding by fermentation practices, each metric was first residualised against predefined categorical and continuous covariates (as described above). Remaining residuals were then modelled using inverse-probability weighted least squares

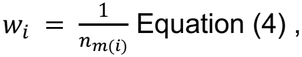

to equalise month-level contributions from unequal sampling coverage across months^91^; harmonic order was selected via month-scale AICc^92^. Uncertainty was estimated using a month-stratified balanced bootstrap (2,000 replicates). Seasonal modulation by candidate drivers was assessed by extending first-harmonic models with interaction terms between drivers and sine/cosine components. Continuous drivers were evaluated using linear and spline-based interactions; categorical drivers via factor-level interactions. Model improvement was quantified by ΔAICc and leave-one-month-out cross-validation, and interaction blocks were tested using joint F-tests with BH-FDR correction. Effect sizes were summarised as changes in seasonal amplitude and peak timing across the observed driver range. More modeling details are provided in the Supplementary Notes and code notebooks.

### Identification of sourdough community classes

Sourdough community classes were identified using species-level relative abundance profiles of dominant fermentative bacteria (16S rRNA; Lactobacillales and Acetobacterales) and fungi (ITS; Saccharomycetales and Debaryomycetales). Both tables were combined for samples with available data from both markers (n = 593) and jointly renormalized, assigning equal total weight to bacterial and fungal profiles per sample. Bray-Curtis dissimilarities were calculated from the combined profiles, followed by hierarchical clustering using Ward’s linkage^93^. Five classes were selected based on clustering separation and interpretability (Fig. S23). Sensitivity to clustering methodology was evaluated by comparing hierarchical clustering, K-means and Gaussian mixture models using Bray-Curtis and Jaccard dissimilarity profiles. Agreement between methods was quantified using adjusted Rand indices and normalized mutual information, while cluster separation was evaluated in the original relative-abundance feature space (to increase robustness) using silhouette scores^65^, Calinski-Harabasz indices^94^ and Davies-Bouldin indices^66^ (Table S3-S4).

### Differential abundance analysis between community classes

Taxonomic enrichment within the five microbial community classes was assessed separately for bacterial and fungal taxa using ANCOM-BC2^95^ implemented through the q2-composition ancombc2 plugin. For each community class, a separate one-versus-rest comparison was performed, contrasting samples assigned to the focal class against all remaining samples. Community-class membership was included as the fixed effect, with the pooled non-focal samples (“Other”) specified as the reference group. Structural zeros were identified and accounted for, and taxa occurring in fewer than 5% of samples were excluded. P-values were FDR-BH adjusted, and taxa with significant positive log-fold changes were considered enriched in the respective community class, whereas significant negative log-fold changes indicated depletion relative to the remaining samples.

### Concordance of metabolomics and microbiota data

Concordance between microbial community composition and metabolomic profiles was assessed using Procrustes analysis^96^. Bacterial (16S) and fungal (ITS) communities were represented using ASV-, OTU-, and k-mer-based feature tables, considering both all identified taxa and dominant fermentative taxa. Microbial community dissimilarities were calculated using BrayCurtis and Jaccard metrics, followed by principal coordinate analysis (PCoA). LC-MS/MS metabolomic profiles were evaluated using alternative transformations (log transformation, total-sum scaling and z-score standardization), followed by Euclidean distance calculation. Statistical significance of concordance was assessed using permutation testing (1,000 permutations), in which sample labels were randomized and Procrustes disparities recalculated to obtain empirical P-values.

### Definition and application of the core score

To jointly account for taxon prevalence and relative abundance, we developed a composite index, hereafter termed the core score. For each taxon i among all taxa k, prevalence ( *prev_i_*) was calculated as the fraction of samples in which relative abundance exceeded 0.001, and *r_i_* as its mean relative abundance across all samples. Mean abundance was log-transformed with a pseudocount of 10^-6^ (eq. 5), after which prevalence ( *prev_i_*) (eq. 6) and log-mean abundance ( *l_i_*) (eq. 7) were independently min-max scaled across taxa. To avoid division by zero for zero-range inputs, a small offset *δ* was added to the denominator, with *δ* = 10^-9^ used throughout this study. The core score was subsequently calculated as the product of scaled prevalence and scaled log-mean abundance (eq. 8).

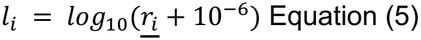

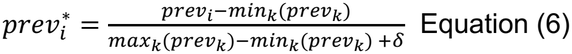

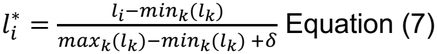

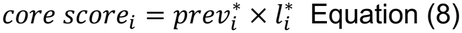

Core scores were calculated from species-collapsed relative-abundance tables separately for bacterial and fungal communities. For Sankey visualization, species-level core scores were summed across successive taxonomic ranks (genus to domain) to determine branch widths. The core score calculation was subsequently implemented as the QIIME 2 plugin q2-core and made publicly available for community use on the QIIME 2 Library (https://library.qiime2.org/plugins/bokulich-lab/q2-core). The plugin retains the implementation used in this study, while replacing the numerical scaling offset *δ* with explicit handling of zero-range inputs (zero assignment if the range is zero) and allowing the prevalence threshold, log-transform offset and mean-abundance calculation to be adjusted for broader applications.

### Cross-kingdom microbial network inference

Bacterial (16S V4) and fungal (ITS) ASV tables were collapsed to species level, retaining taxa with cumulative relative abundance ≥5 × 10⁻⁴ and prevalence ≥1%. Relative-abundance tables were combined and analyzed either across all taxa or restricted to dominant fermentative orders (Lactobacillales, Acetobacterales, Saccharomycetales and Debaryomycetales). Following multiplicative zero replacement, centered log-ratio (CLR) transformation and z-score standardization, sparse conditional association networks were inferred using graphical lasso as previously described^8^. Networks were constructed globally and separately for each microbial community class, with additional comparisons between household and commercial sourdoughs. Positive and negative edges represented positive and negative conditional associations, respectively. Edge stability was assessed across 200 random subsamples (80% of samples, without replacement). Edges recovered in ≥70% of iterations were retained, applying this threshold independently to overall, positive and negative edge-selection frequencies to generate three distinct stability-filtered networks. Stable networks were characterized using degree, weighted degree (strength), betweenness, closeness and eigenvector centrality. Taxa were classified into four ecological node archetypes based on prevalence (≥50%) and weighted connectivity (sum of absolute partial-correlation weights ≥0.7): prevalent connectors, rare but interactive taxa, prevalent but weakly embedded taxa, and peripheral taxa. Archetype distributions were compared using taxon counts and mean relative abundances, while the core score (Eq. 8) quantified prevalence-abundance importance independently of network connectivity. Species-level association balance was calculated as the difference between summed positive and absolute negative edge weights, normalized by total absolute association strength of a node. Bacterial-bacterial, fungal-fungal and cross-kingdom association frequencies (only of stable edges) were compared across community classes and association signs.

### Metabolite co-variation network analysis

Modules of co-varying metabolites were identified using Weighted Gene Co-expression Network Analysis (WGCNA)^97^ on log-transformed and z-score standardized LC-MS/MS metabolite intensities. Pairwise correlations were converted into a signed adjacency matrix using a soft-thresholding power of 9, selected based on the scale-free topology criterion (signed R² ≥ 0.8). Topological overlap matrices (TOM) were calculated, followed by hierarchical clustering and dynamic tree cutting (deepSplit = 2, minimum module size = 3)^98^. Similar modules were merged based on eigengene correlations (merge cut height = 0.25). Module eigengenes (MEs), defined as the first principal component of each module, summarized metabolite variation across samples. Module membership (kME) was calculated as the correlation between individual metabolites and their respective ME to identify hub metabolites. For each microbial community class, module activity was compared against all remaining samples using differences in mean eigengene values and Welch’s t-tests, with BH-FDR correction applied across modules within each class. Modules were then annotated based on their dominant hub metabolites and shared biochemical classes (Table S5).

### Community-class associations with functional pathways

Intelligrate-predicted KEGG pathway relative abundances were aggregated into functional superpathways by summing pathways assigned to each category. Associations with microbial community classes were quantified using Spearman correlations between superpathway abundances and binary class membership (one-versus-rest). Superpathways with variance ≤10^-8^ were excluded, and P-values were adjusted using BH-FDR separately within each class. Hierarchical clustering of the resulting class-specific correlation profiles was performed using Euclidean distance and average linkage, with the dendrogram partitioned into two functional regimes (Fig. 4c).

### Pathway-metabolite associations

Associations between aromatic amino acid pathway gene counts and metabolite abundances were assessed using Spearman correlations across all samples and separately within each microbial community class. To account for differences between community classes, partial rank correlations were additionally calculated by independently residualizing ranked pathway and metabolite values (log-scaled) against dummy-coded class membership using ordinary least squares regression, followed by correlation of the residuals. BH-FDR correction was applied across pathway-metabolite pairs separately for each analysis group (overall, class-adjusted and individual classes; Fig. 4g).

### Supervised classifications using multi-omics features

Random Forest (RF) classifiers^99^ were trained to predict geographic origin, flour type, microbial community classes and fruity aroma from individual and combined metadata, bacterial (16S), fungal (ITS), metabolomic (LC-MS/MS) and functional (KO) feature tables. Multiclass targets were evaluated in a one-versus-rest framework, excluding categories with fewer than five samples. Models were implemented in scikit-learn using RF-based feature selection (SelectFromModel; 200 trees, median importance threshold) followed by RF classification (500 trees), both with balanced subsampling class weights. Performance was evaluated using five-fold stratified cross-validation, with feature selection performed independently within each training fold and receiver operating characteristic (ROC) curves and area under the curve (AUC) calculated from out-of-fold predictions. Feature contributions were quantified using SHapley Additive exPlanations (SHAP; TreeExplainer) on models refitted to the complete dataset. For microbial community class predictions (Fig. 3), class-specific SHAP contributions were summarized as mean ± standard deviation among samples with high feature values (≥90th percentile for continuous variables; presence for binary variables). For fungal RF models predicting citizen-reported fruity aroma, positive-class SHAP values were calculated using centered log-ratio (CLR)-transformed fungal abundances. Species-specific relative-abundance thresholds were defined at 5% quantile increments among non zero observations. At each threshold, mean SHAP contributions were calculated across samples at or above that abundance (minimum three samples), and consecutive thresholds with positive mean contributions defined fruitiness-associated abundance ranges (Fig. 5b). Ranges reaching the highest evaluable threshold were considered open-ended. For five selected fungi (*Monosporozyma servazzii, Wickerhamomyces anomalus, Hanseniaspora uvarum, Starmerella apicola* and *Hanseniaspora valbyensis*), separate RF models predicted whether their relative abundances fell within these ranges using environmental and fermentation-related metadata. Positive-class SHAP values from models fitted to the complete dataset were averaged across intervals of continuous predictors or categories of categorical predictors to identify conditions associated with increased or decreased predicted probabilities of reaching fruitiness-associated abundances (Fig. 5e-g).

### Multi-omic integration by Multiple Factor Analysis

Bacterial (16S), fungal (ITS), predicted functional (KO) and metabolomic (LC-MS/MS) profiles were integrated using Multiple Factor Analysis (MFA; FactoMineR, R)^100^. Analyses included 597 samples with complete data across all four layers, each represented as a separate quantitative block. Microbial profiles were restricted to dominant fermentative taxa. Five MFA dimensions were retained (ncp = 5), with the first two used for visualization. Associations with previously defined microbial community classes (n = 593) were assessed using PERMANOVA on distances derived from the first five MFA dimensions. Selected continuous metadata variables and sensory descriptors were projected onto the ordination as regression vectors, while categorical variables were represented by group centroids.

### Spatial surface estimation

Geographic distributions of microbial features were estimated using sampling-density-corrected Gaussian kernel smoothing on a 10 km grid (bandwidth = 120 km). For each grid cell, the kernel-weighted sum of feature values was divided by the kernel-weighted sampling density, yielding local estimates of mean relative abundance or prevalence while accounting for uneven sampling effort. For prevalence estimates, relative abundances were binarized using a minimum detection threshold before smoothing. To limit extrapolation and unstable estimates, grid cells within the lowest 10% of estimated sampling density were excluded, and predictions were restricted to the convex hull of sampling locations with a 50 km buffer. Surfaces were visualized using CARTO Positron basemaps and Contextily (Python), with identical parameters applied across fruity-aroma associated fungal species maps.

### Computational implementation

Unless otherwise stated, analyses were performed in Python (v3.10.14), using pandas^101^ and numpy^102^ for data processing, scikit-learn^103^ for machine learning and dimensionality reduction, and statsmodels^104^ for statistical modeling. Visualizations were generated with Seaborn^105^, Matplotlib^106^ and NetworkX^107^, with GeoPandas^108^ and Contextility used for spatial analyses and mapping.

### AI-assistance

GitHub Copilot, ChatGPT, and Codex were used to assist with software development and testing, exploration of methodological approaches, debugging, documentation, and refinement of the manuscript text. All AI-assisted outputs were critically reviewed and, where applicable, tested and modified by the authors, who take full responsibility for the integrity of the work.

## Data availability

All amplicon marker gene data have been deposited on EBI-ENA under accession number PRJEB124233 and PRJEB124237 (16S), PRJEB124235 and PRJEB124238 (ITS).

## Code availability

Code for bioinformatic processing, statistical analyses, and machine-learning models, and generating a custom PICRUSt2 database is publicly available on GitHub (https://github.com/bokulich-publications/flour-power). Code for citizen-science workflows, including personalized report generation, and information about chatbot generation is publicly available on GitHub (https://github.com/bokulich-publications/personalized-microbiome-reporting). Intelligrate is publicly available as a Python package (https://github.com/anninameyer/Intelligrate), and the core-score calculation is implemented and publicly available as the QIIME 2 plugin q2-core (https://library.qiime2.org/plugins/bokulich-lab/q2-core).

## Acknowledgements

The authors acknowledge financial support from the project HealthFerm, which is funded by the European Union under the Horizon Europe grant agreement No. 101060247 and by the Swiss State Secretariat for Education, Research and Innovation (SERI) under contract No. 22.00210. Views and opinions expressed are however those of the author(s) only and do not necessarily reflect those of the European Union nor European Research Executive Agency (REA). Neither the European Union nor REA can be held responsible for them.

The authors thank Michal Ziemski, Luisa Ferreira and Chumei Tang, and the entire Microbial Systems and Bioinformatics group for (mental) support in data collection and processing, and the Genomic Diversity Center of ETH Zürich for their support with amplicon library preparation. The microbiome amplicon sequencing was performed at the Functional Genomics Center Zurich of University of Zurich and ETH Zurich, shotgun metagenomic sequencing at Microsynth AG, Switzerland.

The authors further would like to thank all citizen scientists who participated in the project and curiously continue feeding their sourdoughs, with or without explanations and inputs by Dough-Pro!

## Author information

Annina R. Meyer, Conceptualization, Formal analysis, Investigation, Visualization, Methodology, Software development, Sample collection, Writing -original draft, Writing -review and editing; Jan P. Tan, Investigation, Methodology, Sample collection, Writing -review and editing; Michelle Neugebauer, Investigation, Methodology, Sample collection, Writing -review and editing; Rodrigo Hernandez Velazquez, Investigation, Methodology, Writing -review and editing; Vinzent Risch, Software development, Writing -review and editing; Larissa Kälin, Investigation, Methodology, Writing -review and editing; Nima Fouladi Ghareshiran, Thomas Gettemans, Chiara Viretto, Emanuela-Catalina Ionetic, Sample collection, Writing -Review and editing. Rossana Coda, Medana Zamfir, Stefan Weckx, Luc De Vuyst, Supervision, Funding acquisition, Writing -review and editing. Laura Nyström, Resources, Supervision, Funding acquisition, Writing -review and editing; Nicholas A. Bokulich, Conceptualization, Resources, Supervision, Funding acquisition, Writing -original draft, Writing -review and editing.

## Ethics declaration

The authors declare no competing interests.

## Notes

### Competing Interest Statement

The authors have declared no competing interest.

