## Supplementary information for "Environment and anthropogenic selection jointly predict microbiome organization in sourdough"

### Supplementary figures

**a**

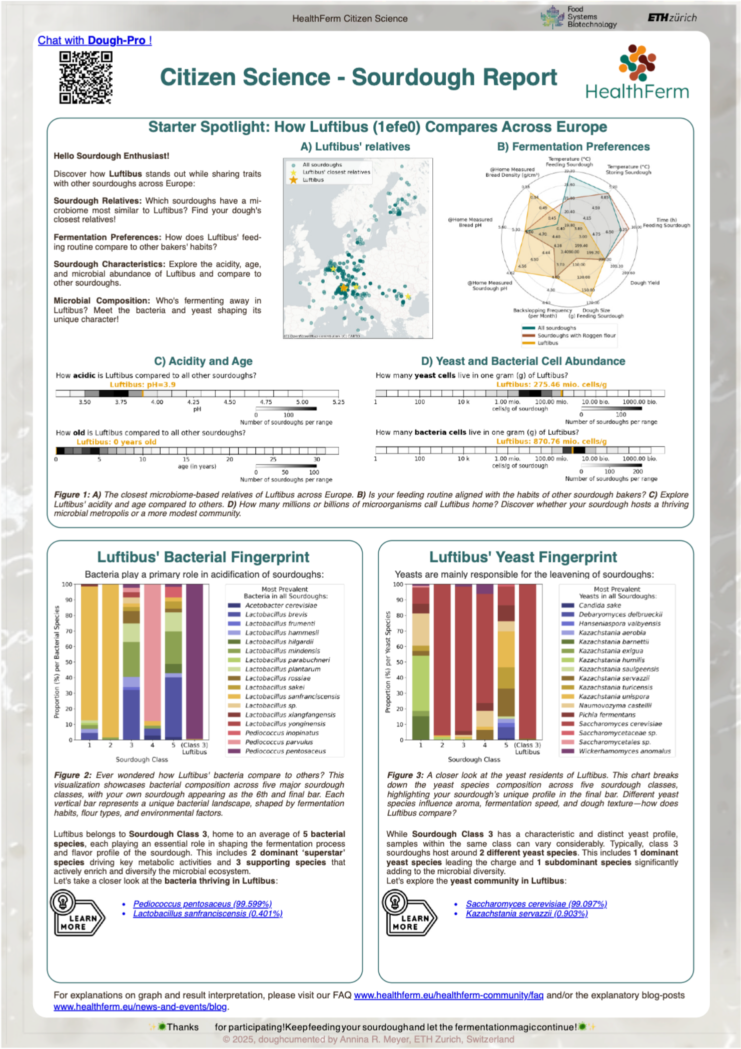

HealthFerm Citizen Science

Food Systems Biotechnology

ETH zürich

Chat with **Dough-Pro** !

#### Citizen Science - Sourdough Report

HealthFerm

##### Starter Spotlight: How Luftibus (1efe0) Compares Across Europe

**Hello Sourdough Enthusiast!**

Discover how **Luftibus** stands out while sharing traits with other sourdoughs across Europe:

**Sourdough Relatives:** Which sourdoughs have a microbiome most similar to Luftibus? Find your dough's closest relatives!

**Fermentation Preferences:** How does Luftibus' feeding routine compare to other bakers' habits?

**Sourdough Characteristics:** Explore the acidity, age, and microbial abundance of Luftibus and compare to other sourdoughs.

**Microbial Composition:** Who's fermenting away in Luftibus? Meet the bacteria and yeast shaping its unique character!

###### A) Luftibus' relatives



###### B) Fermentation Preferences



###### C) Acidity and Age



###### D) Yeast and Bacterial Cell Abundance



***Figure 1: A)** The closest microbiome-based relatives of Luftibus across Europe. **B)** Is your feeding routine aligned with the habits of other sourdough bakers? **C)** Explore Luftibus' acidity and age compared to others. **D)** How many millions or billions of microorganisms call Luftibus home? Discover whether your sourdough hosts a thriving microbial metropolis or a more modest community.*

##### Luftibus' Bacterial Fingerprint

Bacteria play a primary role in acidification of sourdoughs:



***Figure 2:** Ever wondered how Luftibus' bacteria compare to others? This visualization showcases bacterial composition across five major sourdough classes, with your own sourdough appearing as the 6th and final bar. Each vertical bar represents a unique bacterial landscape, shaped by fermentation habits, flour types, and environmental factors.*

Luftibus belongs to **Sourdough Class 3**, home to an average of **5 bacterial species**, each playing an essential role in shaping the fermentation process and flavor profile of the sourdough. This includes **2 dominant ‘superstar’ species** driving key metabolic activities and **3 supporting species** that actively enrich and diversify the microbial ecosystem.
Let's take a closer look at the **bacteria thriving in Luftibus**:

LEARN MORE

- *Pediococcus pentosaceus (99.599%)*
- *Lactobacillus sanfranciscensis (0.401%)*

##### Luftibus' Yeast Fingerprint

Yeasts are mainly responsible for the leavening of sourdoughs:



***Figure 3:** A closer look at the yeast residents of Luftibus. This chart breaks down the yeast species composition across five sourdough classes, highlighting your sourdough’s unique profile in the final bar. Different yeast species influence aroma, fermentation speed, and dough texture—how does Luftibus compare?*

While **Sourdough Class 3** has a characteristic and distinct yeast profile, samples within the same class can vary considerably. Typically, class 3 sourdoughs host around **2 different yeast species**. This includes **1 dominant yeast species** leading the charge and **1 subdominant species** significantly adding to the microbial diversity.
Let's explore the **yeast community in Luftibus**:

LEARN MORE

- *Saccharomyces cerevisiae (99.097%)*
- *Kazachstania servazzii (0.903%)*

For explanations on graph and result interpretation, please visit our FAQ www.healthferm.eu/healthferm-community/faq and/or the explanatory blog-posts www.healthferm.eu/news-and-events/blog.

✨🦠Thanks for participating! Keep feeding your sourdough and let the fermentation magic continue!🦠✨


© 2025, doughcumented by Annina R. Meyer, ETH Zurich, Switzerland


**b**

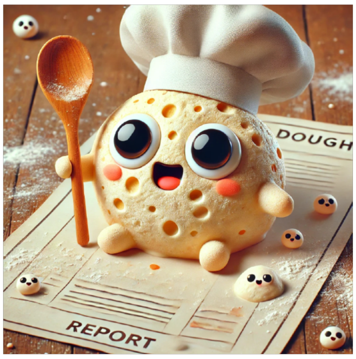



**c**

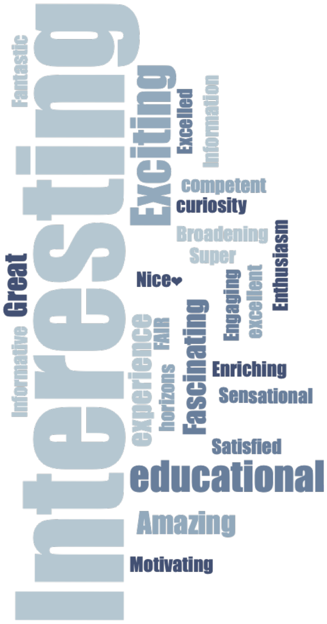



**d**

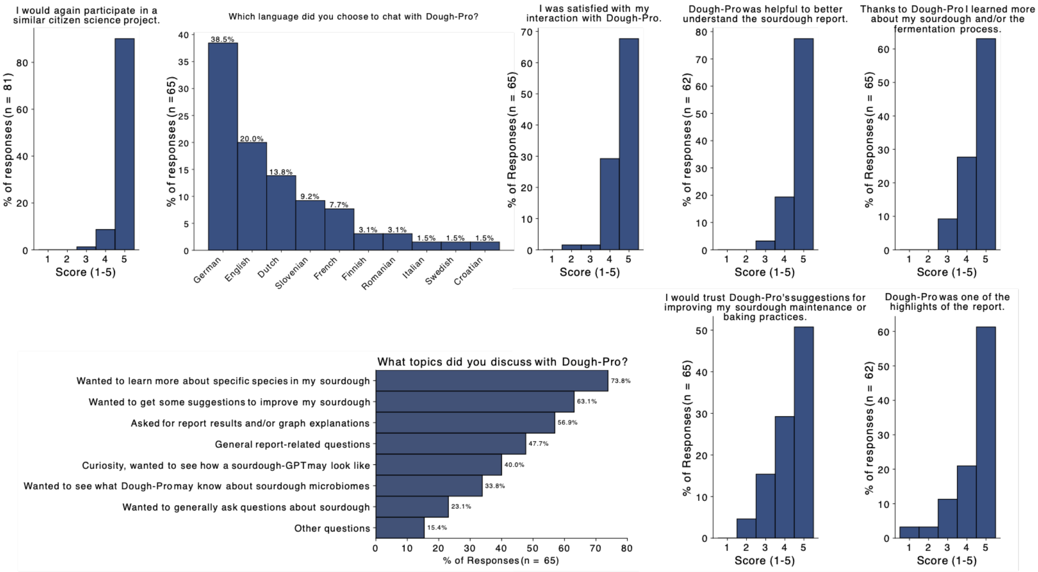

**Supplementary Figure 1. Generative AI-assisted next-generation sourdough citizen science. a**, Example of a personalized participant report comparing an individual sourdough sample with the full cohort. Reports (n = 660) integrate sample metadata, physicochemical properties (acidity), culture-based microbial quantification (colony-forming units of lactic acid bacteria and yeasts), and bacterial and fungal community profiles. They also provide access to the Dough-Pro chatbot, HealthFerm citizen science FAQ, and project blog. **b**, Self-generated image of the OpenAI-based sourdough assistant “Dough-Pro.” **c**, Single-word descriptions of participants’ overall project experience, collected through a Microsoft Forms survey (n = 90 overall feedbacks) accessible directly via Dough-Pro and via a link in the report distribution email. **d**, Additional survey responses summarizing participants’ experiences and perceived value of the citizen science workflow, including interactions with Dough-Pro.

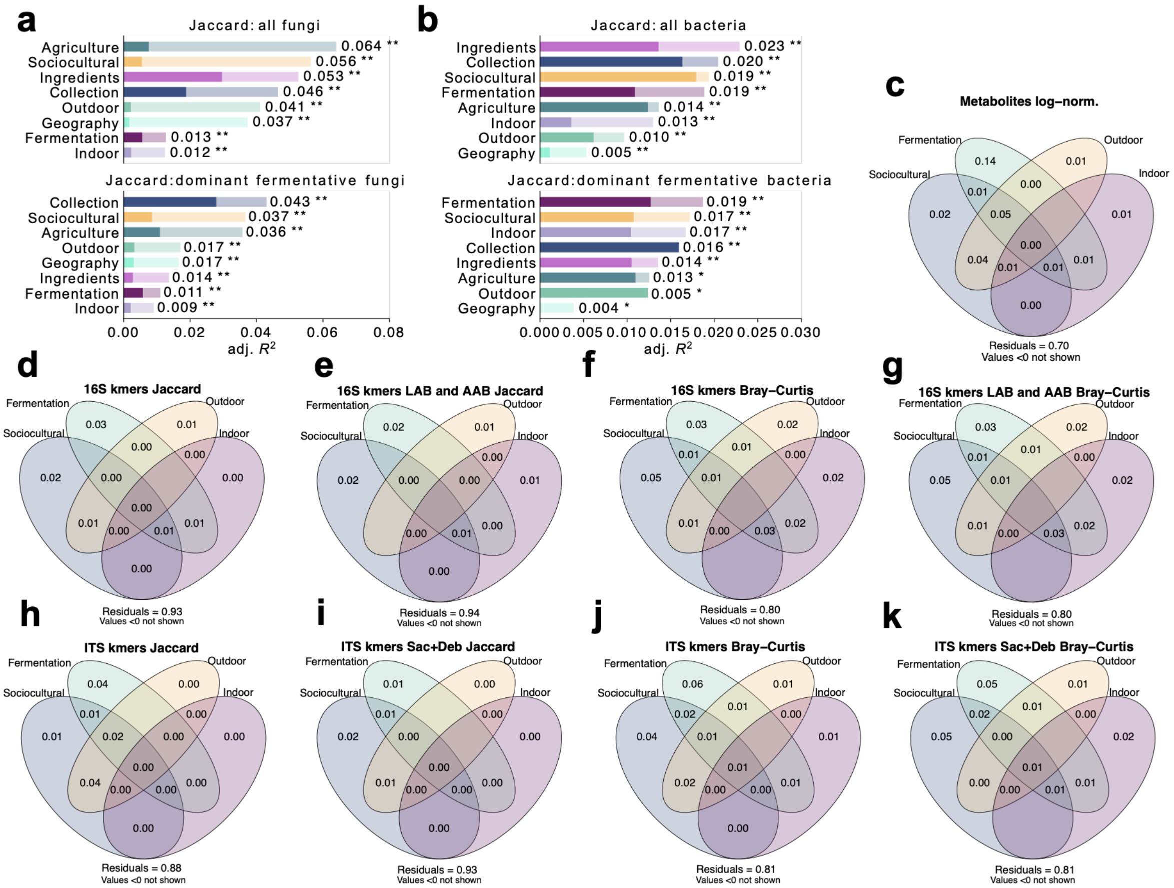


**Supplementary Figure 2. Multi-omics variance partitioning across environmental and fermentation drivers. a-b**, Distance-based redundancy analysis (dbRDA) and block-wise variance partitioning of fungal **(a)** and bacterial **(b)** community composition based on Jaccard dissimilarities of ITS and 16S V4 k-mer profiles, respectively. Analyses include all taxa (top) and fermentation-associated taxa (bottom; bacteria: Lactobacillales and Acetobacterales; fungi: Saccharomycetales and Debaryomycetales). Metadata variables were grouped into eight predefined blocks: ingredients, fermentation, sociocultural, agriculture, indoor, outdoor, geography, and collection bias. Marginal (total) and unique (block-adjusted) explained variance are shown for each block, with significance of marginal effects determined using Benjamini-Hochberg false discovery rate (BH-FDR) correction. **c-k**, Distance-based variance partitioning across the metabolome **(c)**, bacterial k-mer profiles **(d-g)**, and fungal k-mer profiles **(h-k)**. The unexplained variance fraction is indicated below each panel.

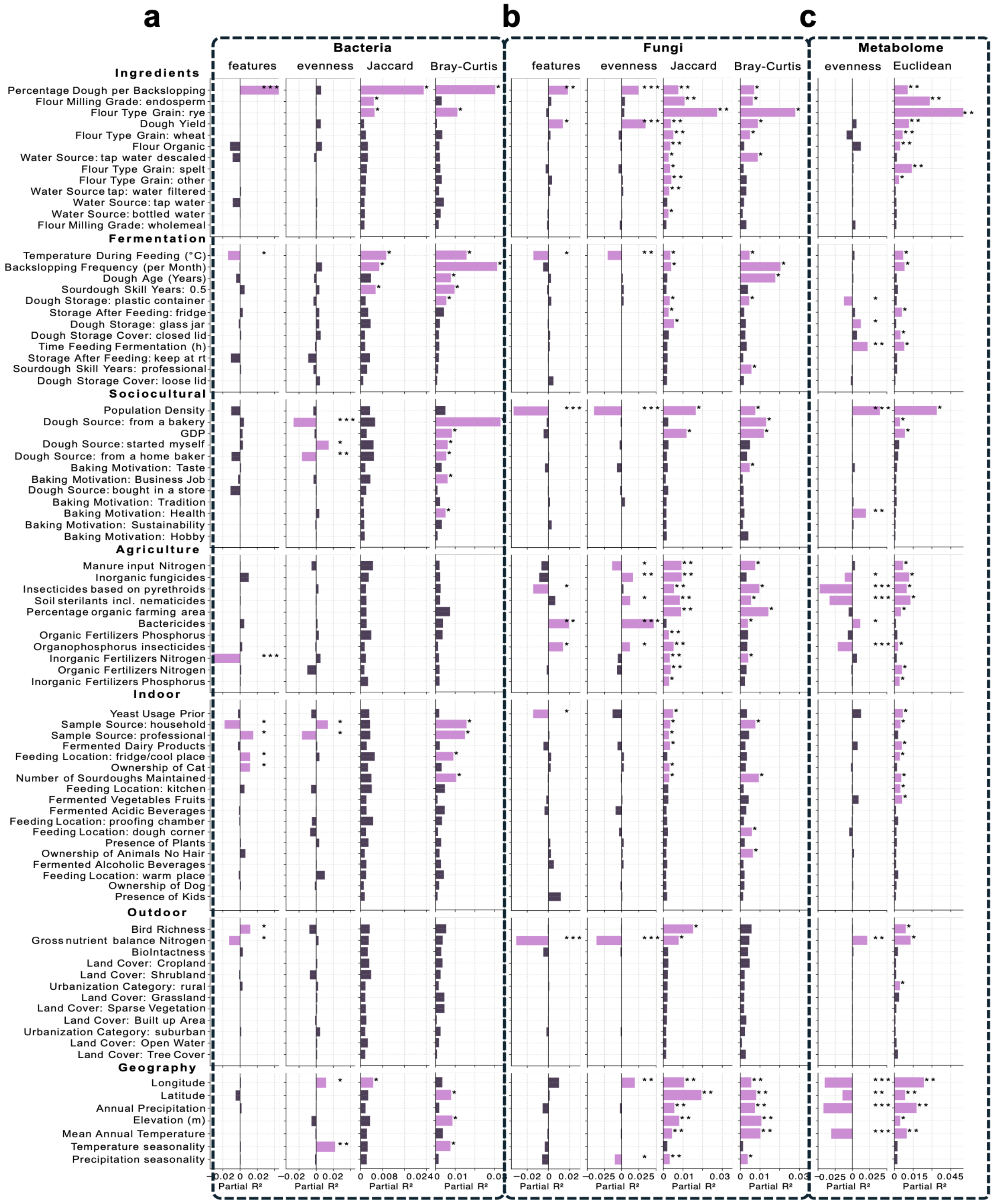


**Supplementary Figure 3. Multi-omics resolves drivers of sourdough ecosystem structure. a-b**, Variable-level contributions within predefined metadata blocks to bacterial **(a)** and fungal **(b)** alpha diversity (richness and Pielou’s evenness) and beta diversity (Jaccard and Bray-Curtis dissimilarities) for all identified taxa. Alpha-diversity associations were estimated using block-wise ordinary least squares (OLS) models, with partial $R^2$ calculated from drop-one nested F-tests. Beta-diversity associations were assessed using distance-based redundancy analysis (dbRDA). **c**, Variable-level contributions to metabolomic evenness (TSS-normalized features) and beta diversity (Euclidean distances of log-transformed profiles). Partial $R^2$ values are shown, with significant associations highlighted (BH-FDR-adjusted $P < 0.05$). Variables are ranked within each metadata block by their aggregate contribution across all shown diversity metrics and omics blocks.

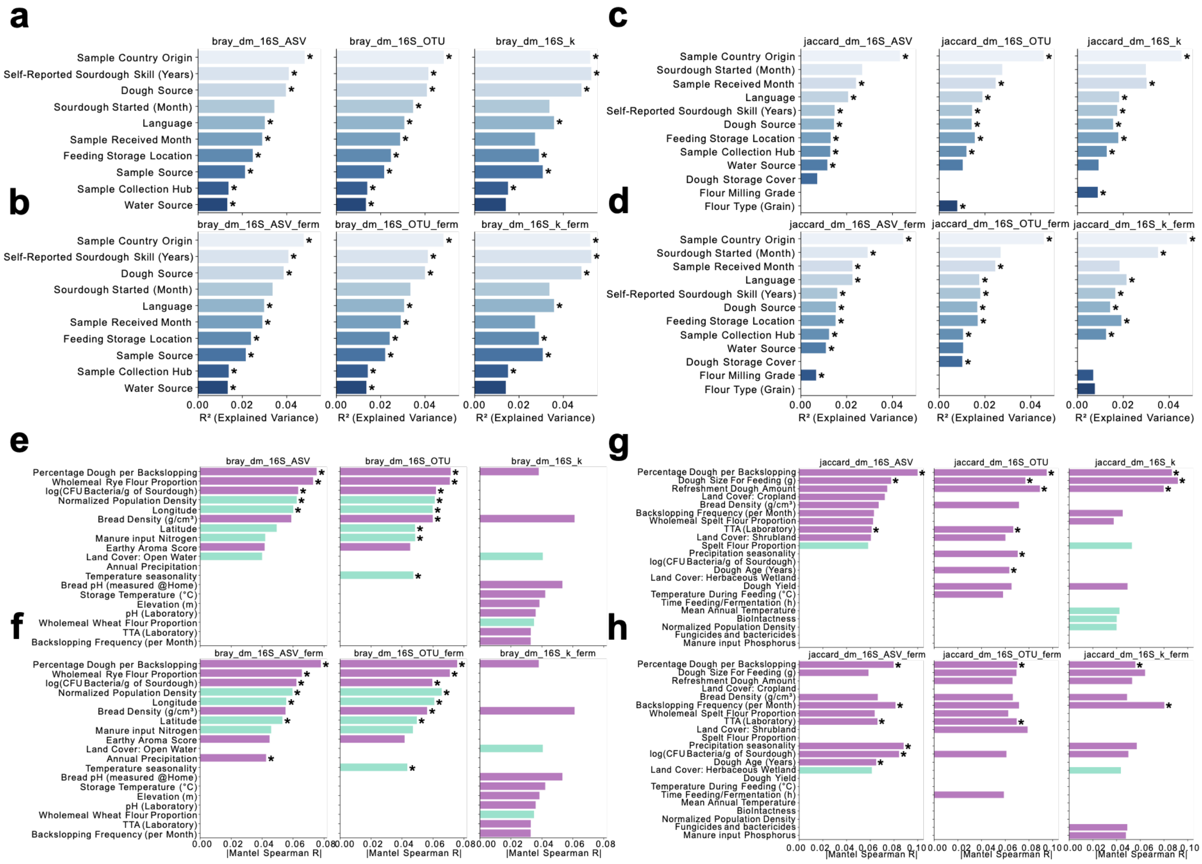


**Supplementary Figure 4. PERMANOVA variance explained by metadata variables and Mantel correlations across bacterial diversity metrics. a-d**, PERMANOVA $R^2$ values for categorical metadata variables based on Bray-Curtis **(a,b)** and Jaccard **(c,d)** dissimilarities of bacterial 16S V4 rRNA gene ASVs, OTUs, and k-mers. Analyses include all bacterial taxa **(a,c)** or only dominant fermentative taxa (Lactobacillales and Acetobacterales; **b,d**). The union of the ten variables explaining the most variance at each feature resolution is shown, ranked by explained variance. **e-h**, Spearman Mantel correlations between numerical metadata variables and Bray-Curtis **(e,f)** or Jaccard **(g,h)** dissimilarities across the same feature resolutions and taxonomic subsets (all taxa: **e,g**; dominant fermentative taxa: **f,h**). Variables with the strongest absolute correlations are shown, ranked by absolute Spearman correlation coefficient ($\rho$). Positive and negative correlations are indicated in pink and blue, respectively. Significant associations are marked by asterisks (BH-FDR-adjusted $P < 0.05$).

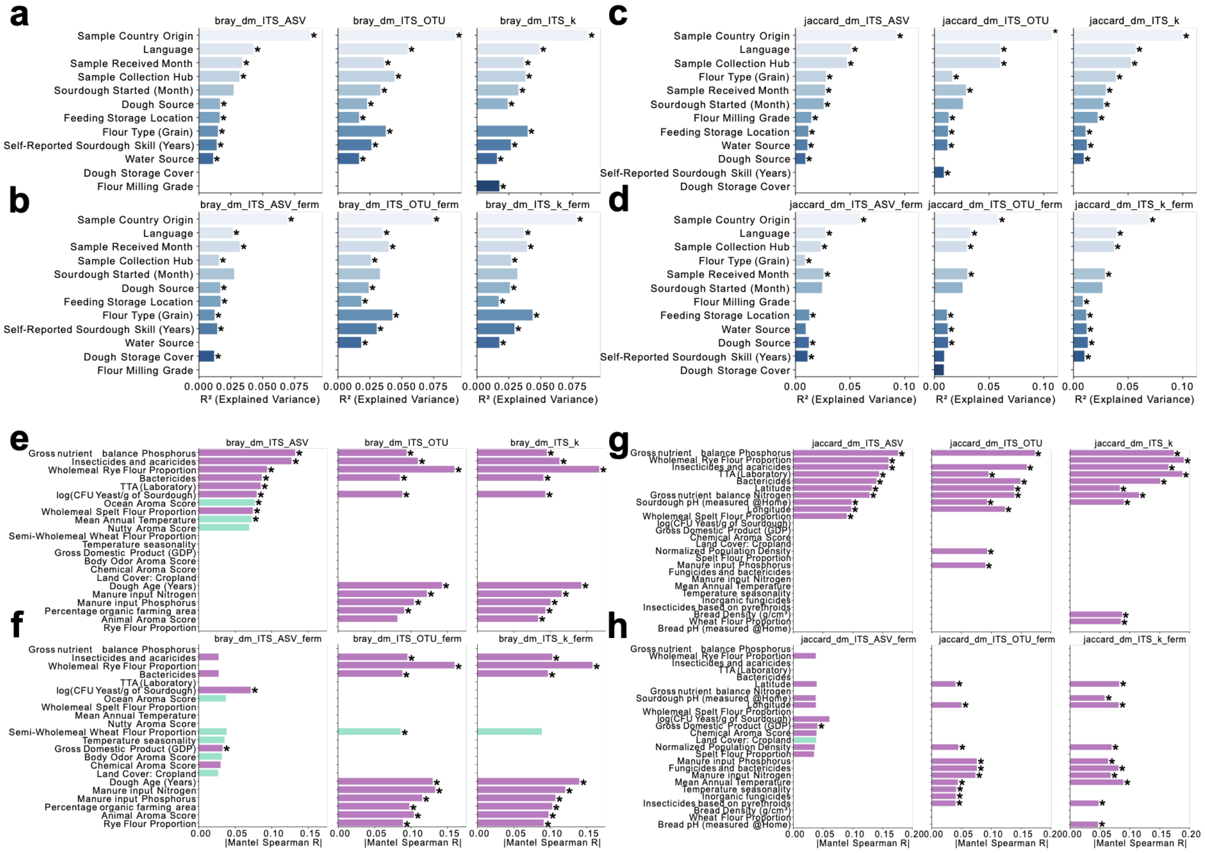


**Supplementary Figure 5. PERMANOVA variance explained by metadata variables and Mantel correlations across fungal diversity metrics**. **a-d**, PERMANOVA $R^2$ values for categorical metadata variables based on Bray-Curtis **(a,b)** and Jaccard **(c,d)** dissimilarities of fungal ITS ASVs, OTUs, and k-mers. Analyses include all fungal taxa **(a,c)** or only dominant fermentative taxa (Saccharomycetales and Debaryomycetales; **b,d**). The union of the ten variables explaining the most variance at each feature resolution is shown, ranked by explained variance. **e-h**, Spearman Mantel correlations between numerical metadata variables and Bray-Curtis **(e,f)** or Jaccard **(g,h)** dissimilarities across the same feature resolutions and taxonomic subsets (all taxa: **e,g**; dominant fermentative taxa: **f,h**). Variables with the strongest absolute correlations are shown, ranked by absolute Spearman correlation coefficient ($\rho$). Positive and negative correlations are indicated in pink and blue, respectively. Significant associations are marked by asterisks (BH-FDR-adjusted $P < 0.05$).

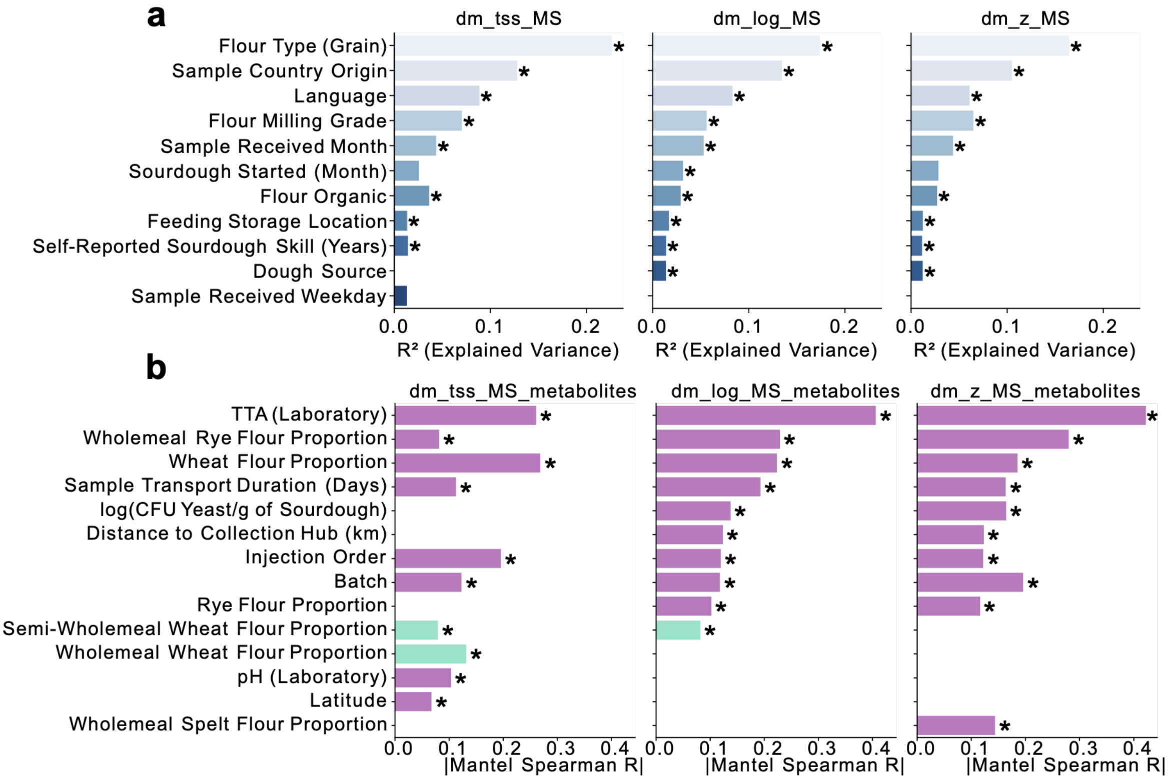


**Supplementary Figure 6. PERMANOVA variance explained by metadata variables and Mantel correlations across the sourdough metabolome. a**, PERMANOVA $R^2$ values for categorical metadata variables based on Euclidean distances of total sum-scaled (TSS), log-transformed, and z-score-standardized LC-MS/MS metabolomic profiles. The union of the ten variables explaining the most variance across the three transformations is shown, ranked by explained variance. **b**, Spearman Mantel correlations between numerical metadata variables and Euclidean distances of metabolomic profiles across the same transformations. Variables with the strongest absolute correlations are shown, ranked by absolute Spearman correlation coefficient ($\rho$). Positive and negative correlations are indicated in pink and blue, respectively. Significant associations are marked by asterisks (BH-FDR-adjusted $P < 0.05$).

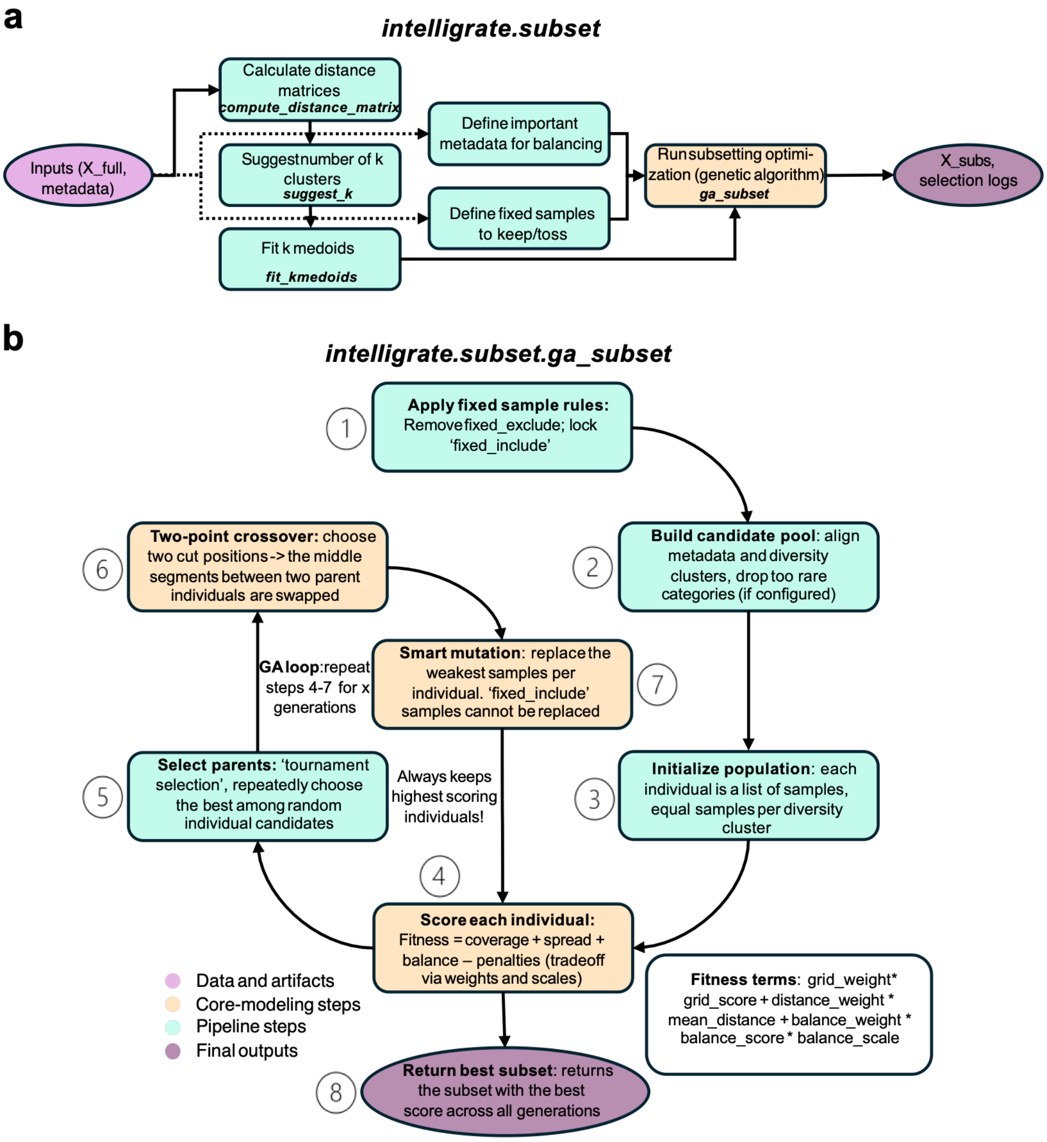



**Supplementary Figure 7. Intelligrate.subset pipeline for k-medoids-stratified representative sample selection. a**, Schematic overview of the intelligrate.subset pipeline. Pairwise microbiome dissimilarities are used for k-medoids clustering to identify diversity-representative candidate samples, followed by genetic algorithm (GA) optimization to balance microbial diversity, geographic representation, and sample metadata. **b**, Detailed GA optimization workflow. (1) Optional fixed inclusion/exclusion rules specify samples to retain or exclude (fixed_include/fixed_exclude). (2) A candidate pool is assembled from diversity clusters, with optional filtering of underrepresented metadata categories. (3) An initial population of candidate subsets is generated using user-defined sampling parameters. (4) Subsets are evaluated using weighted fitness functions accounting for metadata coverage, microbial diversity, and optional geographic representation. (5) High-scoring subsets are selected for the next generation. (6) Crossover combines parent subsets to generate new candidates. (7) Targeted mutation replaces low-contributing samples while preserving fixed inclusions. (8) Steps 4-7 are repeated until convergence, returning the highest-scoring subset balancing microbial diversity, geography, and metadata representation.

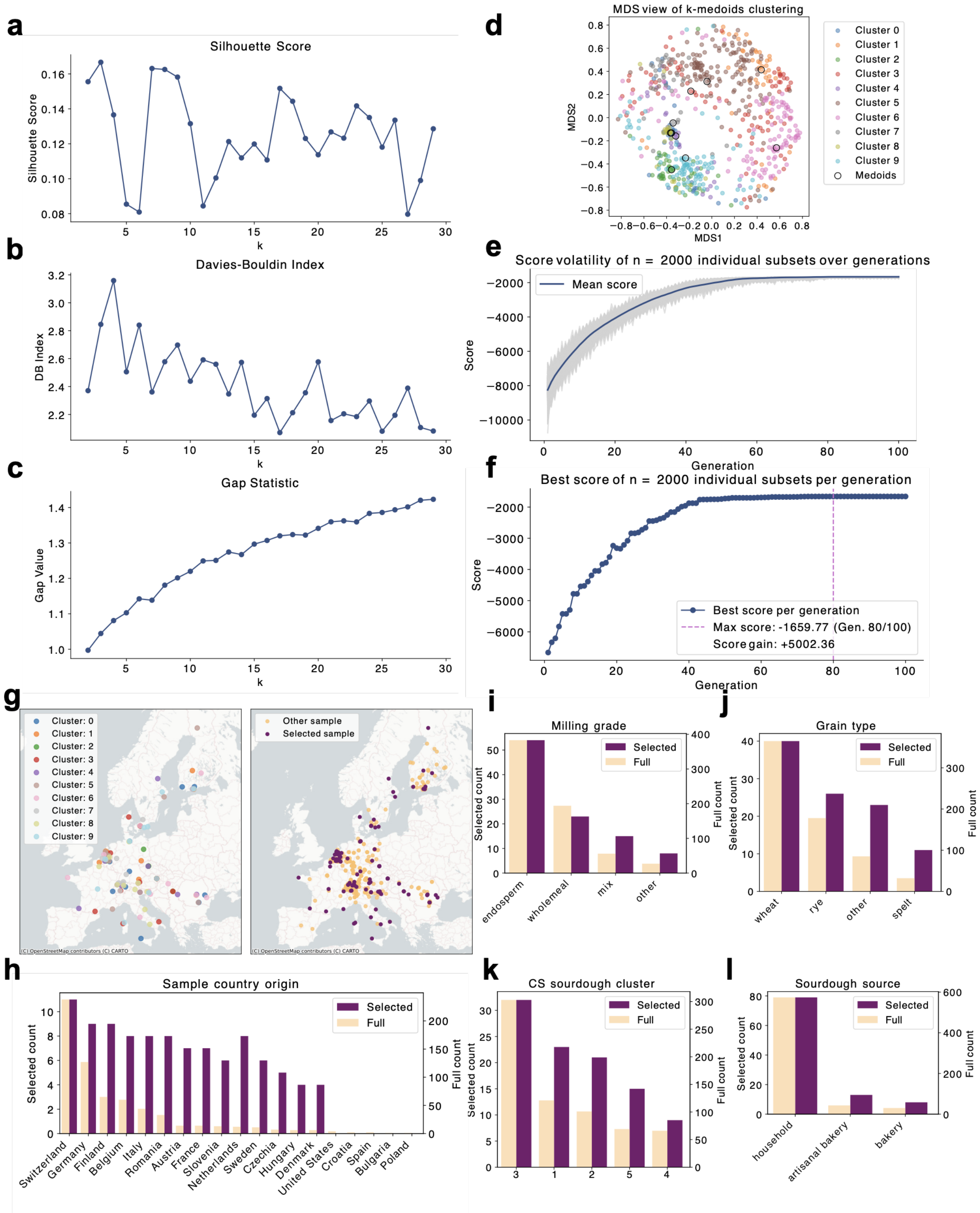



**Supplementary Figure 8. Validation and optimization outputs of the intelligrate.subset workflow.** **a-c**, K-medoids clustering diagnostics across k = 2-30, including silhouette score **(a)**, Davies-Bouldin index **(b)**, and gap statistic **(c)**, used to guide selection of the optimal number of clusters. **d**, Multidimensional scaling (MDS) visualization of the selected k-medoids solution (k = 10), chosen by jointly considering the three clustering metrics, showing cluster assignments and representative medoids. **e-f**, Genetic algorithm (GA) optimization diagnostics showing fitness score trajectories across generations **(e)** and the generation in which the highest-scoring solution was identified **(f)**. **g-l**, Comparison of metadata distributions between the full dataset and selected subset, including geographic coordinates **(g)**, country **(h)**, flour milling grade **(i)**, flour grain type **(j)**, citizen-science-derived sourdough diversity clusters **(k)**, and sourdough source **(l)**. While these variables were used for optimization in this study, intelligrate.subset supports arbitrary categorical metadata and geographic coordinates, as well as numerical variables following binning.

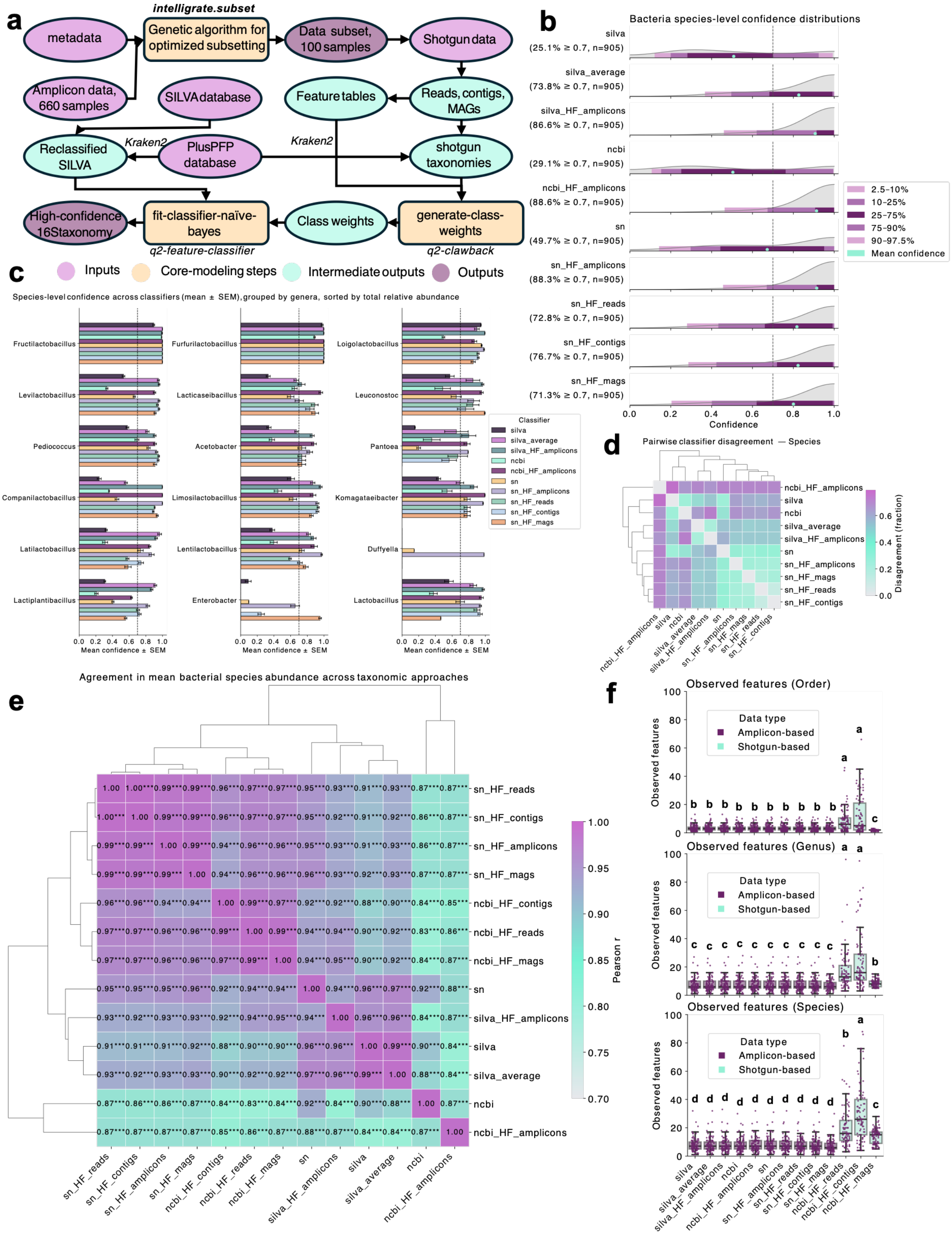


**Supplementary Figure 9. Dataset subsetting and amplicon-shotgun integration enable high-confidence bacterial species-level classification. a**, Overview of the intelligrate.subset workflow. A genetic algorithm selects a microbiome diversity- and metadata-representative subset for shotgun sequencing, generating reads, contigs, and metagenome-assembled genomes (MAGs). These are used to derive environment-specific taxonomic weights via q2-clawback, which are incorporated into weighted naïve Bayes classifiers for species-level classification of 16S rRNA gene (V4) amplicons. **b**, Distributions of species-level classification confidence (posterior probabilities from q2-feature-classifier) across unweighted and environment-weighted reference classifiers. Classifier labels denote: silva, SILVA reference; silva_average, SILVA average-weighted; silva_HF_amplicons, sourdough amplicon-weighted SILVA; ncbi, NCBI RefSeq reference; ncbi_HF_amplicons, sourdough amplicon-weighted NCBI; sn, SILVA reference taxonomy reclassified to NCBI labels using Kraken2 (to align with shotgun classifications); sn_HF_amplicons, amplicon-weighted sn; sn_HF_reads, shotgun read-weighted sn; sn_HF_contigs, shotgun contig-weighted sn; and sn_HF_mags, shotgun MAG-weighted sn classifier. **c**, Species-level classification confidence across the most abundant bacterial genera, stratified by classification method. **d**, Fraction of amplicon sequence variants (ASVs) with discordant species-level assignments across classification methods. **e**, Pearson correlations of mean bacterial species abundances across classification methods and sequencing approaches, calculated from matched samples, with BH-FDR-adjusted P values. **f**, Observed species richness (features collapsed to species level) across amplicon-based classifiers and shotgun-derived taxonomies (reads, contigs, MAGs). Compact letter displays (CLDs) indicate pairwise Mann-Whitney test results with BH-FDR correction; methods sharing a letter do not differ significantly.

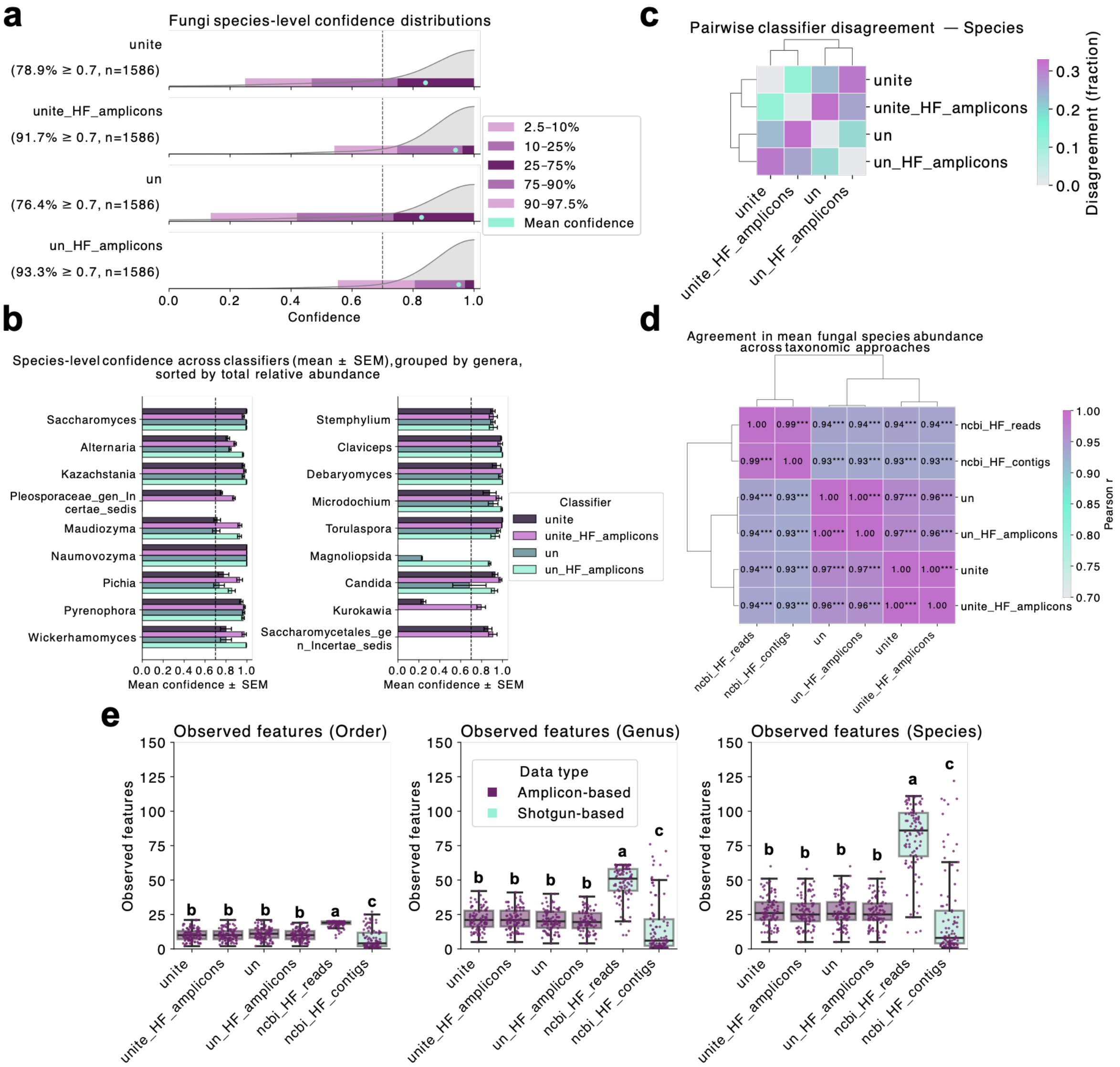


**Supplementary Figure 10. Classifier comparisons for high-confidence fungal species-level amplicon classification.** **a**, Distributions of species-level classification confidence (posterior probabilities from q2-feature-classifier) across unweighted and environment-weighted UNITE reference classifiers. Classifier labels denote: unite, UNITE reference; unite_HF_amplicons, sourdough amplicon-weighted UNITE; un, UNITE reference taxonomy partially reclassified to NCBI labels using Kraken2, with species-level assignments added where classification was previously unresolved; and un_HF_amplicons, amplicon-weighted un classifier. **b**, Species-level classification confidence across the most abundant fungal genera, stratified by classification method. **c**, Fraction of amplicon sequence variants (ASVs) with discordant species-level assignments across classification methods. **d**, Pearson correlations of mean fungal species abundances across classification methods and sequencing approaches, calculated from matched samples, with BH-FDR-adjusted P values. **e**, Observed species richness (features collapsed to species level) across amplicon-based classifiers and shotgun-derived taxonomies (reads and contigs). Compact letter displays (CLDs) indicate pairwise Mann-Whitney test results with BH-FDR correction; methods sharing a letter do not differ significantly.

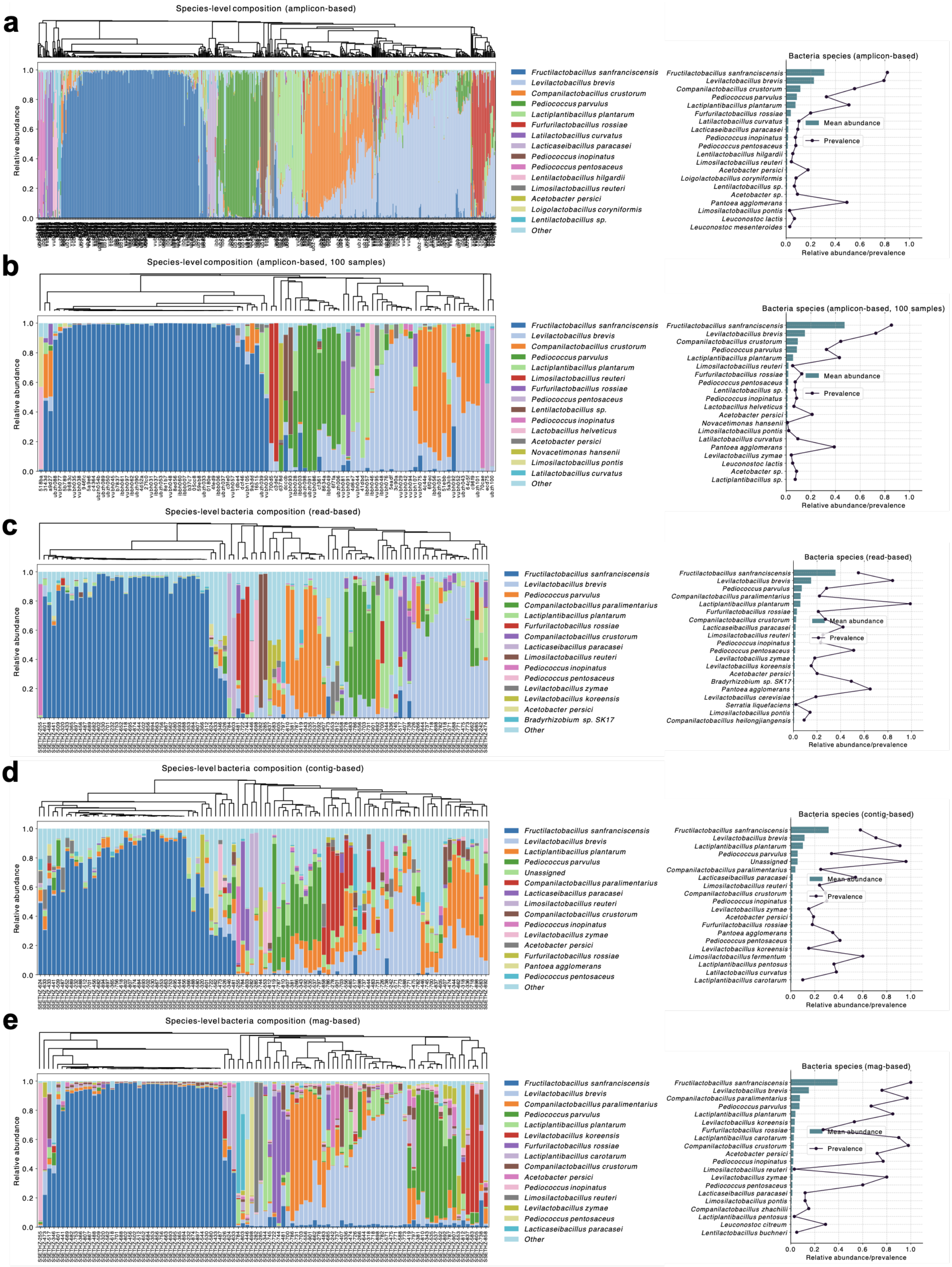


**Supplementary Figure 11. Species-level bacterial taxonomic profiles across sequencing approaches. a-e**, Relative abundances of the 15 most abundant bacterial species across the full 16S rRNA gene amplicon dataset **(a)**, the 100-sample amplicon subset selected using intelligrate.subset **(b)**, and matched shotgun metagenomic reads **(c)**, assembled contigs **(d)**, and metagenome-assembled genomes (MAGs) **(e)**. Bar plots show species-level relative abundances across samples. Accompanying plots (right) summarize the

20 most prominent species within each data layer based on their abundance and prevalence across samples.

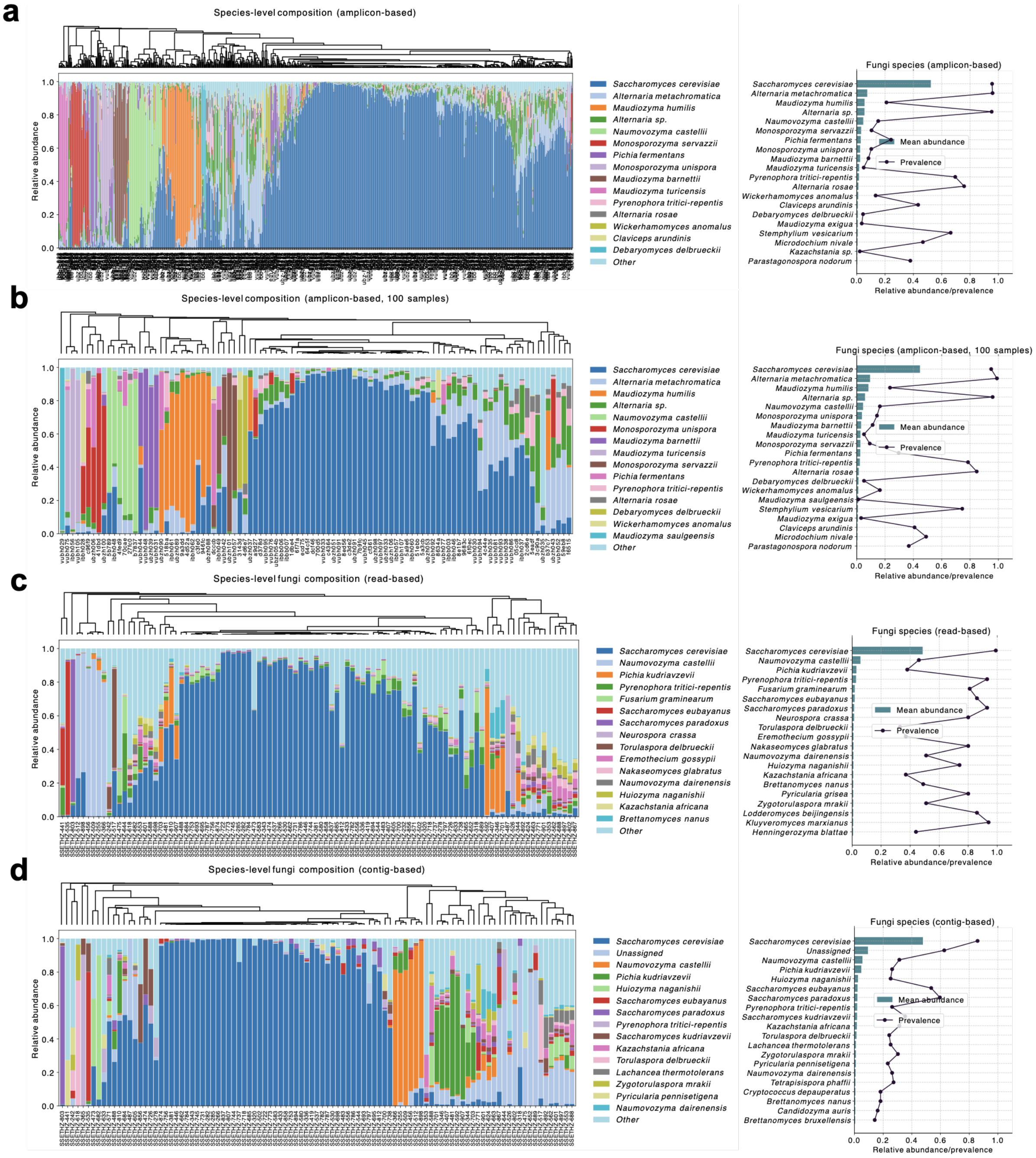


**Supplementary Figure 12. Species-level fungal taxonomic profiles across sequencing approaches. a-d**, Relative abundances of the 15 most abundant fungal species across the full ITS amplicon dataset **(a)**, the 100-sample amplicon subset selected using intelligrate.subset **(b)**, and matched shotgun metagenomic reads **(c)** and assembled contigs **(d)**. Bar plots show species-level relative abundances across samples. Accompanying plots (right) summarize the 20 most prominent species within each data layer based on their abundance and prevalence across samples.

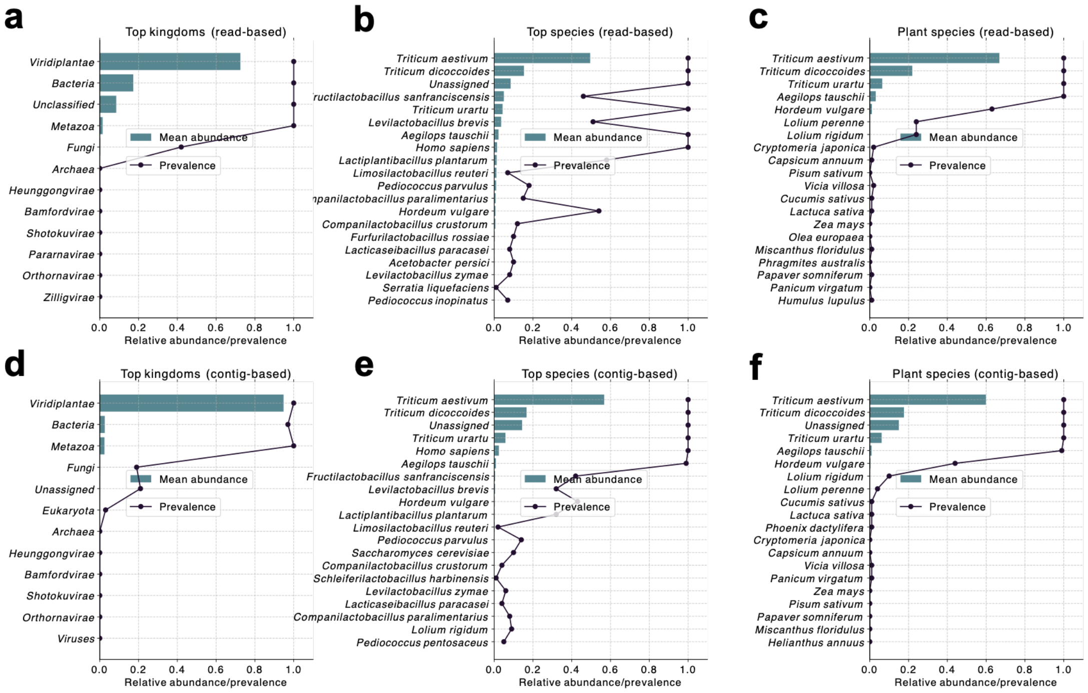


**Supplementary Figure 13. Shotgun-based taxonomic profiles across kingdoms and feature types. a-f**, Most abundant and prevalent taxa identified from shotgun metagenomic reads **(a-c)** and assembled contigs **(d-f)** across the 100-sample subset, including taxonomic kingdoms **(a,d)**, species **(b,e)**, and plant-derived species **(c,f)**. All profiles are shown without taxonomic filtering.

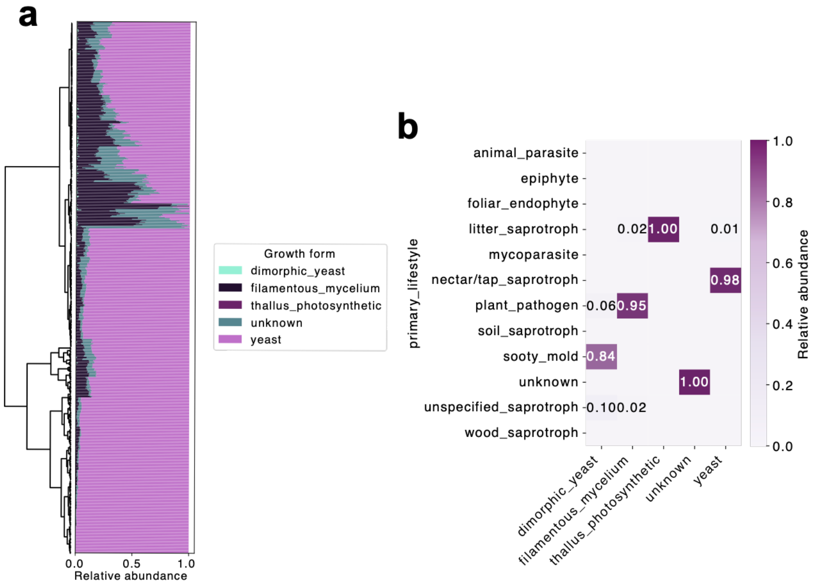


**Supplementary Figure 14. Fungal ecological traits sourdough microbiomes. a**, Fungal growth-form composition inferred using q2-fungal-traits, showing the prevalence and abundance of filamentous fungi alongside yeasts. **b**, Predicted primary lifestyles of filamentous fungi, with plant pathogenicity representing the predominant annotated category (via q2-fungal-traits).

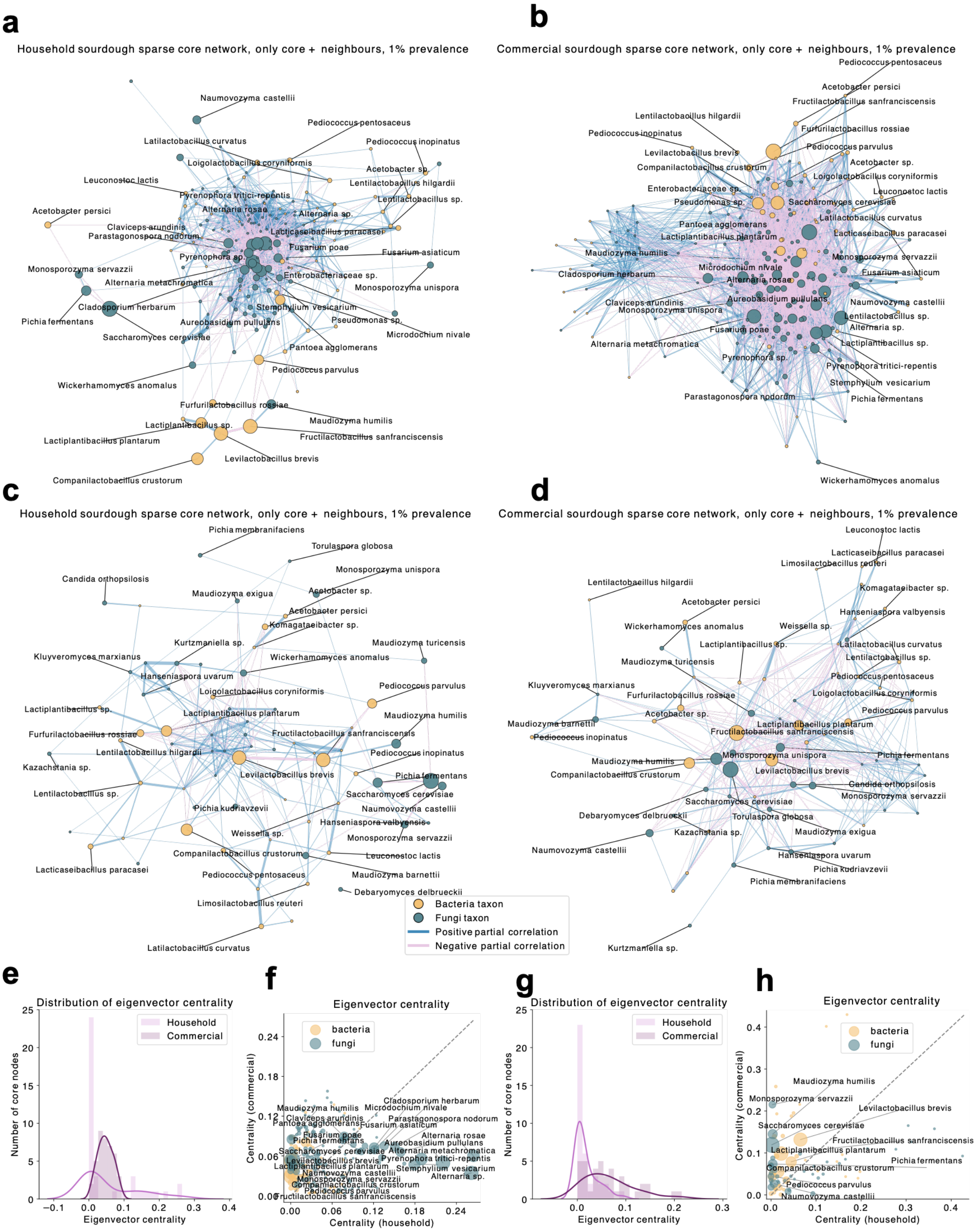



**Supplementary Figure 15. Sparse cross-kingdom association networks reveal environment-specific microbial organization. a-d**, Sparse conditional association networks inferred using graphical lasso on centered log-ratio (CLR)-transformed abundances, stratified by household **(a,c)** and commercial **(b,d)** sourdoughs. Networks include all taxa with ≥1% prevalence **(a,b)** or only dominant fermentative taxa (**c,d**; Lactobacillales, Acetobacterales, Saccharomycetales, and Debaryomycetales). Edges represent non-zero partial correlations, while node size reflects weighted prevalence-abundance importance (core score; Eq. 8). **e-h**, Distributions of eigenvector centrality comparing household and commercial sourdough networks for all taxa **(e,f)** and dominant fermentative taxa **(g,h)**. Node size additionally reflects core score in **(f,h)**.

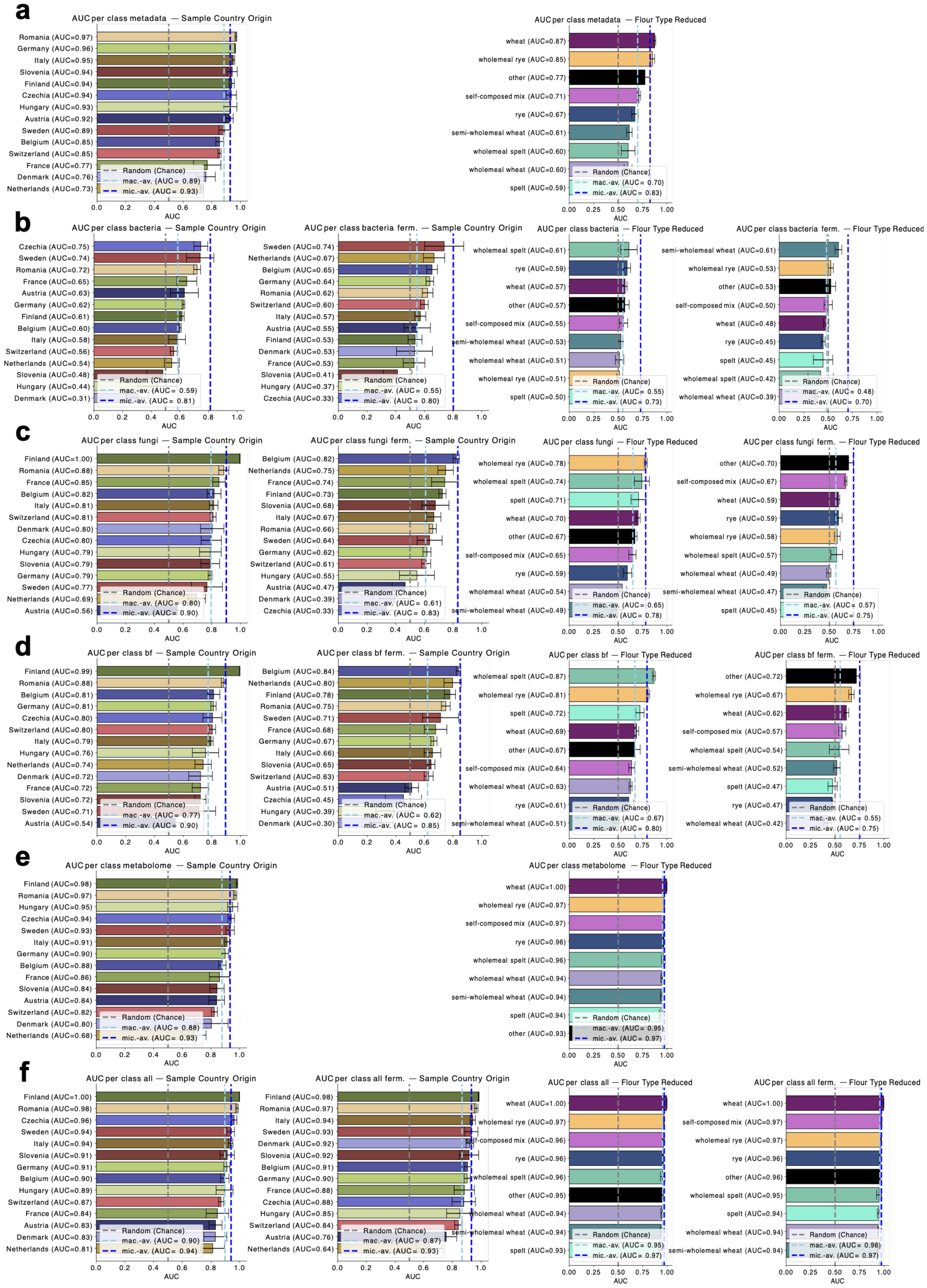



**Supplementary Figure 16. Predictive performance of multi-omics and metadata layers for sourdough origin and substrate.** Random forest classification performance, measured as area under the receiver operating characteristic curve (ROC AUC), for predicting country of origin (left two columns) and flour type (right two columns). Models were trained using **(a)**

metadata, **(b)** centered log-ratio (CLR)-transformed bacterial 16S V4 profiles, **(c)** CLR-transformed fungal ITS profiles, **(d)** combined bacterial and fungal profiles, **(e)** LC-MS/MS metabolomic profiles, or **(f)** all feature sets combined. Models incorporating microbial profiles were evaluated using either all taxa or only dominant fermentative taxa (labelled ferm.).

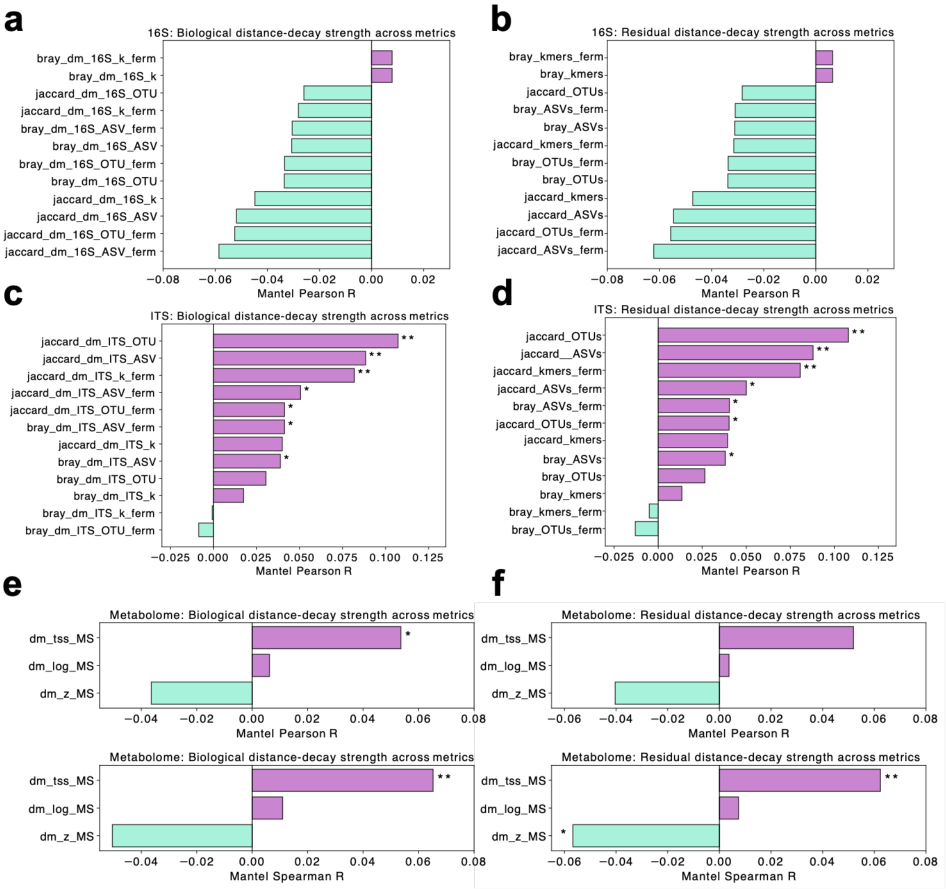


**Supplementary Figure 17. Geographic distance-decay relationships of sourdough microbiomes and metabolomes.** **a-d**, Relationships between geographic distance and bacterial **(a,b)** or fungal **(c,d)** community dissimilarity, assessed using Bray-Curtis and Jaccard distances across amplicon sequence variant (ASV), operational taxonomic unit (OTU), and k-mer resolutions, including all taxa or only dominant fermentative taxa (ferm.). Results are shown before **(a,c)** and after **(b,d)** adjustment for potential confounders (variables: Flour Type (Grain), Flour Milling Grade, Flour Organic, Feeding Storage Location, Dough Source, Sample Source, Dough Storage Container, Storage After Feeding, Dough Storage Cover, Yeast Usage Prior, Dough Yield, Percentage Dough per Backslopping, Dough Age (Years), Storage Temperature (°C), Temperature During Feeding (°C), Fime Feeding/Fermentation (h)) through residualization. **e,f**, Pearson and Spearman Mantel correlations between geographic and metabolomic distance matrices across metabolomic preprocessing approaches (total-sum scaling (TSS), log transformation, and z-score standardization), before **(e)** and after **(f)** metadata adjustment through residualization. Significance is indicated by asterisks (*:$P < 0.05$, **:$P < 0.01$, ***:$P < 0.001$).

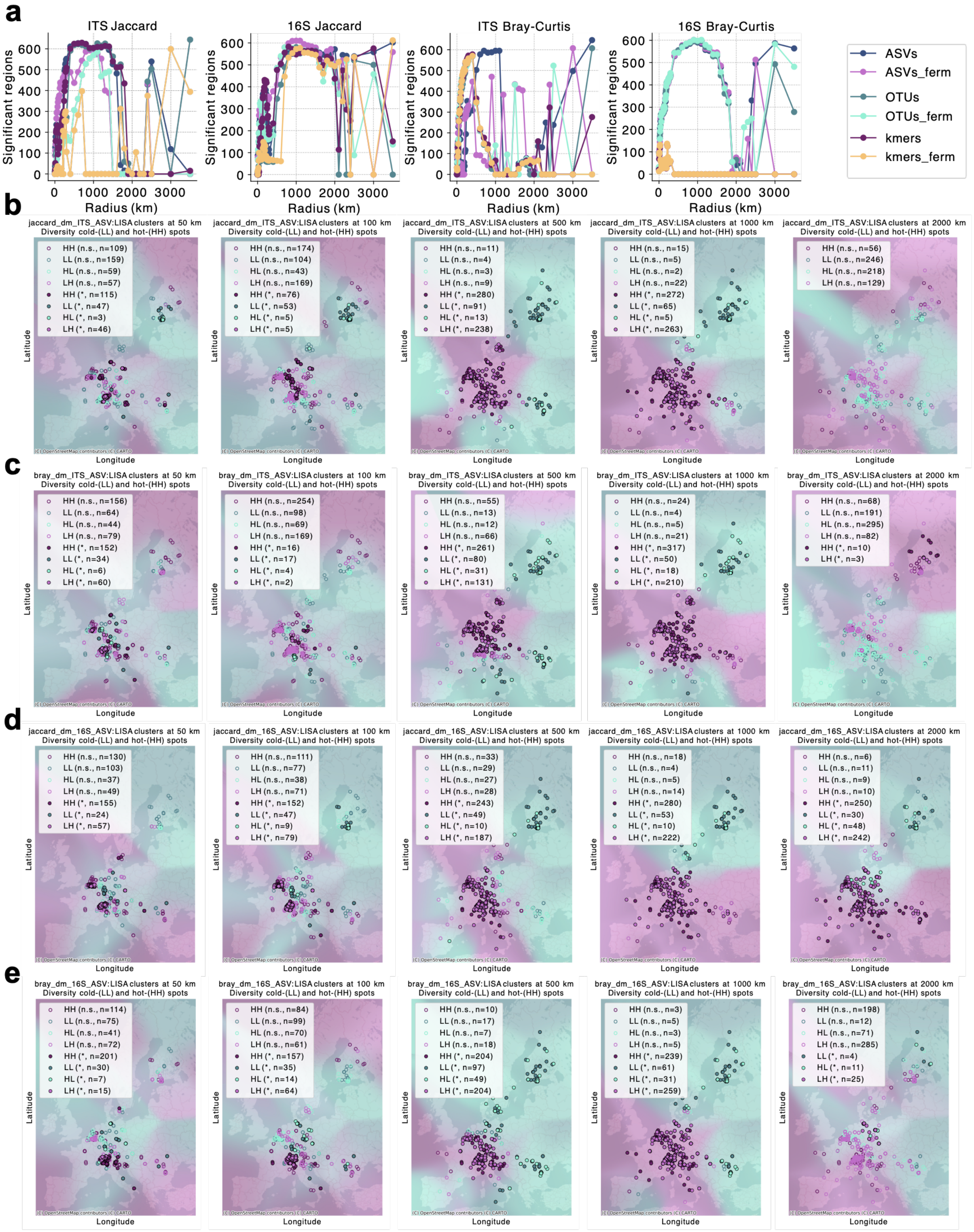


**Supplementary Figure 18. Local spatial autocorrelation reveals pan-European gradients in sourdough microbial beta diversity.** **a**, Number of significant local spatial autocorrelations (Local Moran’s I; BH-FDR-adjusted $P < 0.05$) across geographic neighborhood radii for bacterial (16S) and fungal (ITS) Bray-Curtis dissimilarities, evaluated at amplicon sequence variant (ASV), operational taxonomic unit (OTU), and k-mer resolutions, including all taxa or only dominant fermentative taxa (ferm.). **b-e**, Spatial patterns of local beta diversity, calculated as the mean pairwise dissimilarity between each sample and its geographic neighbors (at the given radius surrounding the sample). Local Moran’s I classified samples as high-high (HH; high local dissimilarity surrounded by high values), low-low (LL;

low surrounded by low), high-low (HL; high surrounded by low), or low-high (LH; low surrounded by high). Patterns are shown across increasing neighborhood radii (50, 100, 500, 1,000, and 2,000 km; left to right) for fungal Jaccard **(b)**, fungal Bray-Curtis **(c)**, bacterial Jaccard **(d)**, and bacterial Bray-Curtis **(e)** dissimilarities. Filled symbols indicate significant local associations (BH-FDR-adjusted $P < 0.05$), while hollow symbols indicate nonsignificant associations. Background gradients represent kernel-smoothed spatial distributions of the autocorrelation classes.

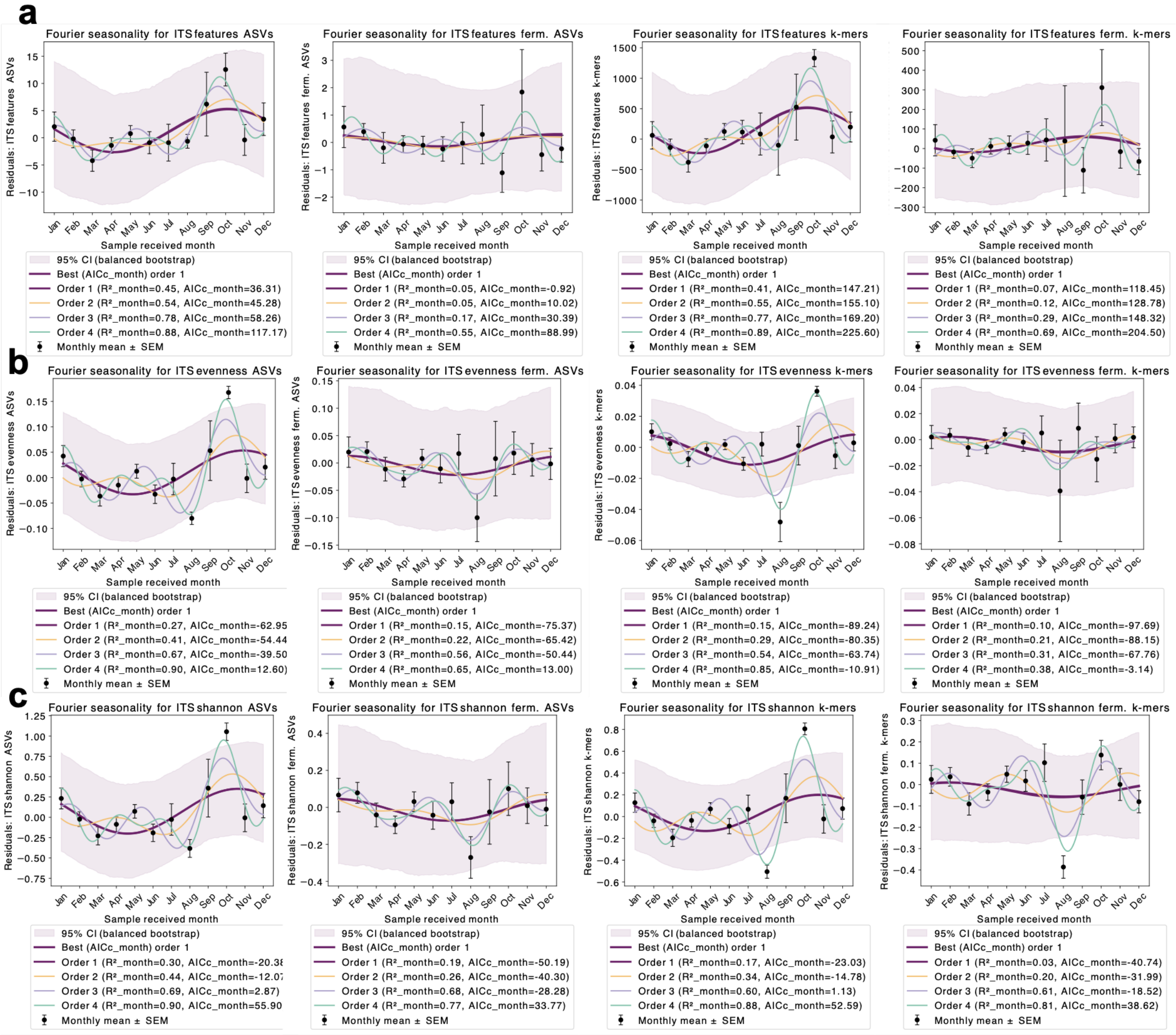



**Supplementary Figure 19. Harmonic models capture seasonal dynamics of fungal diversity in sourdough.** Fourier series models (orders 1-4) fitted to seasonal variation in fungal community diversity, including observed richness **(a)**, Pielou’s evenness **(b)**, and Shannon diversity **(c)**. Richness was evaluated using ITS amplicon sequence variant (ASV) and k-mer profiles, including all taxa or only dominant fermentative taxa (Saccharomycetales and Debaryomycetales). Best-fitting models were selected based on $R^2$ and month-corrected Akaike information criterion (AICc) and are shown with bootstrapped 95% confidence intervals. Model performance statistics ($R^2$_month and AICc_month) for all four harmonic orders are reported in the panel legends.

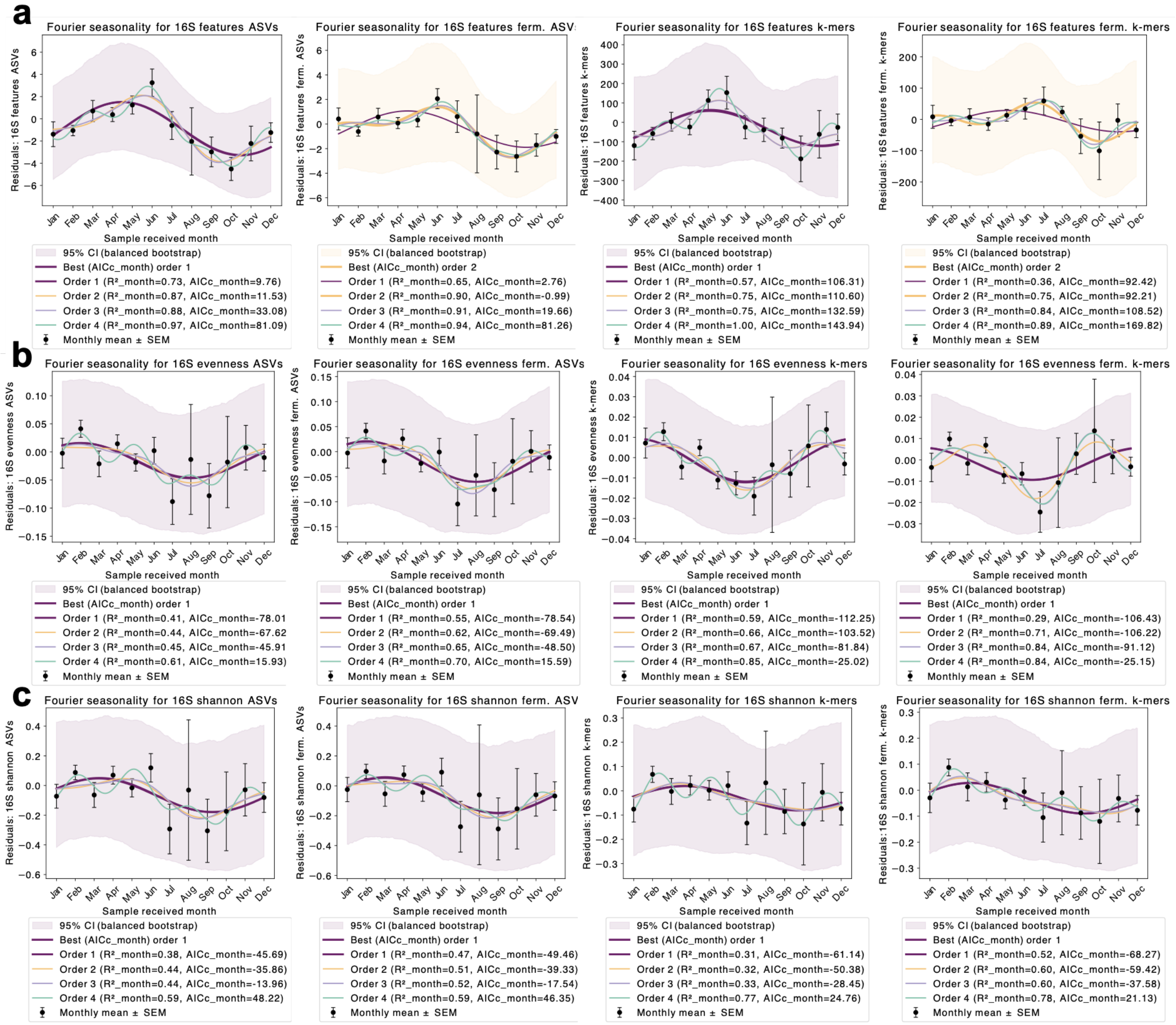


**Supplementary Figure 20. Harmonic models capture seasonal dynamics of bacterial diversity in sourdough.** Fourier series models (orders 1-4) fitted to seasonal variation in bacterial community diversity, including observed richness **(a)**, Pielou’s evenness **(b)**, and Shannon diversity **(c)**. Richness was evaluated using 16S rRNA gene amplicon sequence variant (ASV) and k-mer profiles, including all taxa or only dominant fermentative taxa (Lactobacillales and Acetobacterales). Best-fitting models were selected based on $R^2$ and corrected Akaike information criterion (AICc) and are shown with bootstrapped 95% confidence intervals. Model performance statistics ($R^2$_month and AICc_month) for all four harmonic orders are reported in the panel legends.

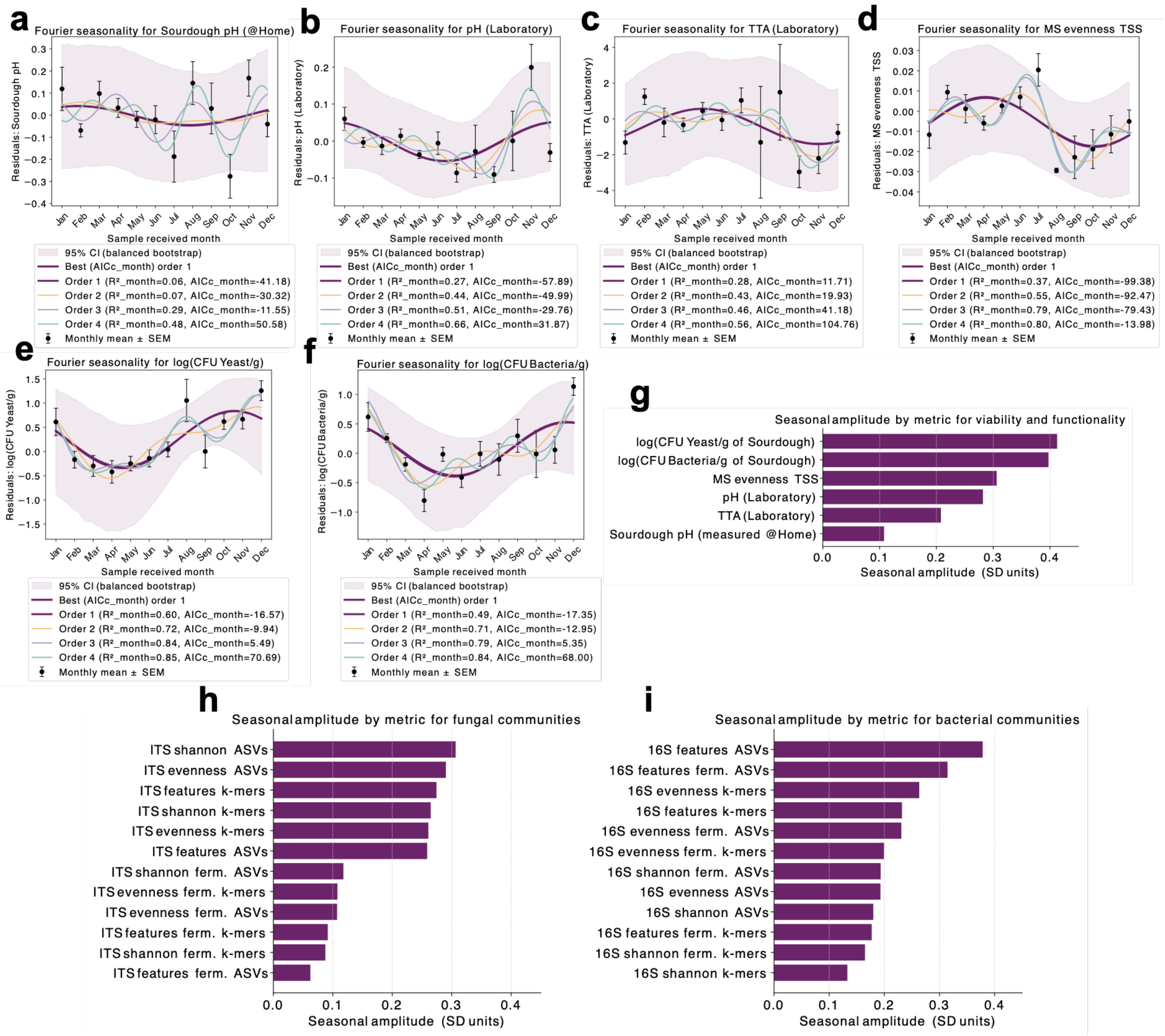


**Supplementary Figure 21. Seasonal dynamics of sourdough physicochemical properties, microbial culturability, and metabolomic profiles. a-f**, Fourier series models (orders 1-4) fitted to seasonal variation in citizen-reported pH **(a)**, laboratory-measured pH **(b)**, total titratable acidity (TTA; **c**), metabolomic evenness based on total-sum-scaled (TSS) LC-MS/MS features **(d)**, culturable yeast counts ($\log_{10}$ CFU on YPG agar; **e**), and culturable lactic acid bacterial counts ($\log_{10}$ CFU on MRS agar; **f**). Best-fitting models were selected based on $R^2$ and corrected Akaike information criterion (AICc) and are shown with bootstrapped 95% confidence intervals. Model performance statistics ($R^2$_month and AICc_month) for all four harmonic orders are reported in the panel legends. **g-i**, Seasonal amplitude rankings, calculated as the peak-to-trough difference of fitted seasonal curves (in standard deviation units), for phenotypic traits **(g)**, fungal diversity metrics **(h)**, and bacterial diversity metrics **(i)**.

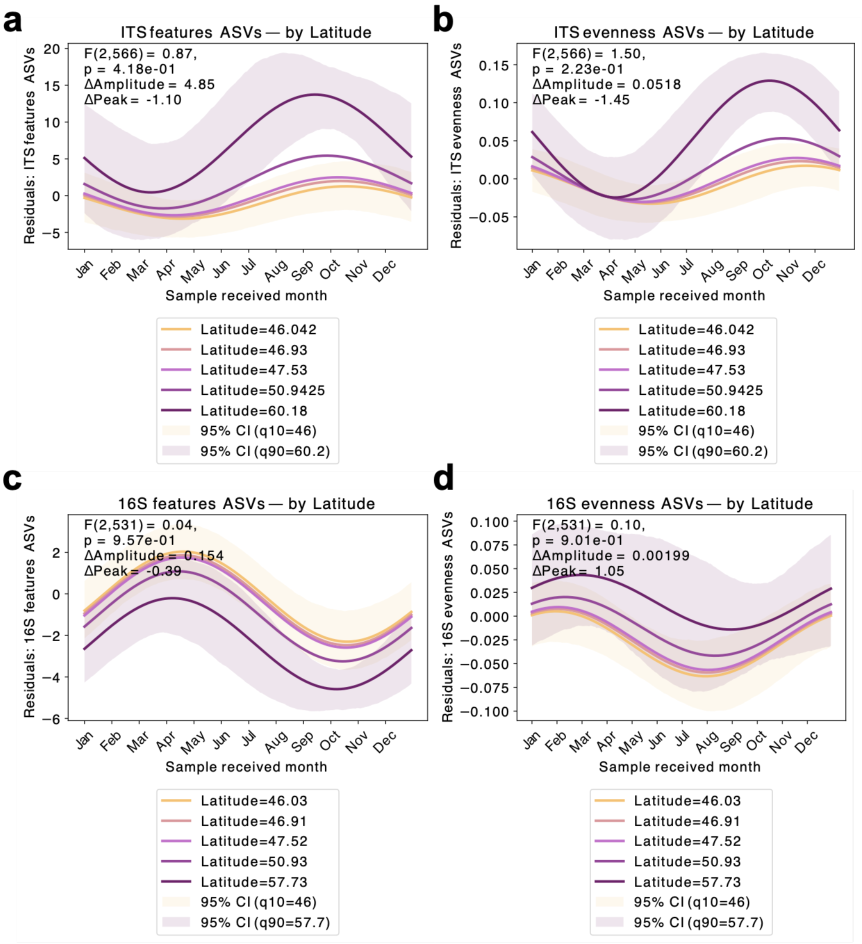



**Supplementary Figure 22. Spline models reveal latitude-dependent seasonal patterns in sourdough microbial diversity. a-d**, Spline fits illustrating seasonal variation in fungal **(a,b)** and bacterial **(c,d)** alpha diversity, including observed richness **(a,c)** and evenness **(b,d)**. Samples were stratified into five latitude bins, with boundaries indicated in the panel legends. Shaded areas show 95% confidence intervals for the lowest (≤46.03°) and highest (≥57.73°) latitude bins only.

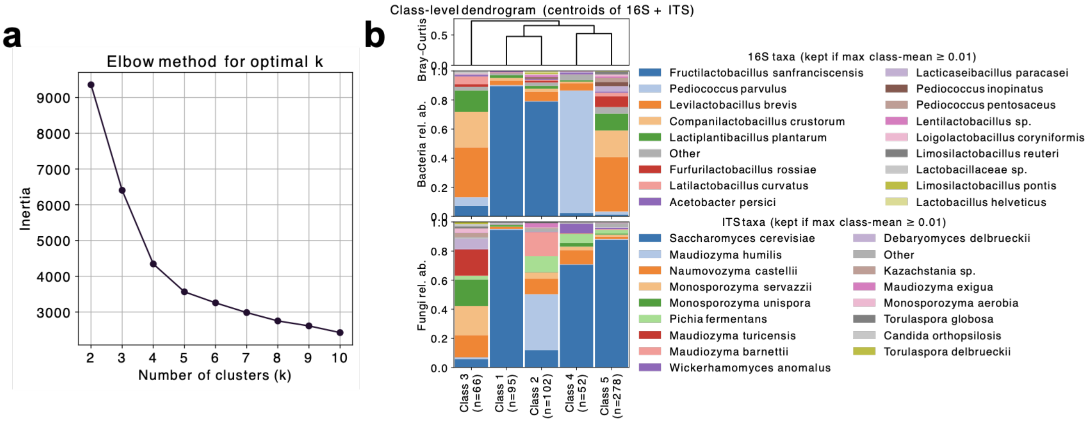



**Supplementary Figure 23. Identification of five recurring sourdough community classes. a**, K-means clustering inertia (k = 2-10) calculated from Bray-Curtis dissimilarity profiles of combined bacterial (16S) and fungal (ITS) communities restricted to dominant fermentative taxa (Lactobacillales, Acetobacterales, Saccharomycetales and Debaryomycetales). The elbow at k = 5 supports the selection of five community classes. **b**,

Mean bacterial and fungal relative abundance profiles for each community class, with sample sizes (n) indicated.

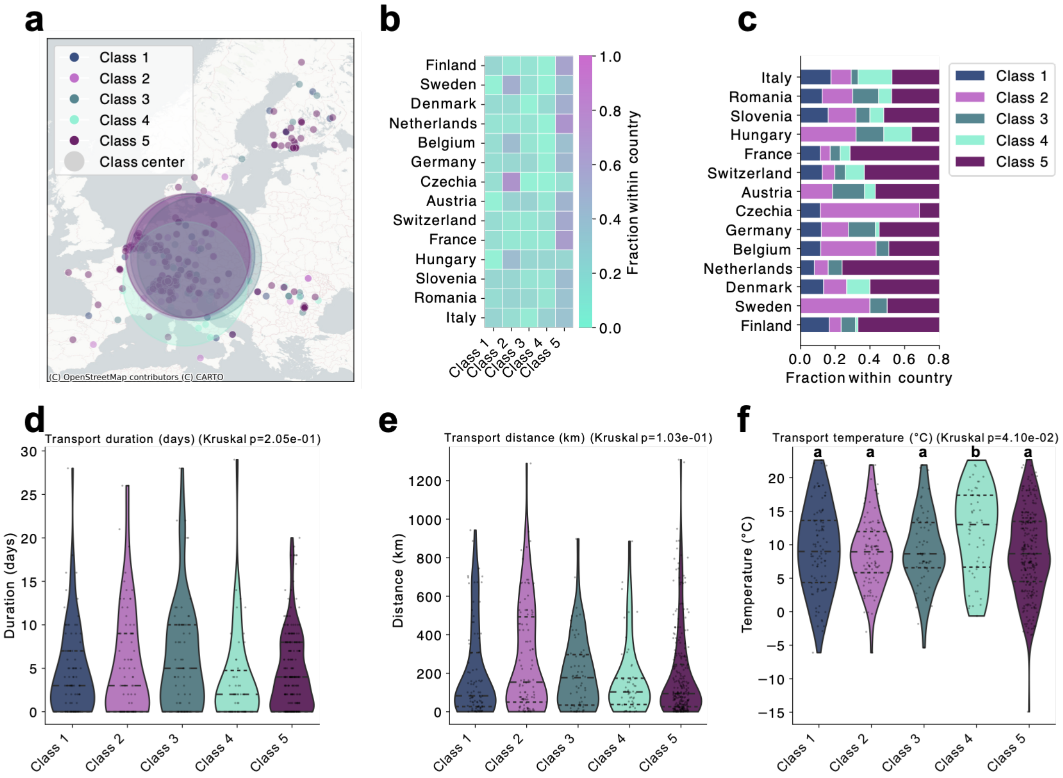



**Supplementary Figure 24. Geographic distribution of sourdough community classes and associations with shipping conditions.** **a**, Geographic distribution of community classes across Europe, with shaded ellipses indicating 95% confidence regions around class centroids. **b**, Heatmap of community-class frequencies across countries. **c**, Relative proportions of community classes within each country. **d-f**, Associations between community-class membership and shipping duration **(d)**, shipping distance **(e)**, and mean outdoor temperature during shipment **(f)**. Overall differences among classes were assessed using Kruskal-Wallis tests, with BH-FDR-adjusted P values reported. Pairwise differences in shipping temperature **(f)** were assessed using Mann-Whitney U tests with BH-FDR correction. Compact letter displays indicate significance groups, with classes sharing a letter not differing significantly.

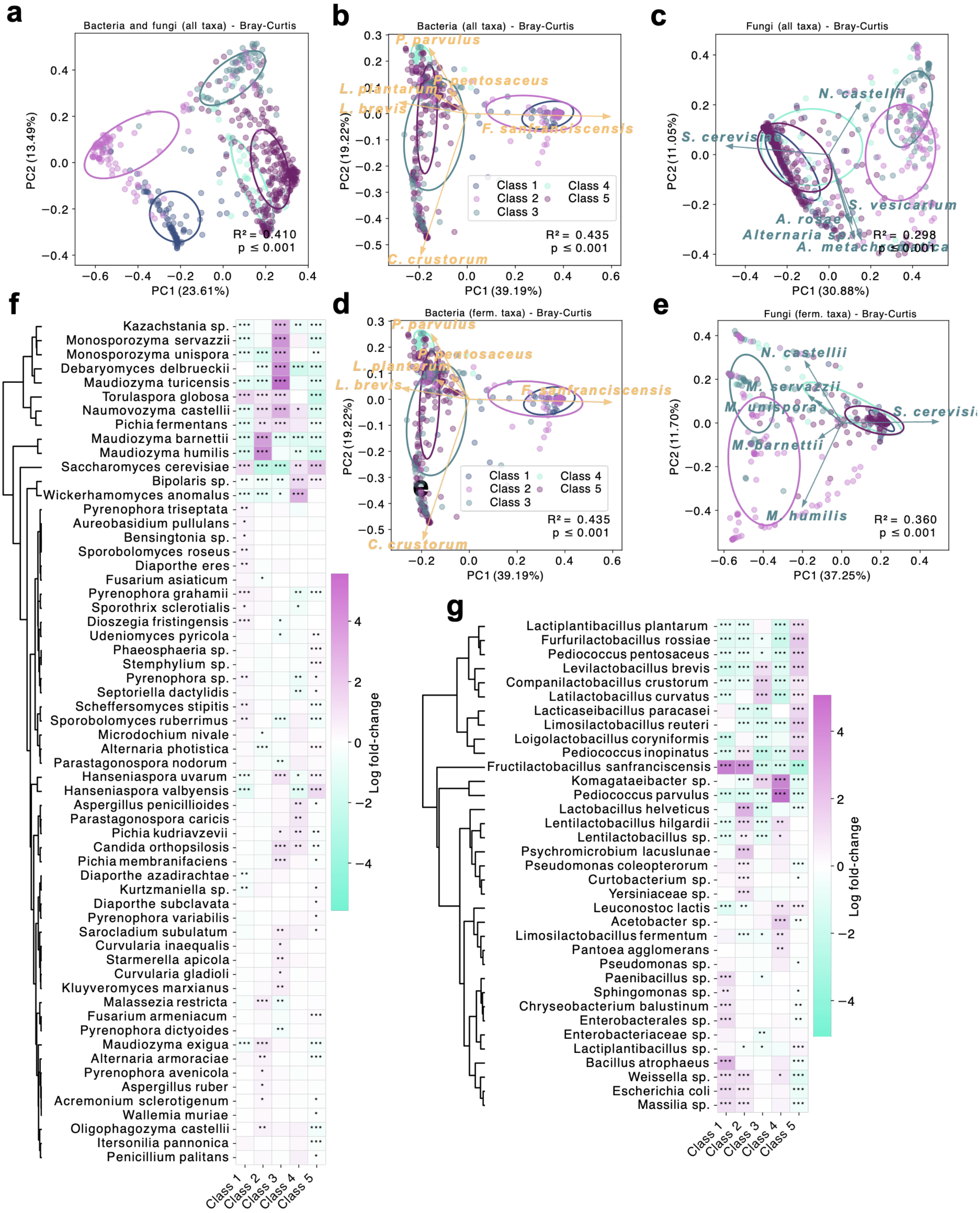



**Supplementary Figure 25. Sourdough community classes exhibit distinct bacterial and fungal signatures. a-e**, Principal coordinates analysis (PCoA) of Bray-Curtis dissimilarities based on combined bacterial-fungal profiles **(a)**, bacterial profiles **(b,d)**, and fungal profiles **(c,e)**, including all taxa **(a-c)** or only dominant fermentative taxa (**d,e**; Lactobacillales, Acetobacterales, Saccharomycetales, and Debaryomycetales). Ellipses indicate 95% confidence regions for each community class. PERMANOVA $R^2$ values indicate the proportion of community variation explained by class membership. Taxon vectors (**b-e**) highlight the six taxa most strongly correlated with the first two ordination axes, with arrow lengths proportional to correlation strength. **f,g**, Differential abundance analysis (ANCOM-BC2) identifying class-enriched fungal **(f)** and bacterial **(g)** species across all taxa. Significance was assessed using BH-FDR-adjusted P values (* < 0.05, ** < 0.01, *** < 0.001).

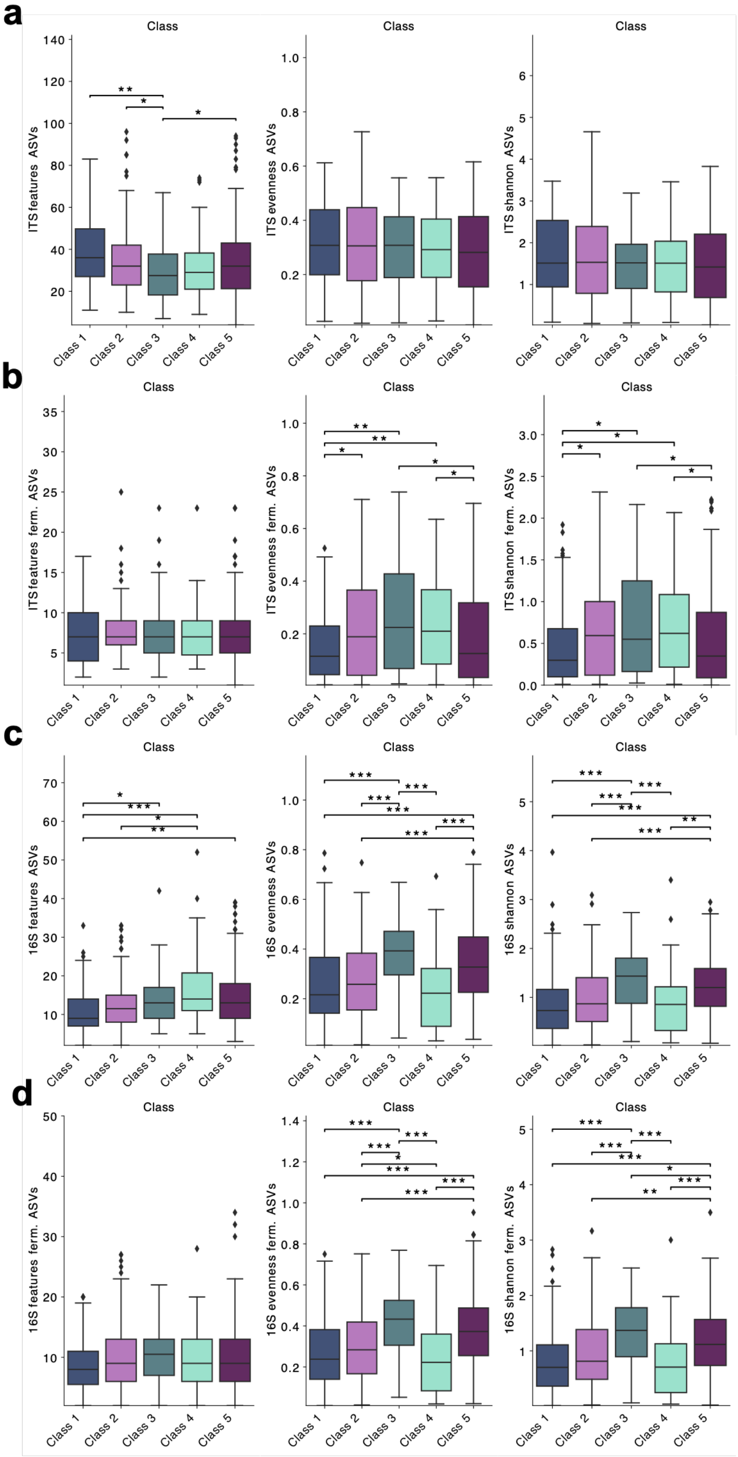


**Supplementary Figure 26. Alpha diversity differs across sourdough community classes.** Richness (observed features), evenness, and Shannon diversity across community classes for fungal ITS profiles including all amplicon sequence variants (ASVs; **a**) or only dominant fermentative taxa (**b**; Saccharomycetales and Debaryomycetales), and bacterial 16S profiles including all ASVs **(c)** or only dominant fermentative taxa (**d**; Lactobacillales and Acetobacterales). Pairwise differences between classes were assessed using Mann-Whitney

U tests with BH-FDR rate correction. Significance is indicated by asterisks (* < 0.05, ** < 0.01, *** < 0.001).

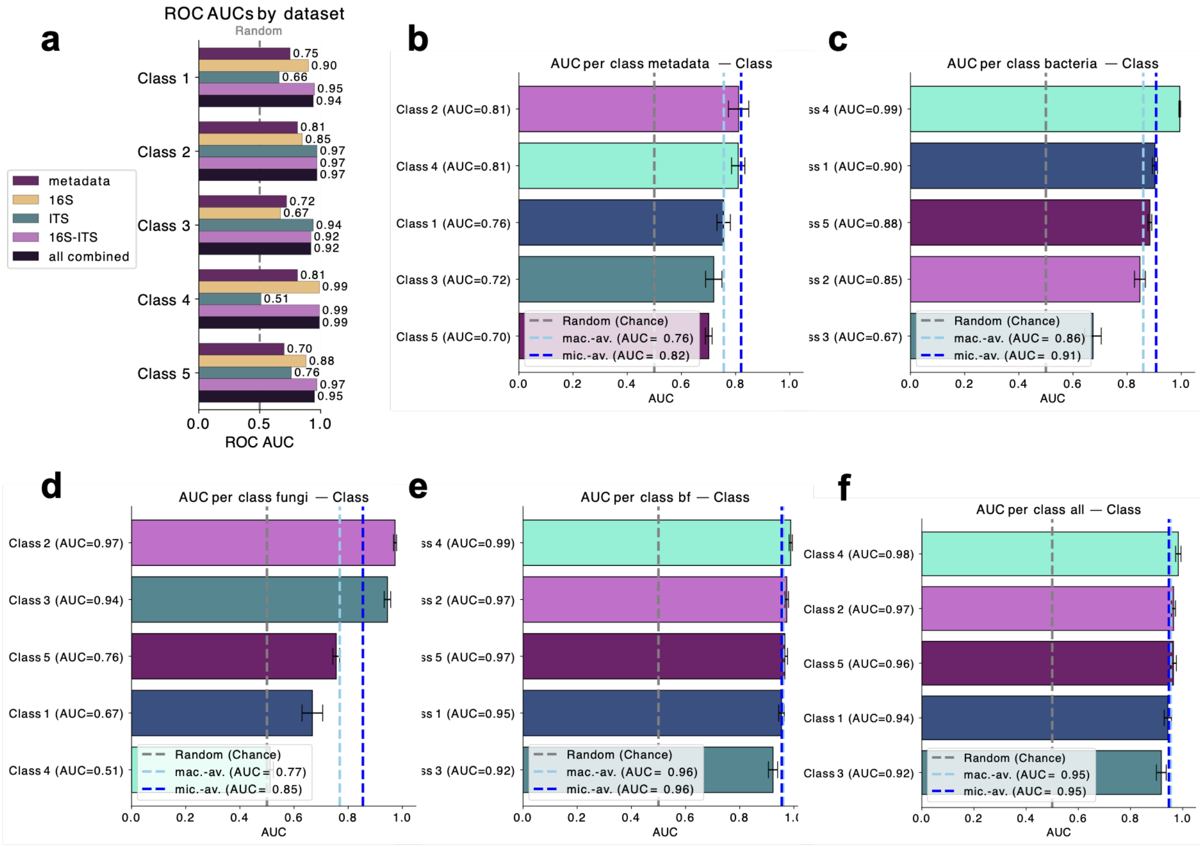


**Supplementary Figure 27. Predictive performance of metadata and microbioty layers for sourdough community classification.** **a**, Macro-averaged area under the receiver operating characteristic curve (ROC AUC) for random forest models predicting sourdough community classes across data layers, evaluated using out-of-fold predictions from nested cross-validation. **b-f**, Class-specific ROC AUC values for models trained on metadata **(b)**, centered log-ratio (CLR)-transformed bacterial 16S rRNA gene V4 profiles **(c)**, CLR-transformed fungal ITS profiles **(d)**, combined bacterial and fungal profiles **(e)**, and integrated metadata and microbial profiles **(f)**. All microbial models include all detected taxa.

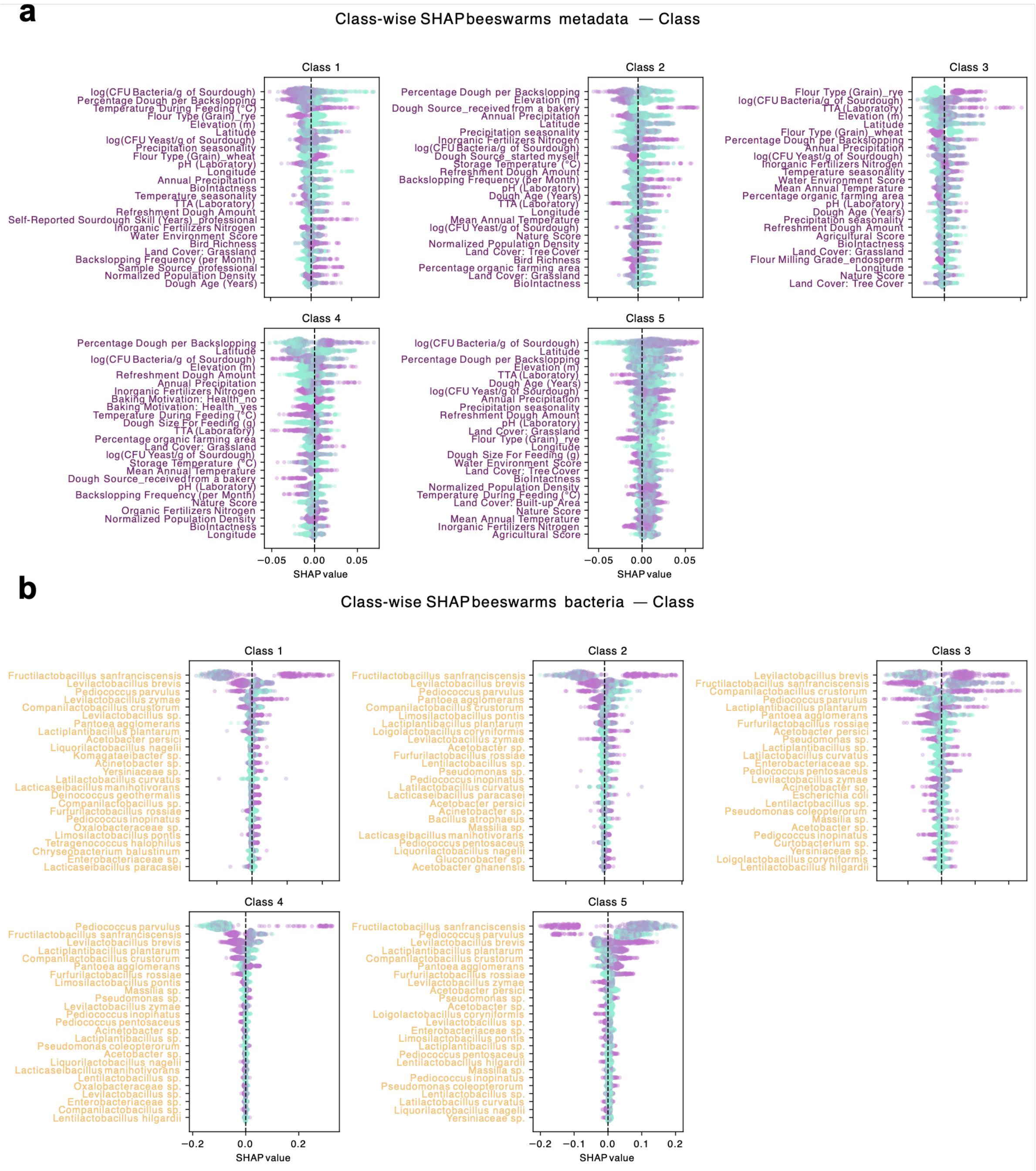


**Supplementary Figure 28. Feature contributions to sourdough community class predictions.** Top 25 features ranked by SHapley Additive exPlanations (SHAP) importance for each community class, ordered by decreasing importance (top to bottom). **a**, Metadata features. **b**, Bacterial features (16S, all taxa).

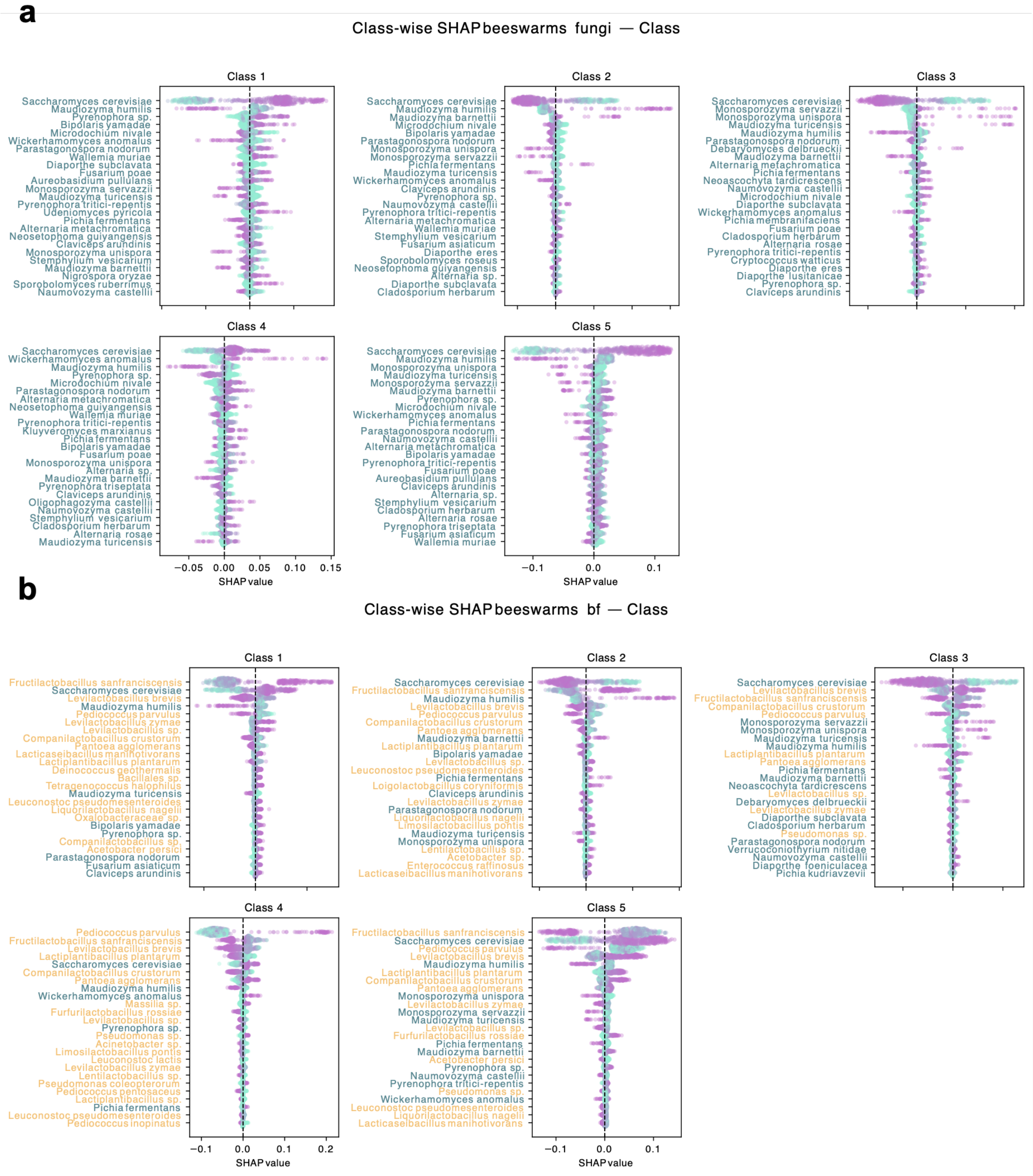


**Supplementary Figure 29. Fungal and combined microbial feature contributions to sourdough community class predictions.** Top 25 features ranked by SHapley Additive exPlanations (SHAP) importance for each community class, ordered by decreasing importance (top to bottom). **a**, Fungal features (ITS, all taxa). **b**, Combined bacterial and fungal features (16S and ITS, all taxa).

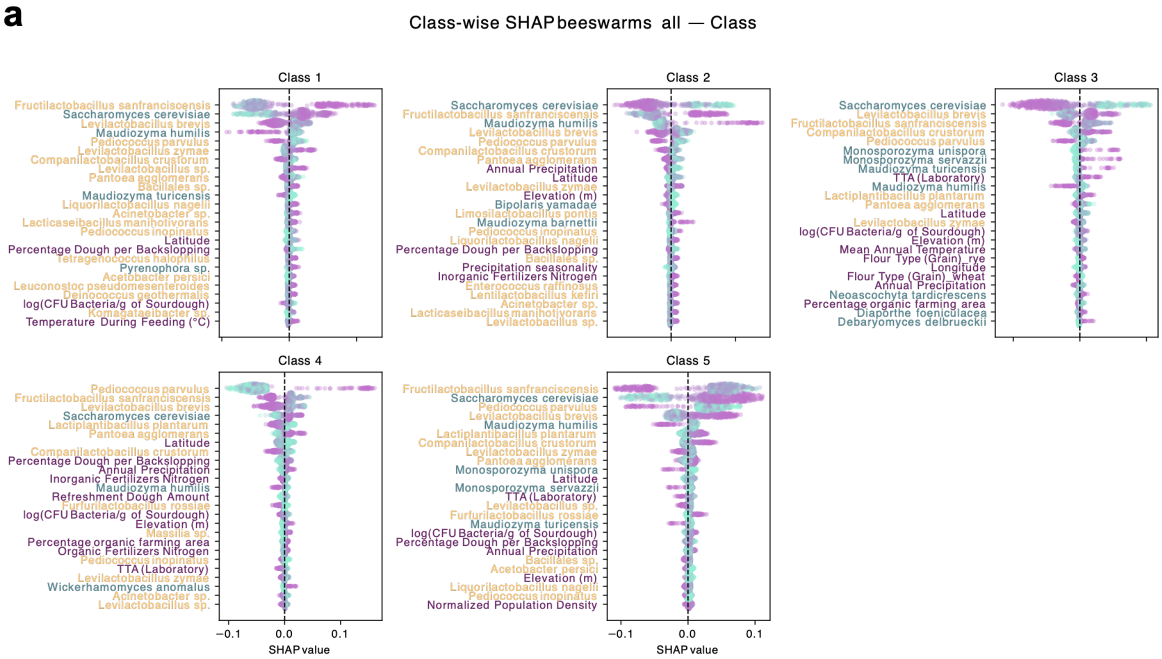


**Supplementary Figure 30. Integrated feature contributions to sourdough community class predictions.** Top 25 features ranked by SHapley Additive exPlanations (SHAP) importance for each community class, ordered by decreasing importance (top to bottom). The integrated feature space combines bacterial (16S; all taxa), fungal (ITS; all taxa), and metadata features.

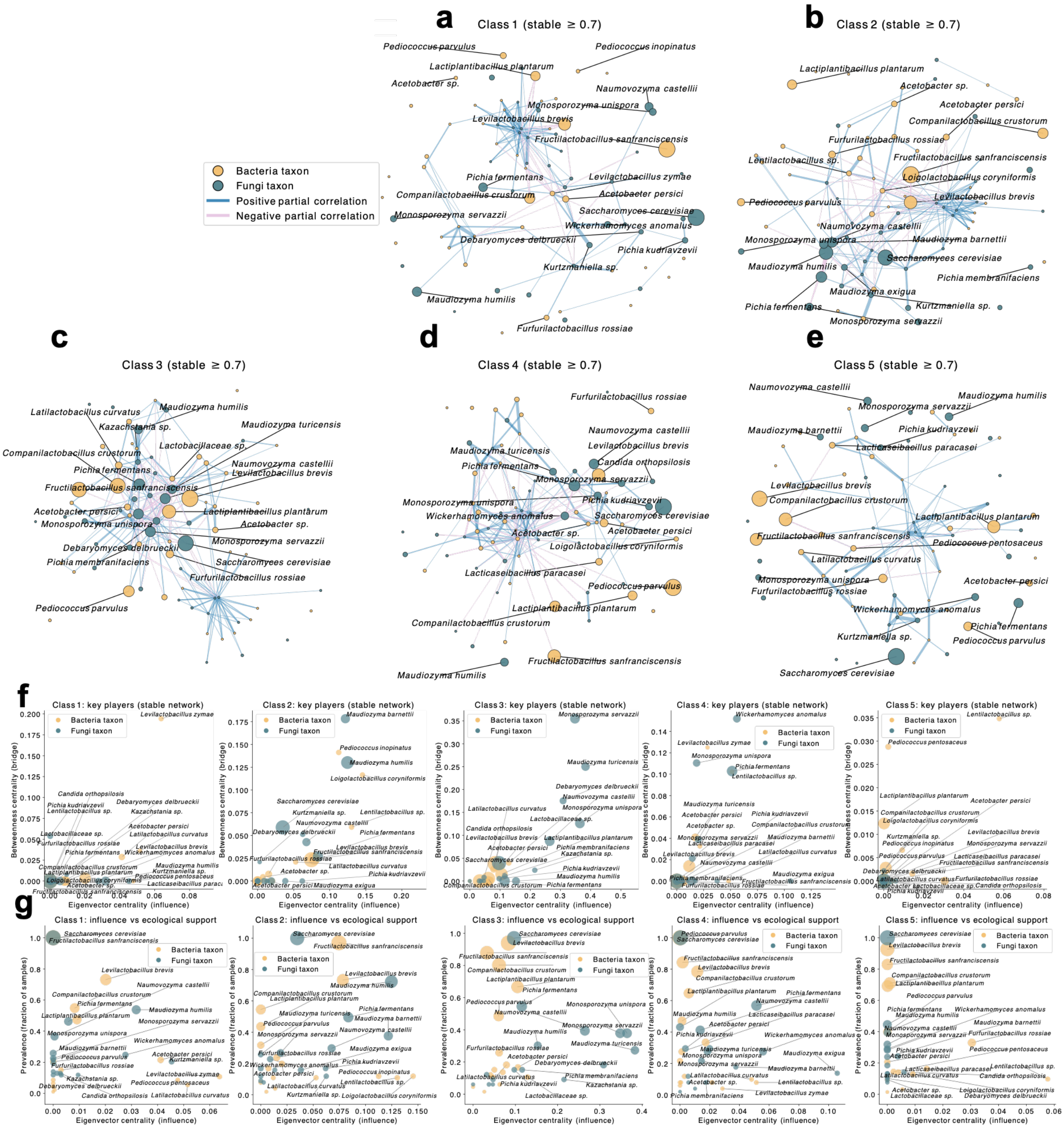


**Supplementary Figure 31. Cross-kingdom association networks reveal class-specific organization of dominant fermentative taxa. a-e**, Sparse conditional association networks for each sourdough community class, inferred using graphical lasso on CLR-transformed abundances of dominant fermentative taxa (Lactobacillales, Acetobacterales, Saccharomycetales, and Debaryomycetales; prevalence ≥1%). Edges represent non-zero partial correlations, while node size reflects weighted prevalence-abundance importance (core score; Eq. 8). **f**, Identification of central taxa within each community class based on eigenvector centrality (x-axis) and betweenness centrality (y-axis). **g**, Relationship between eigenvector centrality (x-axis) and prevalence (y-axis), distinguishing prevalent and rare taxa. Node size reflects core score (Eq. 8).

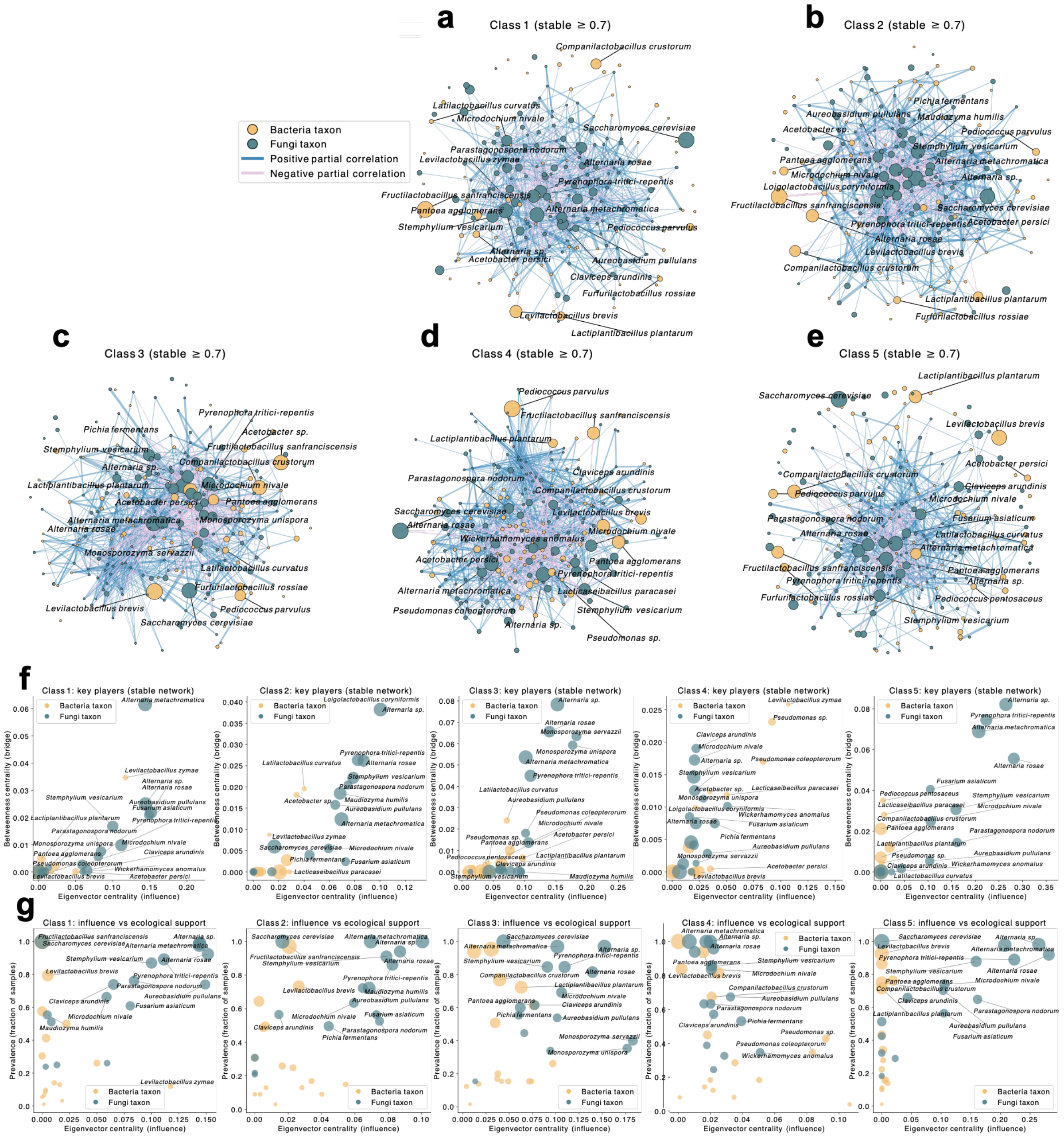


**Supplementary Figure 32. Cross-kingdom association networks reveal class-specific organization of all identified taxa. a-e**, Sparse conditional association networks for each sourdough community class, inferred using graphical lasso on CLR-transformed abundances of all identified taxa (prevalence ≥1%). Edges represent non-zero partial correlations, and node size reflects weighted prevalence-abundance importance (core score; Eq. 8). **f**, Identification of central taxa within each community class based on eigenvector centrality (x-axis) and betweenness centrality (y-axis). **g**, Relationship between eigenvector centrality (x-axis) and prevalence (y-axis), distinguishing prevalent and rare taxa. Node size reflects core score (Eq. 8).

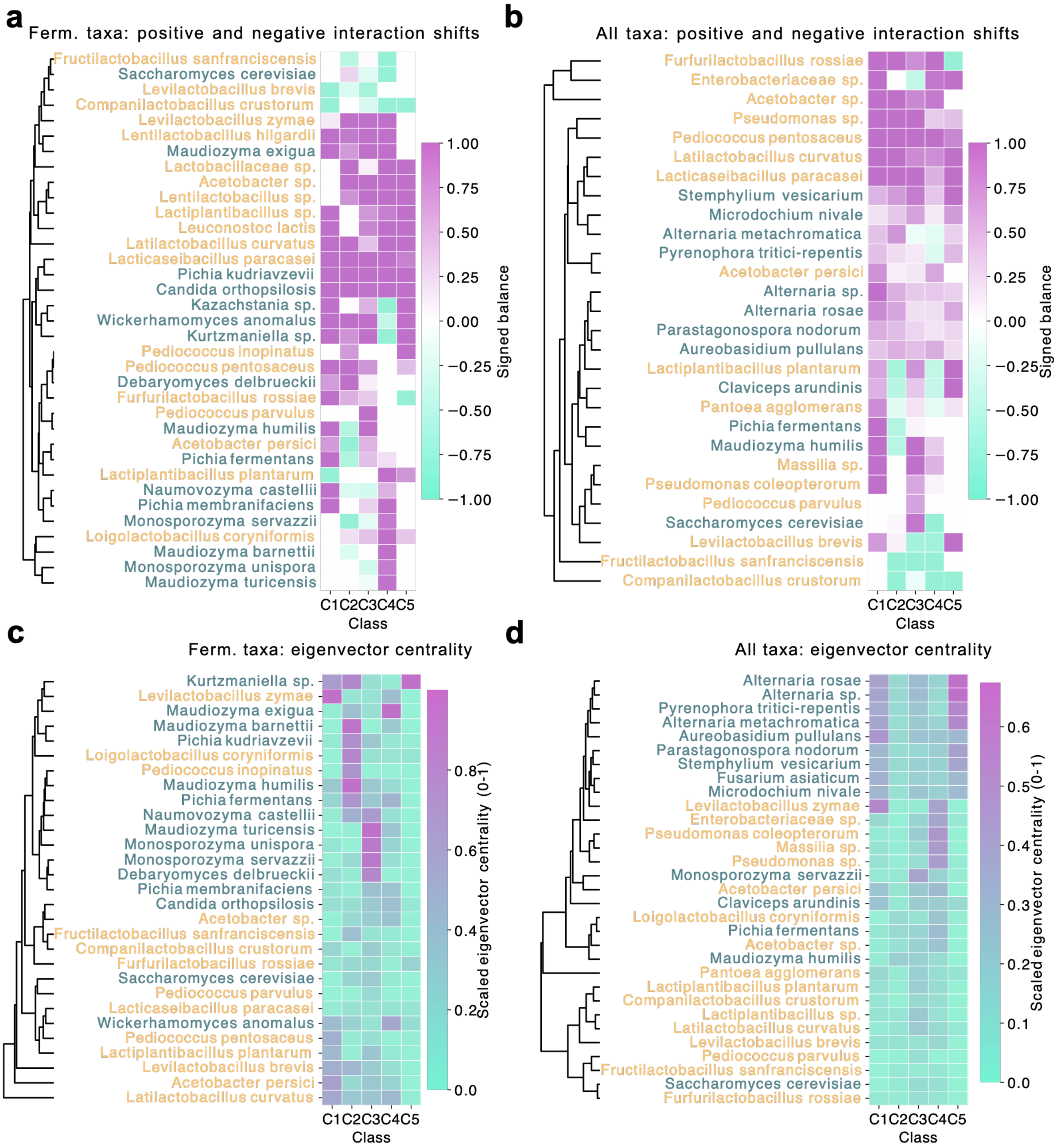


**Supplementary Figure 33. Species-level association balance and network centrality across sourdough community classes. a,b**, Class-specific association balance inferred from graphical lasso networks based on dominant fermentative taxa **(a)** or all identified taxa **(b)**. For each species, association balance was calculated as the difference between positive and negative edge weights, normalized by total association strength (sum of absolute edge weights), to characterize shifts between predominantly positive and negative associations across classes. Species are hierarchically clustered, and the 35 taxa with the highest core scores are shown. **c,d**, Eigenvector centrality of taxa within class-specific networks based on dominant fermentative taxa **(c)** or all identified taxa **(d)**. Centrality values are scaled within each class to compare relative node importance, and taxa are selected based on their maximum eigenvector centrality across classes.

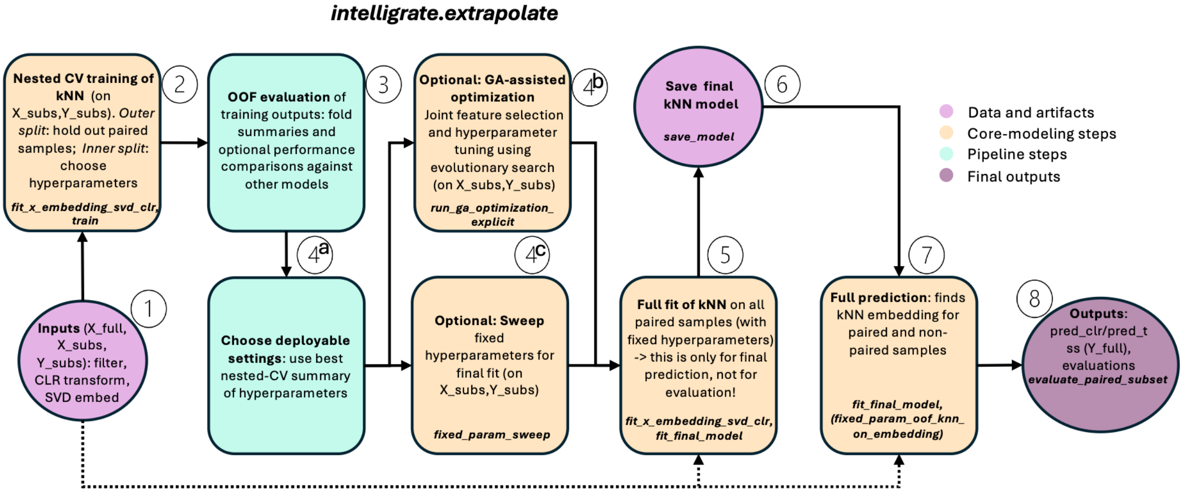


**Supplementary Figure 34. Overview of the intelligrate.extrapolate workflow for cross-layer functional inference.** Schematic of the major modelling steps and corresponding functions implemented in intelligrate.extrapolate to infer one omics layer from another. Following preprocessing and feature-space preparation of paired data (1), a k-nearest-neighbour (kNN) model is trained using nested cross-validation (CV; 2), with inner folds optimizing hyperparameters and outer folds generating out-of-fold (OOF) predictions for unbiased performance evaluation (3). Model configuration can be further optimized through optional fixed-parameter sweeps or genetic algorithm (GA)-assisted joint feature selection and hyperparameter tuning (4). The selected feature set and hyperparameters are used to train a final model on all available paired samples (5), which is saved (6) and deployed to predict the target omics layer across the complete dataset (7), including previously unpaired samples (8).

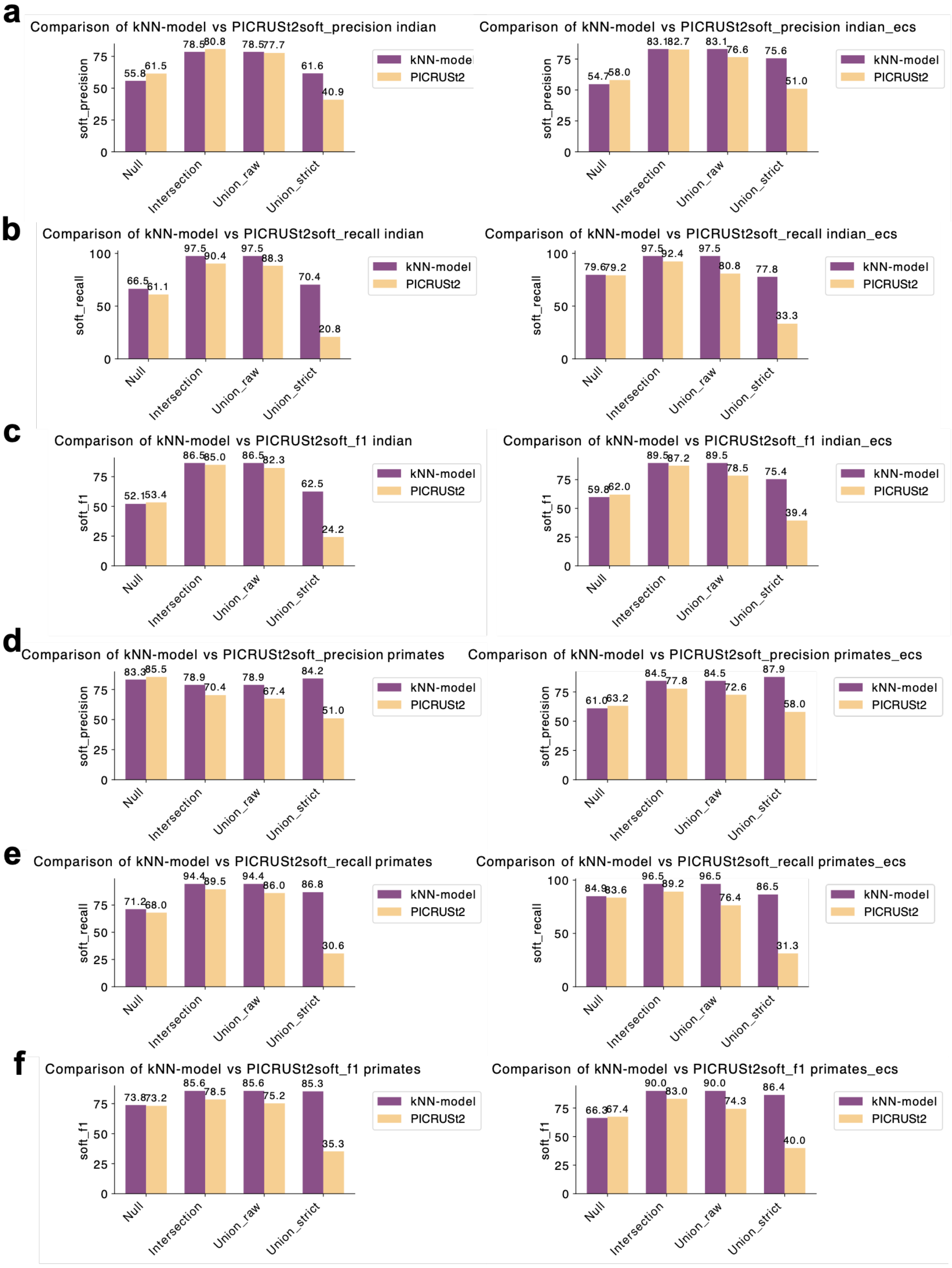


**Supplementary Figure 35. Prediction accuracy of intelligrate.extrapolate across independent validation datasets.** Precision **(a,d)**, recall **(b,e)**, and F1 score **(c,f)** of KEGG Ortholog (KO; left panels) and Enzyme Commission (EC; right panels) predictions for the Indian **(a-c)** and primate **(d-f)** gut microbiome datasets, evaluated against shotgun-derived reference profiles. Performance is compared across four evaluation schemes: null model (mean reference profile), intersection (shared features only), raw union (all predicted and reference features), and strict union (thresholded feature sets).

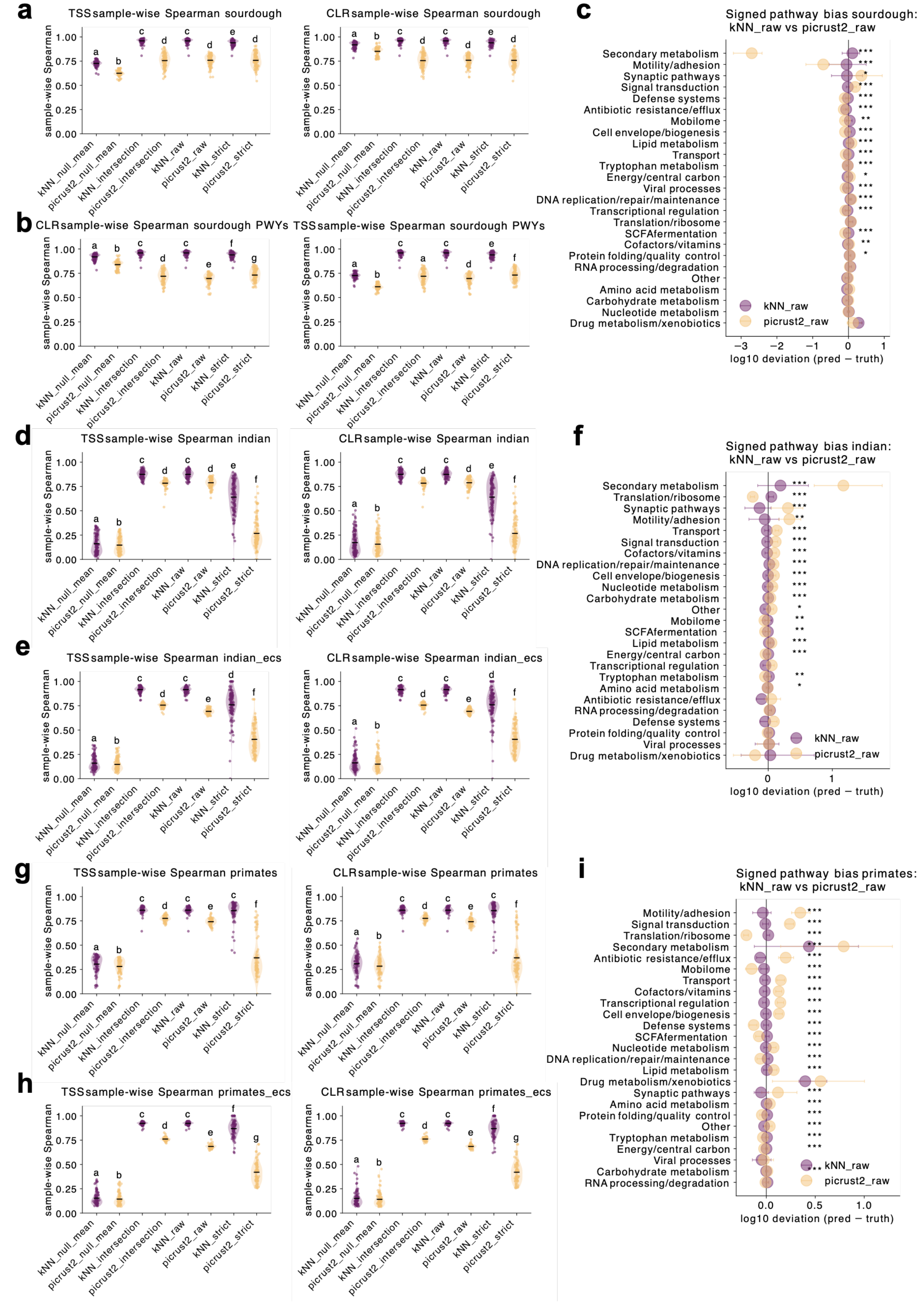


**Supplementary Figure 36. Generalizability and sample-level prediction accuracy of intelligrate.extrapolate.** **a-c**, Performance on the sourdough dataset. Sample-level correlations between predicted and shotgun-derived functional profiles for KEGG Orthologs

(KOs; **a**) and pathways **(b)**, using total-sum-scaled (TSS) and centered log-ratio (CLR)-transformed bacterial 16S features. Predictions from intelligrate.extrapolate (kNN) are compared with PICRUSt2. Compact letter displays indicate pairwise Mann-Whitney U tests with BH-FDR correction; shared letters indicate no significant difference. Evaluation schemes include null means (mean reference profile), intersection (shared features), raw union (all predicted and reference features), and strict union (thresholded feature sets). **c**, KO prediction deviations (predicted minus observed abundance), aggregated by superpathway and shown on a $\log_{10}$ scale. Asterisks indicate significantly smaller absolute deviations for kNN than PICRUSt2 (paired Wilcoxon tests, BH-FDR-adjusted). **d-f**, Corresponding analyses for the Indian gut microbiome dataset, including KO **(d)** and Enzyme Commission (EC) number **(e)** correlations and prediction deviations **(f)**. **g-i**, Corresponding analyses for the primate gut microbiome dataset, including KO **(g)** and EC **(h)** correlations and prediction deviations **(i)**.

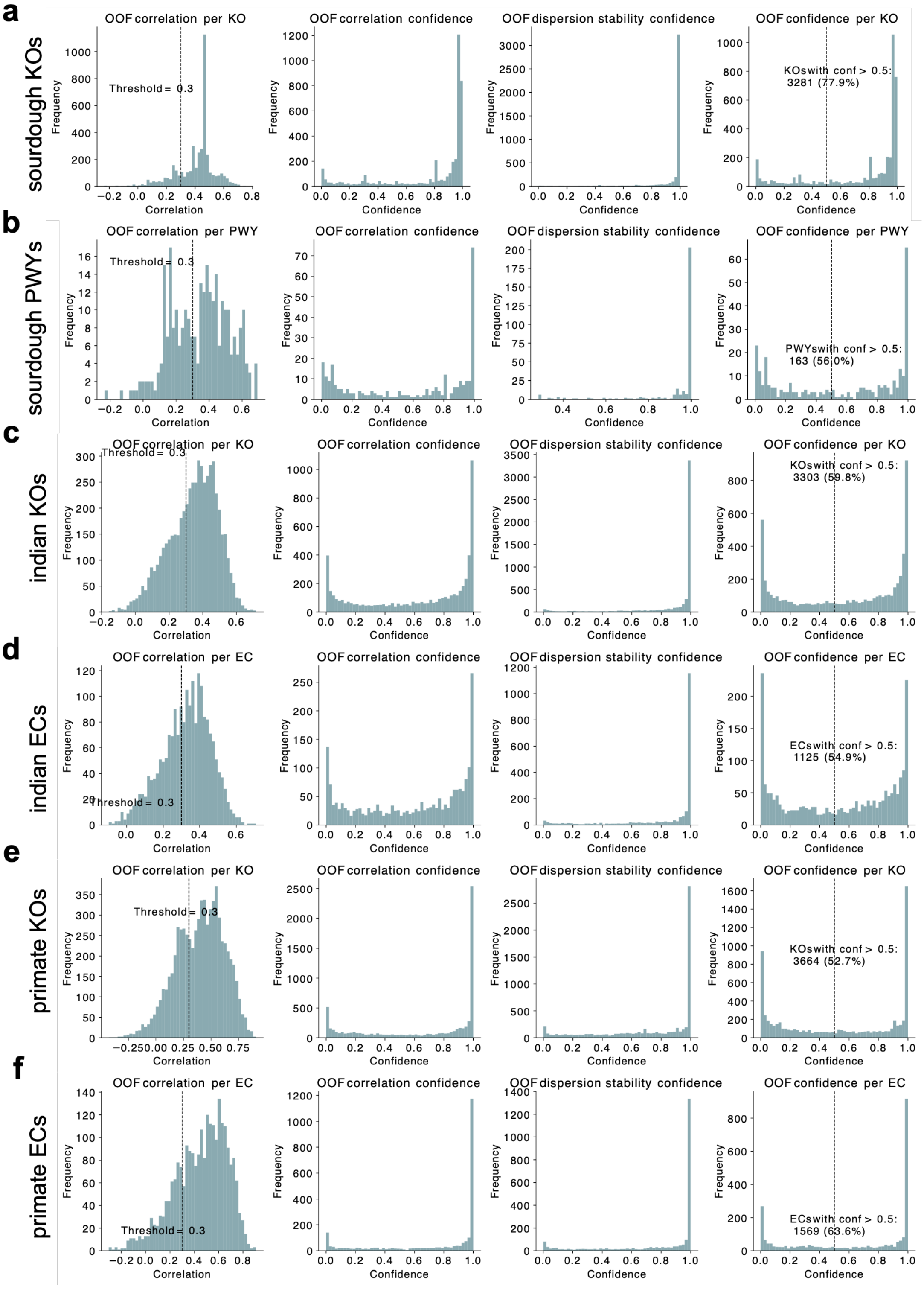



**Supplementary Figure 37. Feature-level predictability and confidence metrics for cross-layer functional inference.** Out-of-fold (OOF) prediction performance across functional features using intelligrate.extrapolate, including feature-wise correlations between predicted and observed abundances, confidence scores integrating correlation strength and dispersion, dispersion stability, and confidence scores filtered at a threshold of >0.5. **a,b**, Sourdough dataset: KEGG Orthologs (KOs; **a**) and pathways **(b)**. **c,d**, Indian gut microbiome dataset: KOs **(c)** and Enzyme Commission (EC) numbers **(d)**. **e,f**, Primate gut microbiome dataset: KOs **(e)** and EC numbers **(f)**.

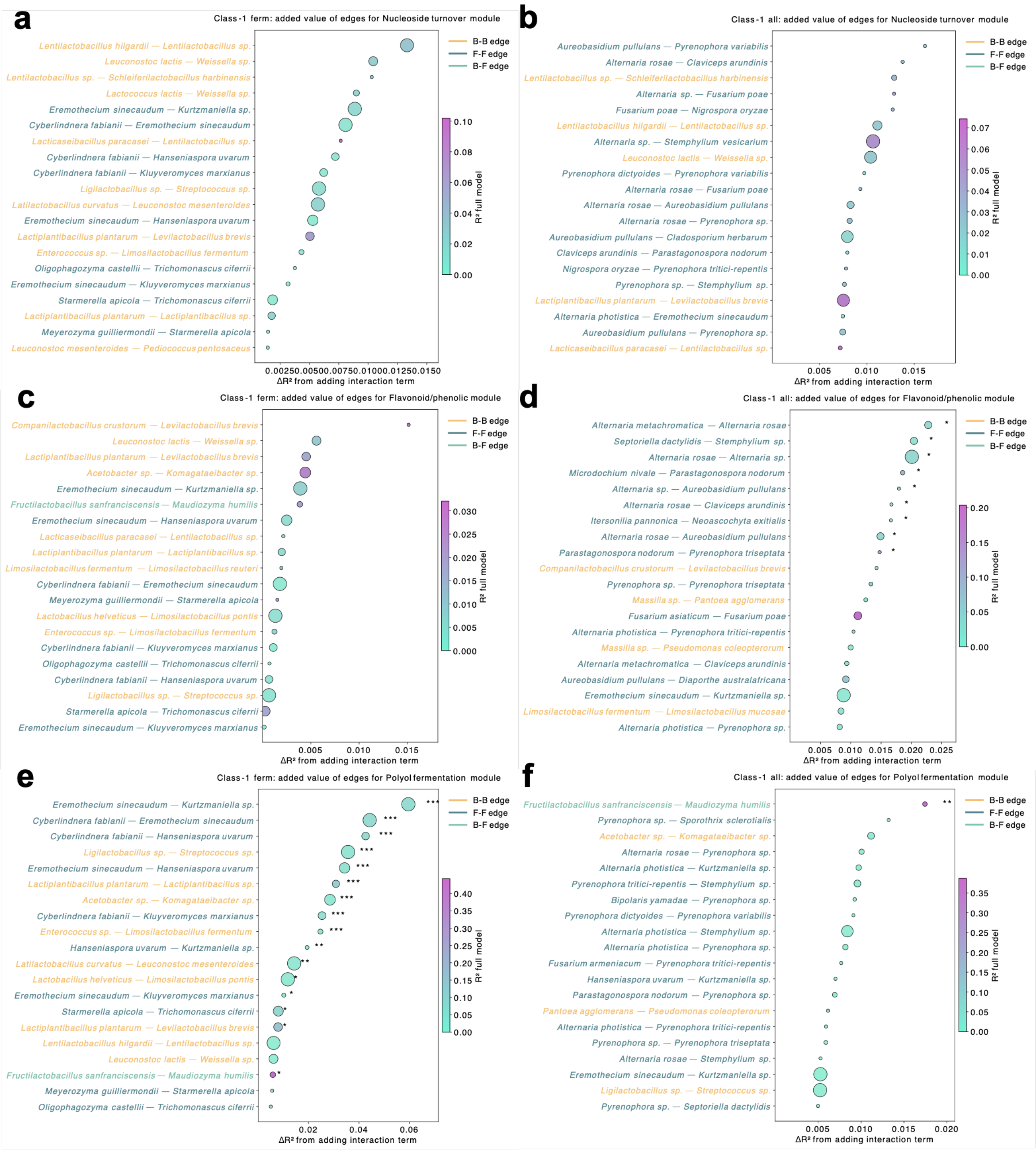


**Supplementary Figure 38. Microbial association patterns linked to nucleoside turnover, flavonoid/phenolic and polyol fermentation metabolome modules. a-f**, Contributions of microbial pairwise associations to variation in weighted gene co-expression network analysis (WGCNA) metabolome modules. Linear models incorporating two individual taxon effects were extended to include their pairwise association term and evaluated across all samples (class −1). The top 20 edge-level contributions are shown for the nucleoside turnover **(a,b)**, flavonoid/phenolic **(c,d)** and polyol fermentation **(e,f)** modules, using networks restricted to dominant fermentative taxa **(a,c,e)** or including all taxa **(b,d,f)**. Only edges positively associated with the respective metabolome module are displayed, with bubble size indicating association strength (between the two features of the edge). Asterisks indicate significant additional contributions of pairwise terms beyond individual taxon effects (BH-FDR-adjusted P values; * < 0.05, ** < 0.01, *** < 0.001).

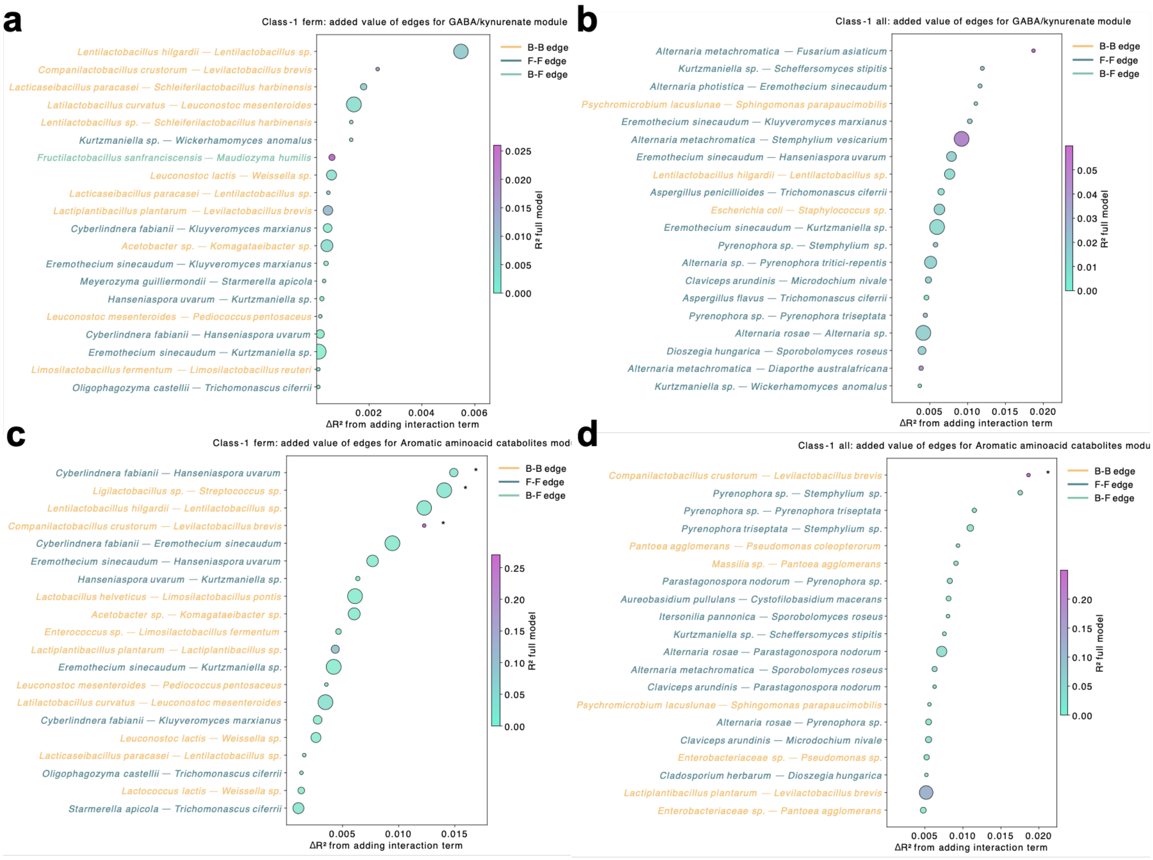


**Supplementary Figure 39. Microbial association patterns linked to GABA/kynurenate and aromatic amino acid catabolite metabolome modules. a-d**, Contributions of microbial pairwise associations to variation in weighted gene co-expression network analysis (WGCNA) metabolome modules. Linear models incorporating two individual taxon effects were extended to include their pairwise association term and evaluated across all samples (class −1). The top 20 edge-level contributions are shown for the GABA/kynurenate **(a,b)** and aromatic amino acid catabolite **(c,d)** modules, using networks restricted to dominant fermentative taxa **(a,c)** or including all taxa **(b,d)**. Only edges positively associated with the respective metabolome module are displayed, with bubble size indicating association strength (between the two features of the edge). Asterisks indicate significant additional contributions of pairwise terms beyond individual taxon effects (BH-FDR-adjusted P values; * < 0.05, ** < 0.01, *** < 0.001).

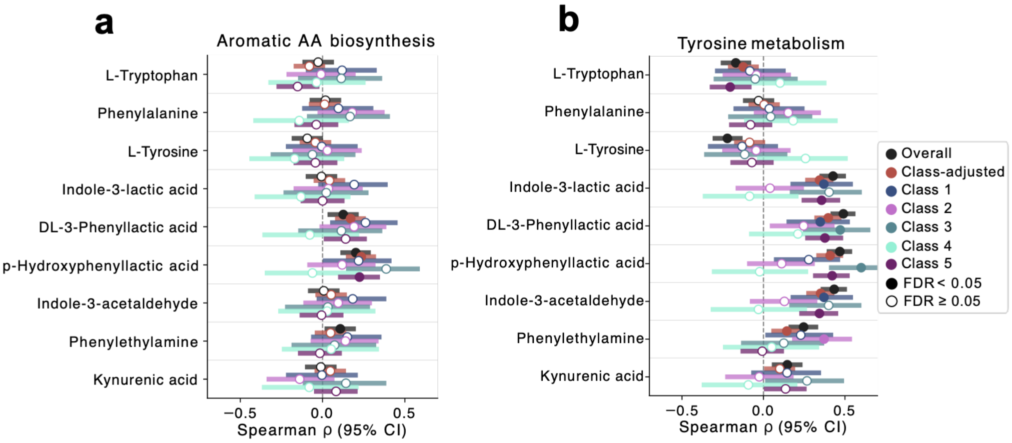

**Supplementary Figure 40. Associations between aromatic amino acid pathways and metabolite abundances across sourdough community classes.** Spearman correlations between log-transformed metabolite abundances and sample-level pathway gene counts for aromatic amino acid biosynthesis (phenylalanine, tyrosine and tryptophan; **a**) and tyrosine metabolism **(b)**. Correlations are shown across all samples (overall), after adjustment for community class (class-adjusted), and separately within each of the five community classes. Class-adjusted correlations were calculated as partial rank correlations by regressing ranked pathway and metabolite values on community-class indicators and correlating the resulting residuals, thereby accounting for between-class differences. Filled circles indicate significant correlations (BH-FDR-adjusted $P < 0.05$), whereas open circles indicate non-significant correlations. Multiple-testing correction was performed separately for each analysis group.

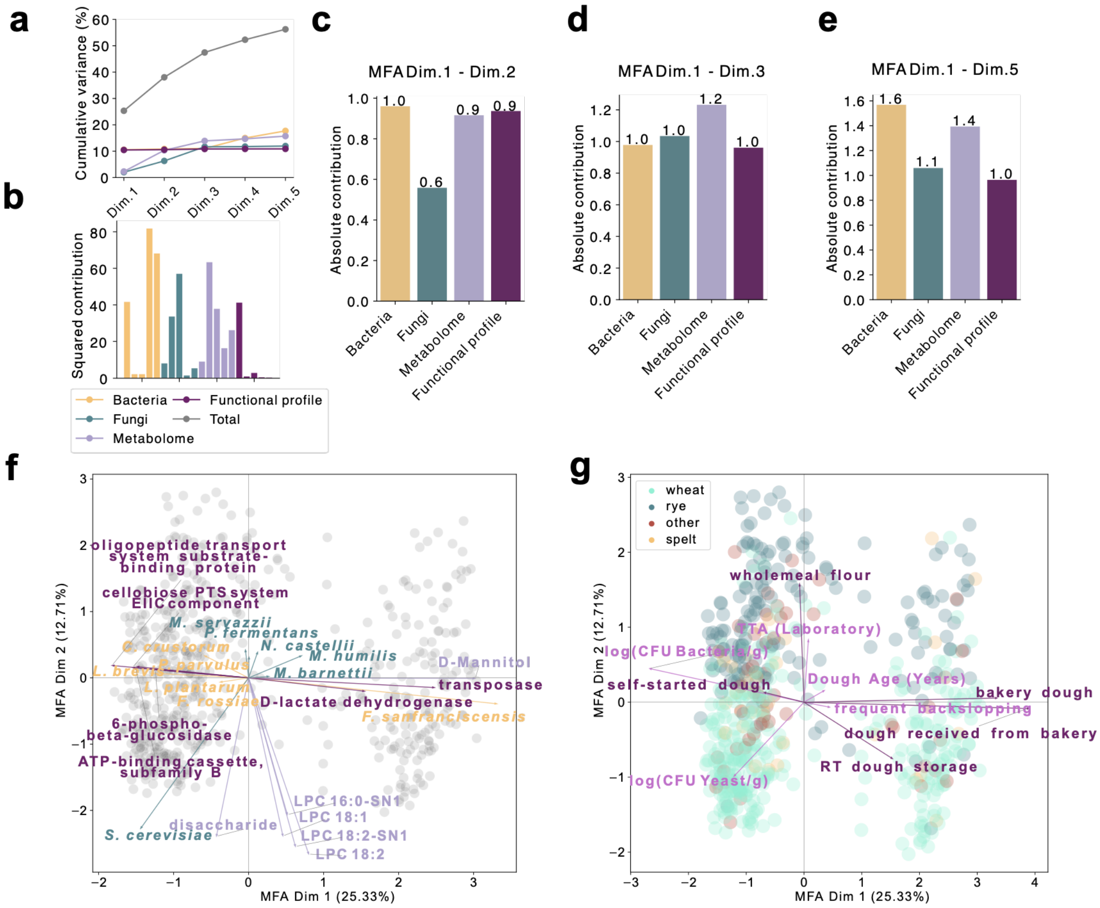


**Supplementary Figure 41. Multi-omics integration using multiple factor analysis (MFA).** **a**, Cumulative variance explained across MFA dimensions and data layers. **b**, Squared contributions of individual data layers to the first five MFA dimensions. **c-e**, Absolute contributions of data layers aggregated across dimensions 1-2 **(c)**, 1-3 **(d)** and 1-5 **(e)**. **f**, MFA ordination of samples along the first two dimensions, with arrows indicating the most strongly contributing features from each omics layer. **g**, MFA ordination colored by flour grain type, with arrows indicating the metadata features correlating most strongly with the first two dimensions.

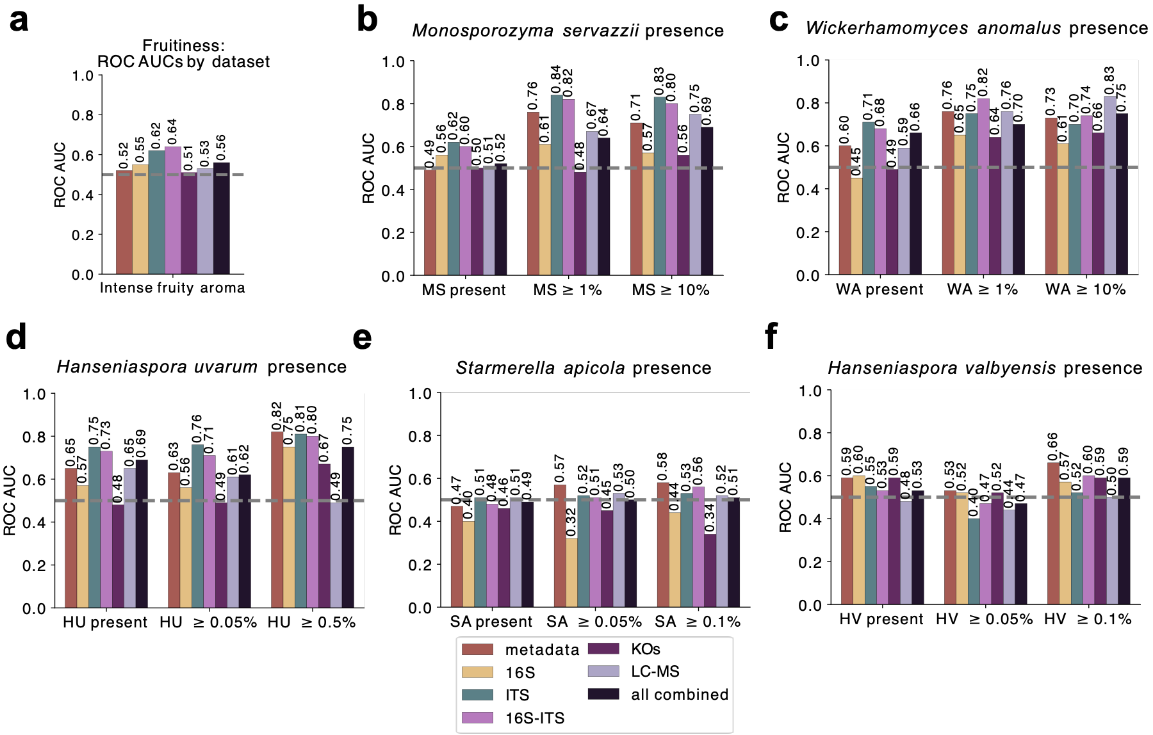


**Supplementary Figure 42. Predictability of fruity aroma and associated fungal taxa across multi-omics layers. a**, Random forest classification performance (macro-averaged ROC AUC) for citizen-reported fruity aroma, using metadata, bacterial (16S), fungal (ITS), combined microbial profiles, KEGG Orthologs (KOs), LC-MS/MS metabolomic features or all data layers combined. **b-f**, Predictability of the presence of fungal species associated with fruity aroma (Fig. 4b), using the same data layers while excluding the respective prediction targets. Presence thresholds were defined based on the relative abundance ranges associated with fruity aroma in Fig. 4b. Species shown are *Monosporozyma servazzii* **(b)**, *Wickerhamomyces anomalus* **(c)**, *Hanseniaspora uvarum* **(d)**, *Starmerella apicola* **(e)** and *Hanseniaspora valbyensis* **(f)**.

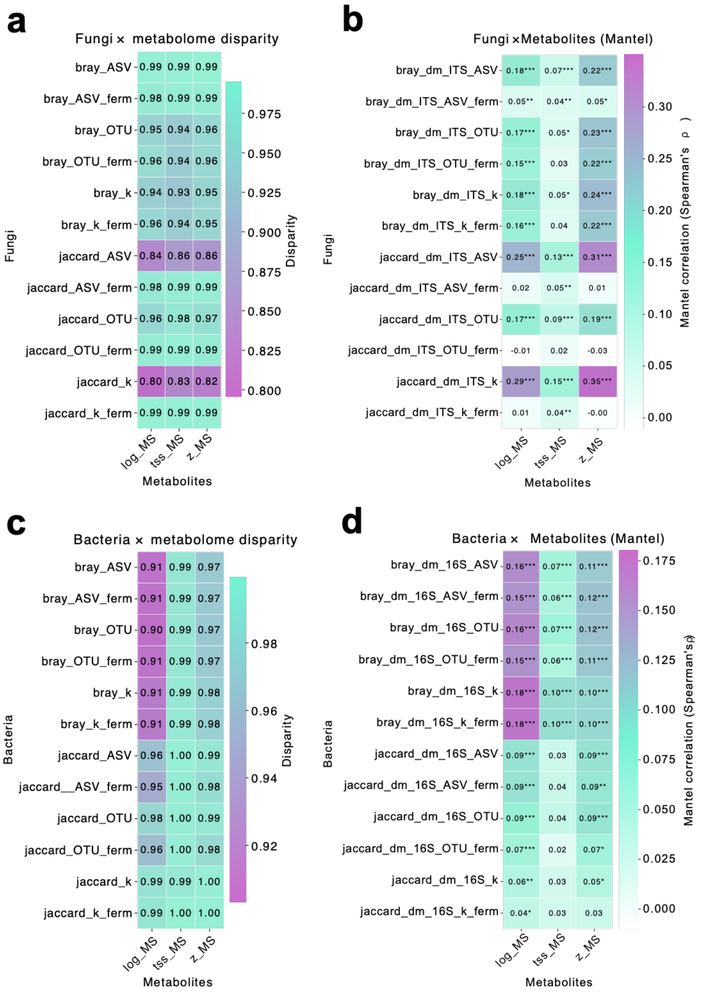


**Supplementary Figure 43. Microbiota-metabolome correspondence in sourdough microbiomes. a,b**, Procrustes **(a,c)** and mantel Spearman **(b,d)** correspondence between metabolomic and fungal **(a,b)** or bacterial **(c,d)** community profiles across distance metrics (Jaccard, Bray-Curtis), feature resolutions (ASVs, OTUs, k-mers), dataset subsets (full versus restricted to dominant fermentative taxa) and LC-MS/MS normalization methods (log, total-sum scaling and z-score).

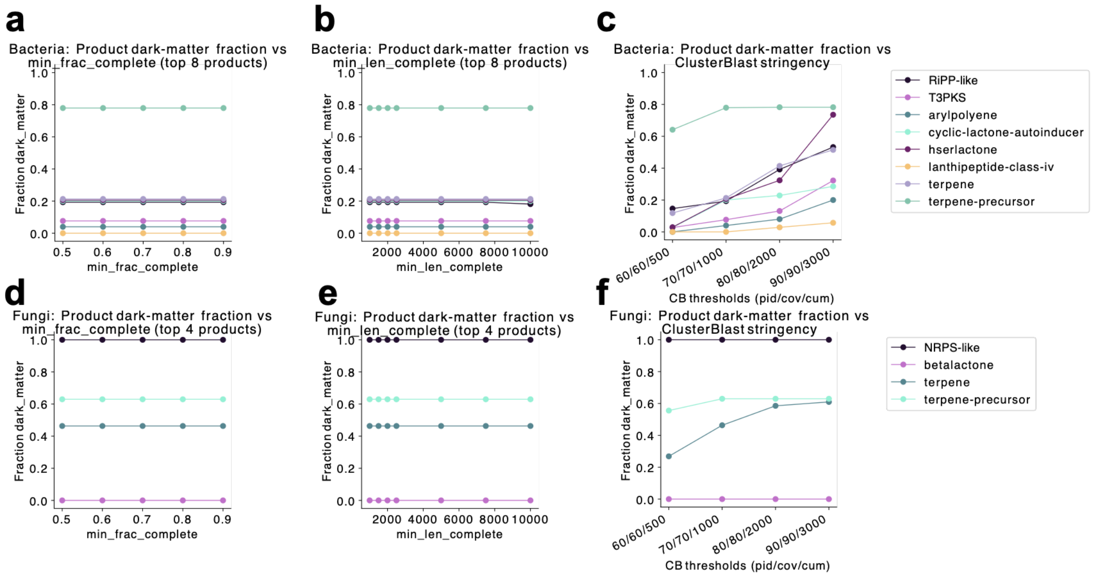

**Supplementary Figure 44. Sensitivity analysis of uncharacterized biosynthetic potential in sourdough microbiomes. a-f**, Sensitivity of the estimated fraction of uncharacterized biosynthetic gene clusters (BGCs; “biosynthetic dark matter”) to minimum completeness fraction **(a,d)**, minimum fragment length **(b,e)** and ClusterBlast similarity thresholds **(c,f)**, shown for bacterial **(a-c)** and fungal **(d-f)** metagenomes.

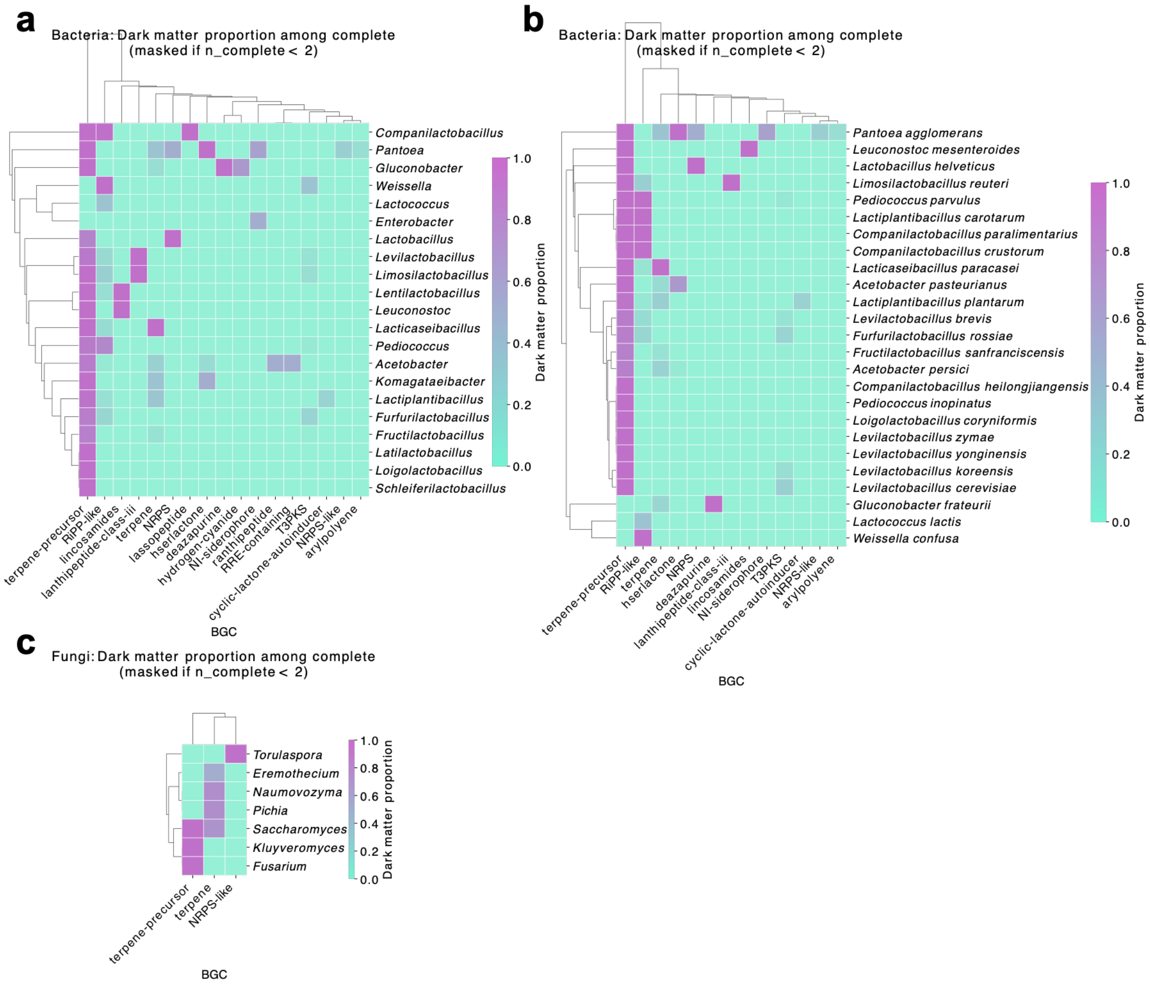



**Supplementary Figure 45. Taxonomic distribution of uncharacterized biosynthetic gene clusters in sourdough microbiomes. a-c**, Proportion of biosynthetic gene clusters (BGCs) classified as uncharacterized (“biosynthetic dark matter”) across bacterial genera **(a)**, bacterial species **(b)** and fungal genera **(c)**. The x-axis indicates the fraction of uncharacterized BGCs within each taxon. Taxa containing only a single complete uncharacterized BGC, as defined by the completeness criteria in Methods, were excluded.

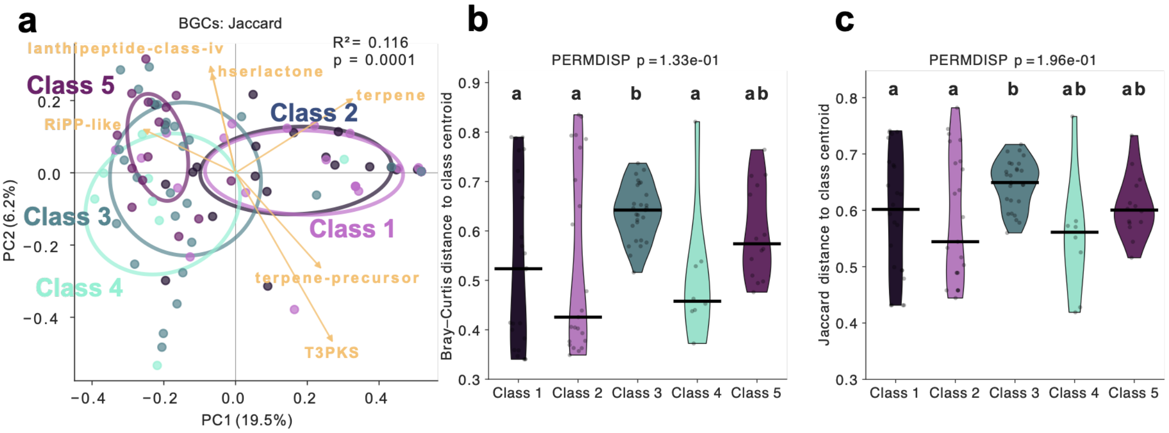


**Supplementary Figure 46. Community-associated variation and multivariate dispersion of predicted biosynthetic gene cluster repertoires**. **a**, Principal coordinates analysis (PCoA) of Jaccard dissimilarities calculated from the presence-absence of grouped non-fragmented biosynthetic gene clusters (BGCs) across sourdough samples. Points represent individual sourdoughs, colored by community class; ellipses represent within-class covariance. PERMANOVA statistics indicate the association between community class and BGC repertoire composition. **b-c**, Multivariate dispersion of BGC repertoires across community classes, calculated as distances to class centroids in principal coordinate space using Bray-Curtis **(b)** and Jaccard **(c)** dissimilarities. Violin plots show the distribution of distances, with horizontal lines indicating medians. Global differences in dispersion were assessed using permutation-based tests of multivariate dispersion (PERMDISP; 9,999 permutations). Pairwise differences were assessed using Mann-Whitney U tests with BH-FDR correction. Compact letter displays indicate significance groups, with classes sharing a letter not differing significantly.

### Supplementary Notes

#### Citizen science microbiome report generation pipeline

To communicate back to citizens about sourdough microbiome insights as well as metadata comparisons across all participants, we established a custom, multi-lingual framework for report generation and inclusive (multi-lingual and AI-assisted) scientific result communication. Personalized citizen-science reports were generated through a semi-automated reporting pipeline implemented in Python and Jupyter notebooks. Reports integrated participant metadata, laboratory measurements, bacterial and fungal microbiome profiling results, ecological clustering assignments (“sourdough community classes”), and comparative cohort-level analyses into individualized visual summaries (Fig. S1). The pipeline was implemented in seven languages using language-specific template adaptations (English, German, French, Italian, Finnish, Romanian, and Dutch).

The reporting workflow generated sample-specific summaries, including:

- dominant bacterial and fungal taxa,
- relative-abundance visualizations,
- community-class comparisons,
- alpha-diversity summaries,

- prevalence-based comparisons of dominant and low-abundance taxa,
- geographically contextualized microbiome similarity visualizations,
- and community-class-associated microbial indicator taxa.

Community-class indicator taxa were derived from cluster-level abundance comparisons and integrated into dynamically assembled narrative report sections. Report text generation was fully deterministic and template-based, with conditional logic used to adapt ecological interpretations, taxonomic summaries, and visual outputs to participant-specific microbiome compositions and metadata.

Reports were rendered using custom HTML templates implemented with Jinja2 and converted into printable PDF-compatible layouts. Batch report generation was automated using Papermill, enabling scalable execution across participant subsets, collection hubs, and language versions. Visualizations were generated using matplotlib, seaborn, geopandas, folium, and related Python visualization libraries.

The reports additionally included participant-oriented educational and interactive components, including QR-code-based access to the AI-assisted sourdough chatbot “Dough-Pro”. Dough-Pro was implemented as an OpenAI GPT-based browser chatbot guided by a custom system prompt and supported by curated contextual resources, including example reports, interpretation guidelines, and educational materials also published through the HealthFerm citizen science blog. The chatbot was designed to assist participants in interpreting personalized microbiome reports and to answer broader fermentation-related questions. Large language models were not used during report generation itself, which remained fully deterministic and template-driven.

For continued availability, Dough-Pro was subsequently adapted into a ChatGPT plugin. The archived plugin version 0.21.2 retains the original knowledge resources and adds a read-only literature service for retrieving scientific references and abstracts from PubMed and Europe PMC, for additional reinforcement of grounding the responses in scientific literature. This service was forked and adapted from https://github.com/cyanheads/pubmed-mcp-server. As of 2 December 2026, the plugin was under OpenAI review, with public distribution and long-term availability under the name “Dough-Pro” planned following approval.

The report-generation notebooks, HTML template, rendering workflows, language-specific adaptations, original chatbot prompt, and versioned Dough-Pro plugin package are available in the (https://github.com/bokulich-publications/personalized-microbiome-reporting).

#### Representative subset selection from high-dimensional marker data

##### Input data and distance computation

To select a small, representative subset of samples for follow-up profiling (e.g. shotgun sequencing) from a larger dataset (e.g., marker-gene data), we developed *intelligrate.subset*, a distance-based optimisation framework that identifies subsets which (i) preserve the global structure of the full dataset and (ii) optionally satisfy metadata balance constraints. Given a feature table $X$ for $n$ samples and a target subset size $k \ll n$, the goal is to select a subset $S \subset \{1, \ldots, n\}$, $| S | = k$, that minimizes information loss relative to the full dataset. This subset selection operates on a sample-sample distance matrix $D \in \mathbb{R}^{n \times n}$ computed from input (e.g., marker gene) profiles.

Input features were preprocessed using total-sum scaling followed by Bray-Curtis. Alternative transformations such as a centred log-ratio (CLR) transform and Euclidean distances in CLR space, corresponding to Aitchison distances, are also supported. Distances were computed once and reused throughout optimization.

The final output of *intelligrate.subset* is a list of selected sample identifiers, these subsets are intended for downstream analyses requiring expensive or labour-intensive profiling (e.g. shotgun sequencing, metabolomics), while preserving the diversity and structure of the full input feature dataset.

#### k-medoids initialization

As an initial, deterministic baseline, we selected $k$ (in our case $k = 10$) representative samples using k-medoids clustering on the distance matrix $D$. K-medoids clustering identifies a subset of actual samples (medoids) that minimize the total within-cluster dissimilarity:

$$\min_{S,\,|S|=k} \sum_{i=1}^{n} \min_{j \in S} D_{ij} \quad (1)$$

This solution provides a strong initialization for subsequent optimization and, on its own, already yields subsets that preserve global diversity.

#### Genetic algorithm

To further improve subset quality and incorporate additional constraints, we refined the k-medoids solution using a genetic algorithm (GA) operating directly on feature subsets.

Each individual in the population represents a subset $S$ of size $k$. The GA uses:

- **Selection** proportional to fitness,
- **Crossover** by exchanging sample indices between subsets,
- **Mutation** by randomly replacing a small number of samples, while strictly enforcing the predefined, fixed subset size.

The initial population is seeded with the k-medoids solution and random perturbations thereof and the primary optimization objective is to minimize the mean distance from all samples to their nearest selected representative:

$$\mathcal{L}_{\text{cover}}(S) = \frac{1}{n}\sum_{i=1}^{n} \min_{j \in S} D_{ij} \text{ (2)}$$

This objective directly quantifies how well the subset $S$ covers the full dataset in marker space and corresponds to minimizing reconstruction error under a nearest-neighbour approximation.

Optionally, when sample metadata are available (e.g. geographic origin, processing category, experimental batch), additional penalty terms can be included to encourage balanced representation across all available / important metadata. For a categorical metadata variable $m$, let $p_m$ denote the empirical distribution in the full dataset and $\hat{p}_m(S)$ the distribution within the subset. A penalty term of the form

$$\mathcal{L}_{\text{meta}}(S) = \sum_m \text{JSD}(p_m \parallel \hat{p}_m(S)) \text{ (3)}$$

was added to the objective, where JSD denotes Jensen-Shannon divergence.

The total optimization objective becomes:

$$\mathcal{L}(S) = \mathcal{L}_{\text{cover}}(S) + \lambda_{\text{meta}} \mathcal{L}_{\text{meta}}(S) \text{ (4),}$$

with $\lambda_{\text{meta}}$ controlling the trade-off between diversity coverage and metadata balance.

The GA runs for a fixed number of generations (in our case 100 generations). Elitism was used to retain the best solutions across generations (the best solution was always retained from one to the next generation). Final subsets were selected as the lowest-loss solution encountered during optimization. All random operations were controlled by fixed seeds to ensure reproducibility.

#### Marker gene-based community function inference

##### Pre-processing and compositional transforms

To extend high-resolution functional information from representative subsets to larger cohorts, we developed a kNN-based inference framework that infers one feature space from another using paired reference samples. Using *intelligrate.extrapolate*, we analyzed 100 sourdough samples with paired (i) marker-gene-derived amplicon k-mer profiles (X) and (ii) shotgun-derived functional profiles based on KEGG Ortholog abundances (Y). Marker features were represented as count tables, whereas functional profiles were represented as transcript-per-million (TPM) tables on a per-sample basis.

For any feature table $V \in \{X, Y\}$, rows were first normalized by total-sum scaling (TSS):

$$\text{tss}(v)_j = \frac{v_j}{\sum_k v_k} \text{ (5)}$$

A centred log-ratio (CLR) transform was then applied row-wise:

$$\text{clr}\left(v\right)_j = \log\left(v_j + \alpha\right) - \frac{1}{d} \sum_{k=1}^{d} \log\left( v_k + \alpha\right) \text{ (6)},$$

where $d$ is the number of retained features and $\alpha$ is a small pseudocount.

Subsequently, all distances calculated in *intelligrate.extrapolate* in CLR space correspond to Aitchison distances.

#### Unsupervised embedding of marker space

To obtain a reusable, low-dimensional representation of marker profiles, we fitted an unsupervised embedding on the full marker dataset using CLR-transformed features. Marker features were filtered by prevalence (minimum number of samples exceeding a detection threshold in the untransformed space). The embedding was then computed as follows:

1. Compute CLR-transformed marker matrix $X_{\text{clr}}$.
2. Column-center the matrix:

$$\boldsymbol{X}_{\boldsymbol{c}} = \boldsymbol{X}_{\textbf{clr}} - \boldsymbol{\mu}_{\boldsymbol{X}} \text{ (7)},$$

   where $\mu_X$ is the column mean.

3. Fit a truncated singular value decomposition (SVD) with $k$ components and obtain sample embeddings *Z*

$$Z = \text{SVD}(X_c) \text{ . (8)}$$

This embedding depends only on marker data and was fitted once on the complete marker table, then reused to transform any subset of samples (also including samples, e.g., without shotgun data).

#### Supervised diagonal metric learning (optional)

Within training folds, we optionally refined distances in marker embedding space using diagonal metric learning to improve correspondence with functional variation. Given training embeddings $Z$ and functional profiles $Y_{\text{clr}}$, we randomly sampled pairs of samples $(i, j)$ and constructed:

$$A_{(i,j),\ell} = (Z_{i\ell} - Z_{j\ell})^2 \text{ (9), and}$$

$$b_{(i,j)} = \parallel Y_{\text{clr},i} - Y_{\text{clr},j} \parallel_2^2 \text{ (10) .}$$

We then estimated non-negative diagonal weights $w$ by ridge-regularized regression:

$$\min_{w \geq 0} \parallel Aw - b \parallel_2^2 + \lambda \parallel w \parallel_2^2 \text{ (11) .}$$

The learned metric was applied by rescaling embedding dimensions,

$$Z \leftarrow Z \odot \sqrt{w} \text{ (12)},$$

yielding a diagonally weighted Euclidean distance matrix. This procedure aimed at better preserving interpretability and avoids overfitting associated with, e.g., full Mahalanobis metrics.

#### Kernel k-nearest-neighbour regression

Functional profiles were predicted in CLR space using kernel k-nearest-neighbour (kNN) regression in the embedded marker space. For a test sample with embedding $z$, the $k$ nearest neighbours $\mathcal{N}_k(z)$ were identified by Euclidean distance in the (optionally reweighted, via diagonal metric learning) embedding space. Neighbours were weighted using a radial basis function (RBF) kernel:

$$w_i(z) = \exp\left(-\frac{\|z-z_i\|_2^2}{2\tau_{abs}^2}\right) \text{ (13) .}$$

The kernel bandwidth $\tau_{\text{abs}}$ was set adaptively as:

$$\tau_{\text{abs}} = \tau_{\text{mult}} \cdot \text{median}(\textit{kNN distance among training samples}) \text{ (14) ,}$$

ensuring scale-invariant smoothing across datasets. Predictions in target space (either full $Y_{\text{clr}}$ or a latent representation of *Y*; see below) were computed as:

$$\hat{y}(z) = \frac{\sum_{i \in \mathcal{N}_k(z)} w_i(z)\, y_i}{\sum_{i \in \mathcal{N}_k(z)} w_i(z)} \text{ (15).}$$

To prevent overfitting, predictions were further mixed with the global training-set mean $\bar{y}$:

$$\hat{y}_{\text{mix}} = (1 - \lambda)\hat{y} + \lambda\bar{y} \text{ (16),}$$

where $\lambda$ is a shrinkage hyperparameter.

#### Latent functional target model (optional)

For high-dimensional functional profiles (e.g., large KO tables), we optionally added an option to fit a latent functional model. Within each training fold, CLR-transformed functional profiles were in that case column-centred and projected onto $k_Y$ latent components using truncated SVD. Kernel kNN regression was then applied in this latent space, followed by inverse transformation back to CLR space:

$$\hat{Y}_{\text{clr}} = \text{SVD}^{-1}(\hat{T}) + \mu_Y \text{ (17).}$$

Row means were subtracted after decoding to enforce the CLR constraint. Although supported in hyperparameter grid selections, this option was rarely selected during hyperparameter optimization, but might help with highly complex feature spaces.

#### Out-of-distribution shrinkage (optional)

To stabilize predictions for samples distant from the training manifold, shrinkage toward the global training-set mean was made distance-dependent. Specifically, $\lambda$ in Eq. 16 was computed as a function of the nearest-neighbour distance in embedding space, such that samples farther from the training data were more strongly regularized toward the global mean profile**.**

#### Feature selection and hyperparameter optimization

The intelligrate.extrapolate framework supports several optional model optimization strategies, including conventional hyperparameter grid searches, fixed-parameter sweeps and a genetic algorithm (GA) for joint feature selection and hyperparameter optimization. Conventional nested cross-validation selects hyperparameters based on the mean of the worst-performing quartile of inner-fold scores, whereas fixed-parameter sweeps evaluate predefined hyperparameter combinations using pooled out-of-fold (OOF) predictions. The GA additionally optimizes the subset of marker features used for functional inference.

Each GA candidate comprises a binary inclusion mask over the original marker features and a set of model and preprocessing hyperparameters. Feature selection is performed before compositional transformation and dimensionality reduction. Searchable parameters include marker prevalence filtering, CLR pseudocount, embedding dimensionality, number of nearest neighbors, kernel bandwidth, shrinkage toward the training-set mean, optional target dimensionality reduction, supervised metric learning, target prevalence and detection thresholds, and optional out-of-distribution adjustments. Parameters can also be held fixed during optimization.

For each candidate, an unsupervised marker embedding is fitted using the selected features across the available marker dataset, including samples without shotgun-derived functional profiles. Functional predictions are then generated using cross-validation on the paired reference samples. Within each training fold, target-feature filtering, supervised metric learning and optional target dimensionality reduction are fitted using training samples only. Held-out predictions are combined into a pooled OOF prediction table.

Candidate fitness is calculated from the correspondence between observed and predicted functional distance structures. Specifically, two Spearman correlations are computed between the upper triangular elements of sample-sample Aitchison distance matrices: one using the unthresholded functional profiles ($\rho_{\text{raw}}$) and another after applying a detection threshold to functional abundances ($\rho_{\text{strict}}$). Observed and predicted profiles are aligned to the union of functional features, normalized by total-sum scaling and CLR-transformed before distance calculation. For the thresholded evaluation, entries below the detection threshold are set to zero before CLR transformation.

The GA fitness function is defined as:

$$\mathbf{F} = \frac{\boldsymbol{w_{raw} p_{raw} + w_{strict} p_{strict}}}{\boldsymbol{w_{raw} + w_{strict}}} \quad (18),$$

with default weights $w_{raw} = 2$ and $w_{strict} = 1$, and is calculated from pooled OOF predictions.

The GA iteratively refines candidate configurations through elitist selection, crossover and mutation. The highest-scoring candidates are retained across generations, while additional candidates are generated by recombining and modifying their feature masks and hyperparameters. Mutation allows exploration beyond the initial predefined hyperparameter values, subject to parameter-specific bounds. Optimization terminates after a specified number of generations or upon reaching an optional fitness threshold. The highest-scoring recorded configuration is retained for subsequent model fitting.

Because the GA repeatedly evaluates feature subsets and hyperparameters using the same cross-validation partitions, its optimized fitness represents a model-selection score and not an independent estimate of generalization performance.

#### Cross-validation, performance evaluation, controls and feature-level confidence

Model performance was evaluated using out-of-fold (OOF) predictions generated by cross-validation. For conventional nested cross-validation, outer folds were used to evaluate held-out predictions, while hyperparameters were selected within the corresponding training partitions using inner cross-validation. Hyperparameter selection was based on the recovery of between-sample functional structure, quantified by the Spearman correlation between observed and predicted sample-sample Aitchison distance matrices:

$$\boldsymbol{\mathcal{L}} = \boldsymbol{\rho}_{\textbf{Spearman}}\left(\boldsymbol{D}(\boldsymbol{Y}_{\textbf{clr}}), \boldsymbol{D}(\widehat{\boldsymbol{Y}}_{\textbf{clr}})\right) \text{ (19)},$$

where $D(\cdot)$ denotes the Aitchison distance matrix, computed as Euclidean distance in CLR space, and Spearman correlation was calculated between the upper triangular elements of the observed and predicted distance matrices. To favor robust configurations, inner-fold scores were aggregated using the mean of the lowest $\max(1, \lfloor 0.25K \rfloor)$ scores, where $K$ is the number of inner folds.

For optional fixed-parameter sweeps, predefined hyperparameter combinations were evaluated using pooled OOF predictions, and configurations were ranked by the detection-thresholded correlation between observed and predicted functional distance matrices. The optional GA instead jointly optimized marker features and model hyperparameters using the weighted pooled-OOF objective described above. Neither optimization strategy should be interpreted as an independent evaluation when its selected configuration is assessed using the same samples that informed selection.

As controls, model predictions were compared against null prediction structures that preserve marginal abundance characteristics while disrupting biologically meaningful sample-level alignment. These included sample-shuffled predictions, feature-shuffled predictions, and a cohort mean-profile baseline with small added noise. These controls evaluate whether recovery of distance structure and sample-level agreement exceeds expectations from marginal feature distributions alone.

In addition to global sample-level performance metrics, OOF predictions were used to quantify feature-level predictability for each feature, e.g., KEGG Ortholog (KO). For feature $j$, OOF predictability was defined as the Spearman correlation across samples between observed and OOF-predicted CLR abundances:

$$\rho_j = \mathrm{cor}_{\mathrm{Spearman}}\left(Y_{\mathrm{clr},ij}, \hat{Y}_{\mathrm{clr},ij}\right) \quad (20)$$

computed over samples with finite observed and predicted values. Features with insufficient valid OOF observations were not assigned a feature-level confidence score. To estimate confidence in feature-level predictability, OOF correlations were transformed using a Fisher-$z$ approximation. Specifically, observed $\rho_j$ values were transformed as:

$$z_j = \mathrm{atanh}\left(\rho_j\right) \quad (21)$$

and evaluated relative to a target correlation threshold $r_0$, using standard error:

$$\mathrm{SE}_j = \frac{1}{\sqrt{n_j - 3}} \quad (22)$$

where $n_j$ denotes the number of valid OOF observations for feature $j$. This yielded a correlation confidence score ($\mathrm{conf}_{\mathrm{corr}}$) estimating the probability, under the normal approximation, that the true OOF correlation exceeds $r_0$. These values are interpreted as graded reliability scores rather than formal posterior probabilities, and can serve as control level for the reliability of feature level inference.

To complement OOF predictability, we additionally quantified marker-neighborhood stability ($\mathrm{conf}_{\mathrm{stab}}$), assessing whether target features vary smoothly in marker-derived sample space. For each sample, $k$-nearest neighbors were identified in the marker embedding, and local neighbor variance in CLR abundance was computed for each feature. Observed local variance was compared against a random-neighbor null distribution. Features whose local neighborhoods exhibited substantially lower dispersion than expected under random sampling received higher stability confidence scores.

An overall per-feature confidence score was then defined as:

$$\mathrm{confidence}_j = \mathrm{conf}_{\mathrm{corr},j} \times \mathrm{conf}_{\mathrm{stab},j} \quad (23)$$

High-confidence features therefore correspond to KOs that are both reproducibly recovered in held-out prediction and locally stable in marker space (Fig. S37). Low-confidence features may reflect sparse, weakly marker-associated, highly strain-variable, or otherwise unresolved functions. These confidence scores provide a diagnostic framework for feature-level interpretation and optional confidence-based filtering for downstream analyses.

### Construction of an environment-specific PICRUSt2 reference database

#### Representative species and genome selection and retrieval

To benchmark the *intelligrate.extrapolate* framework for functional inference against the PICRUSt2 inference both using the default reference database and an environment-specific database, we constructed a custom PICRUSt2 bacterial reference database enriched for sourdough- and fermentation-associated genomes and their associated functional profiles. Candidate bacterial species to be included in the database were first identified from shotgun metagenomic read, contig, and MAG taxonomies derived from the sourdough dataset. To avoid retrieval of low-signal taxa, species were prefiltered by requiring at least one abundance or prevalence metric (mean abundance, median abundance, prevalence, total abundance, or maximum abundance) ≥1%. For each retained species, NCBI Assembly was queried using Entrez E-utilities. Assemblies were ranked prioritizing: RefSeq reference genomes, assembly completeness (Complete Genome > Chromosome > Scaffold > Contig), RefSeq annotation category (reference > representative > other). For each species, the highest-ranked assembly was initially selected and genomic FASTA files together with associated assembly metadata were downloaded.

In parallel, a fermentation-focused genome retrieval strategy was implemented to identify assemblies specifically associated with sourdough and related fermentation environments. NCBI Assembly and BioSample metadata were screened using hierarchical keyword matching. Primary keywords included “sourdough”, “levain”, and “bakery”; secondary keywords included “fermentation”, “flour”, “starter”, “dough”, “beer”, and “kimchi”; extended keywords additionally included “grain”, “cereal”, “malt”, “kombucha”, “kefir”, “starter culture”, and “probiotic”. Candidate assemblies were ranked by keyword specificity, assembly level, completeness, contamination, and contig count.

All genomes were subsequently quality filtered. For genomes lacking precomputed quality metrics, completeness and contamination were estimated using CheckM v1 (checkm lineage_wf), excluding assemblies already classified as “Complete Genome”. Genomes were retained if completeness was ≥90% and contamination ≤5%. Finally, a single representative genome per species was selected. Fermentation- or sourdough-associated genomes were preferentially retained when available; otherwise the highest-ranked assembly passing quality thresholds was selected.

#### 16S rRNA extraction and representative reference-sequence processing

Bacterial 16S rRNA genes were predicted from each selected genome using barrnap (barrnap -k bac --reject 0.8). Genomes lacking detectable 16S genes were considered incomplete for downstream reference construction. In these cases, a same-species reference assembly was substituted for 16S extraction and subsequent copy-number estimation.

To reduce redundancy while preserving ecologically relevant sequence variation, 16S sequences were processed broadly following the PICRUSt2 database-construction workflow, with several documented modifications. Within each genome, multiple 16S copies were clustered using vsearch at 90% identity to collapse near-identical paralogs. Unlike the default PICRUSt2 workflow, which randomly selects representative sequences, the longest centroid sequence was retained for each genome to improve reproducibility and maximize retained phylogenetic information. Across genomes, identical full-length 16S sequences were collapsed using vsearch clustering at 100% identity. Resulting centroid sequences were aligned using ssu-align against the bacterial SSU covariance model (ssu-align --rfonly --dna). To reduce redundant downstream functional annotation among genomes indistinguishable at the amplicon level, additional dereplication was performed using the 16S V4 region targeted by the EMP 515F (GTGYCAGCMGCCGCGGTAA)/806R (GGACTACNVGGGTWTCTAAT) primer pair. Genomes were first grouped by identical full-length 16S sequences. Within each cluster, representative genomes were selected using a weighted ecological relevance score derived from sourdough abundance statistics (default weights: prevalence = 0.5, mean abundance = 0.4, total abundance = 0.1, median abundance = 0.0). Assembly quality and RefSeq category were used as secondary tie-breakers. Identical V4 sequences were subsequently collapsed using the same ranking procedure, yielding a final non-redundant representative set optimized for sourdough-associated taxa while minimizing redundant amplicon-level references.

#### Phylogenetic tree construction and reference-database formatting

A de novo bacterial 16S phylogeny was inferred from the aligned sequences using RAxML-NG under a GTR+G substitution model (raxml-ng --all --model GTR+G). An HMM profile was generated from the aligned sequences using HMMER (hmmbuild) to support SEPP-based phylogenetic placement. Subsequently, outputs were formatted into a PICRUSt2-compatible reference directory, including: aligned 16S reference sequences, reference phylogeny, HMM profile, SEPP-compatible placement files, marker gene copy-number tables, custom trait tables. To reduce bias from incomplete assemblies, genomes not classified as “Complete Genome” were additionally mapped to same-species reference assemblies from NCBI, and 16S copy number was re-estimated using barrnap on the reference genome. Final copy-number estimates were filtered to genomes retained in the custom database and capped at a maximum of 10 copies, consistent with PICRUSt2 defaults. Reference-genome estimates replaced incomplete-assembly estimates when available.

#### Functional annotation and trait-table generation

All genomes retained in the final database were annotated using eggNOG-mapper with DIAMOND-based orthology assignment and Prodigal gene prediction. KEGG Ortholog (KO) and Enzyme Commission (EC) trait count tables were generated from eggNOG annotations. Constant and all-zero trait columns were removed prior to downstream analysis. Finally, functional profiles were inferred using PICRUSt2 with the custom sourdough-specific bacterial reference database and SEPP-based placement.

### Modeling seasonality in cross-sectional data

#### Uncorrected harmonic model

To investigate seasonal trends in microbial alpha diversity (and measurements like pH, TTA, CFUs), we summarized each diversity metric by month of sample receipt. Monthly means and standard errors of the mean (SEM) were calculated for all metrics in the dataset. To enable cyclical modelling, month indices were converted to radians ($0$-$2\pi$).

We modelled seasonal dynamics using Fourier series regression, which allows flexible representation of periodic signals. The Fourier design matrix comprised a constant term and paired sine and cosine terms for each harmonic order $n$, with $n$ ranging from 1 to 4. For a given order $n$, the model equation was:

$$y = \beta_0 + \sum_{k=1}^{n} (\beta_{2k-1} \sin(\mathrm{kx}) + \beta_{2k} \cos(\mathrm{kx})) + \varepsilon, \text{ (24)}$$

$$later: \beta_{2k-1} = a, \ \beta_{2k} = b$$

Where $y$ denotes the monthly mean alpha diversity metric, $x$ the month in radians, and $\varepsilon$ the residual error term. Ordinary least squares regression was performed using statsmodels. Model fit quality was evaluated by the coefficient of determination ($R^2$), adjusted $R^2$, Akaike information criterion (AIC), and Bayesian information criterion (BIC).

For visualization, model fits for each harmonic order were plotted alongside the observed monthly means (±SEM). Predictions were generated for 200 equally spaced points over the 12-month cycle to produce smooth curves. The best-fitting model was selected based on maximized $R^2$ and minimized AIC.

#### Confounder-adjusted seasonal modeling with robust harmonic regression

To isolate seasonal effects from potential confounding variables, we first residualized each metric against a set of categorical and continuous covariates. Categorical covariates included flour type (grain), flour milling grade, flour organic status, feeding storage location, dough storage container, storage after feeding, dough storage cover, and yeast usage prior to sampling. Continuous covariates included dough yield, percentage dough per backslopping, dough age, storage temperature, temperature during feeding, and fermentation time.

For a given metric $y_i$ and observation $i$, residuals were obtained from the model:

$$y_i = \beta_0 + \sum_{j=1}^{p_c} \beta_j C_{ij} + \sum_{k=1}^{p_n} \gamma_k N_{ik} + \varepsilon_i \text{ (25)}$$

where $C_{ij}$ are dummy-coded categorical covariates, $N_{ik}$ are continuous covariates, and $\varepsilon_i$ are the residuals. The residuals $\hat{\varepsilon}_i$ were carried forward for seasonal modelling.

Following residualization, months were encoded as radians $\theta=2\pi m/12$ where $m$ is the month index (0-11). Seasonal patterns were then modelled using the same Fourier series form as in the base model. However, in contrast to the base model:

1. **Response variable (*y*)**: here, *y* represents confounder-adjusted residuals of the metric rather than raw metric values.
2. **Estimation method**: the model was fitted using inverse-probability-weighted least squares (WLS), where each observation was weighted by the inverse of its month-specific sample count, ensuring equal aggregate weight per month, with the weight

$$w_i = \frac{1}{n_{m(i)}} \text{ (26) ,}$$

where $n_{m(i)}$ is the sample count in its month, yielding equal total weight per month.

3. **Order selection ($\mathbf{AICc_{month}}$)**: Candidate orders $n \in \{1,2,3,4\}$ were fit by IPW-WLS to all observations. For each fitted order, we evaluated model adequacy on the month scale to target equal month influence. Let $k=1+2n$ (intercept plus $2n$ harmonics) and $n_{mo}$ be the number of months with data. Using the month-wise observed means $\bar{y}_m$ and the model’s month-wise predictions $\hat{y}_m$ we computed the residual sum of squares

$$SS_{res} = \sum_m (\bar{y}_m - \hat{y}_m)^2 \text{ (27) , and}$$

$$AIC_{month} = n_{mo} \ln\left(\frac{SS_{res}}{n_{mo}}\right) + 2k \text{ (28), and}$$

$$AIC\,c_{month} = AIC_{month} + \frac{2k(k+1)}{n_{mo}-k-1} \text{ (29).}$$

The order minimizing $\mathrm{AIC_{month}}$ was selected for that metric.

4. **Uncertainty estimation**: We quantified uncertainty via a month-stratified balanced bootstrap (B=2000). In each replicate we resampled an equal number of observations per month, refit the IPW-WLS Fourier model at the selected order, and predicted on a 12-month grid. The 2.5th/97.5th percentiles of the bootstrap predictions defined 95% CIs.

These modifications reduce bias from uneven monthly sampling, account for known confounding variables (fermentation practices and ingredients which explained most of the variance based on previous analyses), and provide more robust uncertainty quantification compared to the unadjusted model.

#### Driver screening for modulation of seasonality

After residualizing each metric $y_i$ against pre-specified technical and compositional covariates (see previous section), we screened environmental variables *Z* for evidence that they modulate the seasonal component of *y*. We retained the same seasonal backbone as before, a first-harmonic Fourier term, and asked whether *Z* changes its amplitude and/or timing.

Seasonal amplitude *A* was summarized from the base model (*a, b* from first formula),

$$A = \sqrt{a^2 + b^2} \text{ (30)}$$

and peak month *P* as

$$P = \frac{12}{2\pi} * arctan2(a, b) \in [0,12) \text{ (31).}$$

All models were fit by weighted least squares with invers-probability weights to equalize month contribution (as before in the base model).

Each candidate driver *Z* was evaluated in two ways for numeric variables and one way for categorical variables, always adding a main effect for *Z* and allowing *Z* to interact with the seasonal terms.

- Numeric (linear modulation):
  - $y_i = \beta_0 + \mathrm{a} * \sin(x_i) + b * \cos(x_i) + \gamma Z_i + \alpha(\sin(x_i Z_i)) + \delta(\cos(x_i Z_i)) + \varepsilon_i$ (32)
- Numeric (spline modulation): with cubic B-spline basis, df=d=4, no intercept
  - $y_i = \beta_0 + \mathrm{a} * \sin(x_i) + b * \cos(x_i) + \sum_{j=1}^{d} \beta_j B_j (Z_i) + \sum_{j=1}^{d} [\alpha_j \left(\sin\left(x_i B_i(Z_j)\right)\right) + \delta_j (\cos(x_i B_j(Z_i)))] + \varepsilon_i$ (33)
- Categorical (for factor Z with levels *l* and reference level $l_0$
  - $y_i = \beta_0 + \mathrm{a} * \sin(x_i) + b * \cos(x_i) + C(Z_i) + \sin(x_i) : C(Z_i) + \cos(x_i) : C(Z_i) + \varepsilon_i$ (34)

Rare levels (<10) were collapsed to ‘Other’. In the above 3 formulas, the interaction block (terms involving sin(x)*Z or cos(x)*Z or the spline basis) encodes seasonality modulation by Z. The main effects $\gamma Z_i$ or C(Z) or $\sum_{j=1}^{d} \beta_j B_j (Z_i)$ absorb non-seasonal mean shifts.

#### Model fitting, evidence and order-free selection

For each metric-driver pair we fit the base model and the augmented model(s), all by WLS with month-equalizing weights and HC3 covariance (in statsmodels, WSL fit). We quantified in-sample parsimony gain via the small-sample corrected AIC,

$$AICc = AIC + \frac{2k(k+1)}{n-k-1} \text{ (35),}$$

and report the delta of the base and the augmented model:

$$\Delta AICc = AICc_{base} - AICc_{aug} \text{ (36),}$$

so that positive values indicate improvement.

To assess out-of-sample generalisation, we performed leave-one-month-out cross-validation (LOMO-CV): for each held-out month, we trained on the remaining months and recorded the mean squared error in the held-out month and report

$$\Delta LOMO = MSE_{base} - MSE_{aug} \text{ (37),}$$

again with positive values indicating improvement. We additionally performed a joint F-test on the interaction block to test whether Z changes the seasonal component (amplitude) beyond any mean shift.

When both linear and spline numeric variants were valid, we retained the best evidence per driver (max ΔAICc and, separately, max ΔLOMO) and record which variant was better performing. For multiple drivers screened within a metric, interaction-block p-values were adjusted by Benjamini-Hochberg FDR. Effect-size summaries were derived from variation in seasonal amplitude and peak timing across the range of observed/tested Z, using month-balanced deciles (10th, 50th and 90th percentiles of Z). Amplitude change is reported as $A(q_{0.9})-A(q_{0.1})$, and peak shift as $|P(q_{0.9})-P(q_{0.1})|$. For categorical drivers, the same effect size metrics were calculated, but by level, and ranges were computed as max-min across all levels.

We only evaluated pairs with at least 4 distinct months represented and $n \geq 20$ samples overall. For LOMO-CV, folds with empty training or test data after filtering were skipped. All computations treated zeros as valid values and dropped missing values dynamically.

#### Deterministic text-mining pipeline for functional superpathway annotation

To streamline the assignment of KOs and KEGG pathways to customizable, biologically meaningful functional superpathways, we developed a deterministic automated text-mining pipeline. The pipeline combines classical natural language processing (TF-IDF-based text classification), exact gene-symbol matching, and curated rule-based keyword matching to assign each KO or pathway to a single superpathway while recording the complete decision trail for downstream review. The KO workflow requires (i) a manually curated reference table containing verified superpathway labels (*category_superset_refined*) for model training and exact symbol matching, and (ii) one or more KO tables to annotate. The pathway workflow uses an existing pathway annotation table containing pathway names and manually curated superpathway labels (*category_superset_refined_prev*) for quality control and consistency checking. A detailed README and reproducible Jupyter notebooks are provided in the GitHub repository (https://github.com/bokulich-publications/flour-power/tree/main/superpathway-nlp-classifier).

##### Deterministic superpathway assignments

For each KO (row), a single text string was formed by concatenating the available columns KO/ko, primary_sym, symbols, and description (as fetched from KEGG), followed by lowercasing and whitespace normalization. For pathways, the pathway name string (pathway) was lowercased and used as the input text. This text representation was used for both statistical classification and rule-based matching.

Superpathway assignment proceeded in a fixed priority order (see below; see github repo for more detailed variable descriptions) and produced both the final superpathway label and a full trail of the decision for manual review:

**Step 1: Unambiguous symbol transfer (“*symbol_exact*”)**

A gene-symbol-to-superpathway dictionary was built from the manually curated reference table using *primary_sym* and tokenized entries in symbols. A (gene) symbol was retained only if it mapped to exactly one superpathway across the reference (unambiguous mapping). For an input KO, if *primary_sym* matched this dictionary, the corresponding superpathway was assigned with *category_method = symbol_exact* and c*ategory_symbol_match* recorded.

**Step 2: TF-IDF text classification (“*tfidf*”)**

KOs not assigned by symbol transfer were classified using multinomial logistic regression trained on the reference labels. Features were TF-IDF-weighted unigrams and bigrams extracted from the KO text string (min_df = 2; max_df = 0.98; fixed token pattern allowing alphanumeric tokens with underscores/hyphens/periods). Training was deterministic with a fixed random seed. For each KO we recorded:

- top-1 predicted superpathway (*category_superset_refined*)
- top-1 probability (*category_confidence*)
- second-best superpathway and probability (*category_second_best, category_second_confidence*)
- probability margin (category_margin = top-1 − top-2) and set *category_method* = tfidf.

##### Step 3: Ordered keyword/regex refinement (“*rules_override*” / “rules”)

To enforce high-precision assignments in cases with explicit functional cues, we applied an ordered set of curated keyword/regex rules to the KO text string (first match wins). If the rule-inferred superpathway differed from the current assignment, it replaced it (*category_method = rules_override*) and the matched rule rationale was stored (*category_rule_hit, category_rule_rationale*). If a rule agreed with a low-confidence TF-IDF assignment, we retained the superpathway but recorded rule support (*category_method = rules*). The complete ordered rule list is provided in the repository.

##### Step 4: Uncertainty and missing-text flags

To support transparent downstream review, KOs were flagged if (i) the text string was empty/missing, or (ii) classification certainty was low according to fixed thresholds (*category_confidence* < 0.20 or *category_margin* < 0.05). Flags were stored as *category_review_flag_empty_annotation, category_review_flag_low_conf*, and their union *category_review_flag*. Flagging does not change the assigned superpathway.

#### Pathway table annotation/QC (pathway to superpathway consistency)

For pathway tables with an existing superpathway label column *category_superset_refined_prev* from manual annotation, we computed a rule-based suggested superpathway from the pathway name using the same keyword/rule criteria family and recorded:

- *category_superset_suggested_from_pathway*
- *suggestion_rationale*
- *suggestion_all_rule_hits*

We flagged rows for manual inspection when the suggested superpathway disagreed with *category_superset_refined_prev (flag_mismatch_to_KO_criteria)* or when *category_superset_refined_prev* was missing despite a strong suggestion (*flag_prev_missing_but_suggested*).

All steps, both for KO or pathway tables, are fully deterministic given the same inputs, including fixed rule order, fixed TF-IDF settings, and fixed random seed. The repository provides (i) notebooks to run KO and pathway annotation end-to-end, and (ii) the complete rule lists used for superpathway and flag assignment. To reproduce results exactly, users should run the notebooks/scripts with the same reference table for classification training.

### Supplementary tables

**Supplementary Table 1. Dataset identifiers and processing of integrated metadata variables.** Sources, dataset identifiers, and preprocessing steps for additional environmental, agricultural, and socioeconomic metadata variables used in this study. Datasets were retrieved in July 2025.

| Variable | Dataset identifier | Source | Processing |
|---|---|---|---|
| GDP per capita | GDP_prc_ppp_ind | EUROSTAT | According to prices in July 2025 |
| Organic farming area | organic_farming_cropar | EUROSTAT | In percentage per total utilized agricultural area |
| Agricultural area | agricultural_area_tag00025 | EUROSTAT | Used for normalization for per hectare normalizations |
| Pesticides | pesticides_tai02 | EUROSTAT | Normalized per hectare |
| Fertilizer input | fertilizers_aei_fm_usefert | EUROSTAT | Normalized per hectare |
| Farmland Bird Index | env_bio2 | EEA | Biodiversity proxy, no further processing |
| Mammal richness | Richness_10km_MAMMALS_mar2018_EckertIV | BiodiversityMapping.org | Extracted at sample coordinates at 10 km scale. Missing values replaced by mean richness within a 15 km buffer. |
| Bird richness | Richness_10km_Birds_v7_EckertIV_nonbreeding_no_seabirds | BiodiversityMapping.org | Extracted at sample coordinates at 10 km scale. Missing values replaced by mean richness within a 15 km buffer. |
| Amphibian richness | Richness_10km_AMPHIBIANS_dec2017_EckertIV | BiodiversityMapping.org | Extracted at sample coordinates at 10 km scale. Missing values replaced by mean richness within a 50 km buffer. |

**Supplementary Table 2. Metadata variables included in variance partitioning and their missingness.** Variables are grouped according to the eight metadata domains used for variance partitioning. Block-level missingness represents the proportion of missing entries across all samples and variables within each block; variable-level missingness represents the proportion of samples with missing values for the respective variable. Missing values were subsequently imputed jointly across metadata blocks using missForest before variance partitioning.

| Block | Overall Missingness (%) | Variable | Variable Type | Variable Missingness (%) |
|---|---|---|---|---|
| Agriculture | 9.462809917 | Percentage organic farming area | numeric | 0.60606061 |
| Agriculture | 9.462809917 | Inorganic fungicides | numeric | 12.1212121 |
| Agriculture | 9.462809917 | Insecticides and acaricides | numeric | 0.60606061 |

| | | | | |
|---|---|---|---|---|
| Agriculture | 9.462809917 | Insecticides based on pyrethroids | numeric | 0.60606061 |
| Agriculture | 9.462809917 | Manure input Nitrogen | numeric | 0.60606061 |
| Agriculture | 9.462809917 | Manure input Phosphorus | numeric | 1.66666667 |
| Agriculture | 9.462809917 | Morpholine fungicides | numeric | 38.3333333 |
| Agriculture | 9.462809917 | Organophosphorus insecticides | numeric | 70.6060606 |
| Agriculture | 9.462809917 | Plant growth regulators | numeric | 0.60606061 |
| Agriculture | 9.462809917 | Rodenticides | numeric | 17.5757576 |
| Agriculture | 9.462809917 | Soil sterilants (incl. nematicides) | numeric | 14.5454545 |
| Agriculture | 9.462809917 | Inorganic Fertilizers Nitrogen | numeric | 0.60606061 |
| Agriculture | 9.462809917 | Inorganic Fertilizers Phosphorus | numeric | 0.60606061 |
| Agriculture | 9.462809917 | Mineral Fertilizers Nitrogen | numeric | 0.60606061 |
| Agriculture | 9.462809917 | Mineral Fertilizers Phosphorus | numeric | 0.60606061 |
| Agriculture | 9.462809917 | Organic Fertilizers Nitrogen | numeric | 1.51515152 |
| Agriculture | 9.462809917 | Organic Fertilizers Phosphorus | numeric | 0.60606061 |
| Agriculture | 9.462809917 | Fungicides and bactericides | numeric | 0.60606061 |
| Agriculture | 9.462809917 | Fungicides based on benzimidazoles | numeric | 13.4848485 |
| Agriculture | 9.462809917 | Fungicides based on carbamates and dithiocarbamates | numeric | 2.27272727 |
| Agriculture | 9.462809917 | Fungicides based on imidazoles and triazoles | numeric | 0.60606061 |
| Agriculture | 9.462809917 | Bactericides | numeric | 28.7878788 |
| Collection bias | 0 | Sample Received Year | numeric | 0 |
| Collection bias | 0 | Sample Received Month | categorical | 0 |
| Collection bias | 0 | Sample Received Weekday | categorical | 0 |
| Collection bias | 0 | Daily Hub Temp (°C) | numeric | 0 |
| Collection bias | 0 | Plate | categorical | 0 |
| Collection bias | 0 | Amplicon Concentration | numeric | 0 |
| Collection bias | 0 | Distance to Collection Hub (km) | numeric | 0 |
| Collection bias | 0 | Batch (LC-MS/MS) | numeric | 0 |
| Collection bias | 0 | Injection Order | numeric | 0 |
| Fermentation | 3.872053872 | Dough Storage Container | categorical | 2.27272727 |
| Fermentation | 3.872053872 | Dough Storage Cover | categorical | 2.27272727 |
| Fermentation | 3.872053872 | Backslopping Frequency (per Month) | numeric | 3.48484848 |
| Fermentation | 3.872053872 | Temperature During Feeding (°C) | numeric | 2.42424242 |
| Fermentation | 3.872053872 | Time Feeding/Fermentation (h) | numeric | 4.39393939 |
| Fermentation | 3.872053872 | Storage Temperature (°C) | numeric | 4.24242424 |

| | | | | |
|---|---|---|---|---|
| Fermentation | 3.872053872 | Storage After Feeding | categorical | 6.06060606 |
| Fermentation | 3.872053872 | Dough Age (Years) | numeric | 2.72727273 |
| Fermentation | 3.872053872 | Self-Reported Sourdough Skill (Years) | categorical | 6.96969697 |
| Geography | 0.346320346 | Latitude | numeric | 0 |
| Geography | 0.346320346 | Longitude | numeric | 0 |
| Geography | 0.346320346 | Elevation (m) | numeric | 0 |
| Geography | 0.346320346 | Mean Annual Temperature | numeric | 0.60606061 |
| Geography | 0.346320346 | Temperature seasonality | numeric | 0.60606061 |
| Geography | 0.346320346 | Annual Precipitation | numeric | 0.60606061 |
| Geography | 0.346320346 | Precipitation seasonality | numeric | 0.60606061 |
| Indoor environment | 3.731060606 | Sample Source | categorical | 1.96969697 |
| Indoor environment | 3.731060606 | Feeding Storage Location | categorical | 2.27272727 |
| Indoor environment | 3.731060606 | Yeast Usage Prior | binary | 2.27272727 |
| Indoor environment | 3.731060606 | Pet Ownership | binary | 2.27272727 |
| Indoor environment | 3.731060606 | Ownership of Animals (No Hair) | binary | 2.27272727 |
| Indoor environment | 3.731060606 | Ownership of Animals (With Hair) | binary | 2.27272727 |
| Indoor environment | 3.731060606 | Ownership of Cat | binary | 2.27272727 |
| Indoor environment | 3.731060606 | Ownership of Dog | binary | 2.27272727 |
| Indoor environment | 3.731060606 | Presence of Plants | binary | 2.57575758 |
| Indoor environment | 3.731060606 | Presence of Kids | binary | 2.87878788 |
| Indoor environment | 3.731060606 | Number of Sourdoughs Maintained | numeric | 6.06060606 |
| Indoor environment | 3.731060606 | Other Fermentations | binary | 6.06060606 |
| Indoor environment | 3.731060606 | Fermented Alcoholic Beverages | binary | 6.06060606 |
| Indoor environment | 3.731060606 | Fermented Vegetables/Fruits | binary | 6.06060606 |
| Indoor environment | 3.731060606 | Fermented Acidic Beverages | binary | 6.06060606 |
| Indoor environment | 3.731060606 | Fermented Dairy Products | binary | 6.06060606 |
| Ingredients | 3.03030303 | Flour Type (Grain) | categorical | 4.39393939 |
| Ingredients | 3.03030303 | Flour Milling Grade | categorical | 4.39393939 |
| Ingredients | 3.03030303 | Flour Organic | binary | 2.87878788 |
| Ingredients | 3.03030303 | Water Source | categorical | 2.27272727 |
| Ingredients | 3.03030303 | Dough Yield | numeric | 2.87878788 |
| Ingredients | 3.03030303 | Percentage Dough per Backslopping | numeric | 2.87878788 |

| | | | | |
| --- | --- | --- | --- | --- |
| Ingredients | 3.03030303 | Flour Additions | binary | 2.27272727 |
| Ingredients | 3.03030303 | Flour Change | binary | 2.27272727 |
| Outdoor environment | 0.052700922 | Land Cover: Cropland | numeric | 0 |
| Outdoor environment | 0.052700922 | Land Cover: Tree Cover | numeric | 0 |
| Outdoor environment | 0.052700922 | Land Cover: Shrubland | numeric | 0 |
| Outdoor environment | 0.052700922 | Land Cover: Grassland | numeric | 0 |
| Outdoor environment | 0.052700922 | Land Cover: Built-up Area | numeric | 0 |
| Outdoor environment | 0.052700922 | Land Cover: Bare/Sparse Vegetation | numeric | 0 |
| Outdoor environment | 0.052700922 | Land Cover: Open Water | numeric | 0 |
| Outdoor environment | 0.052700922 | Land Cover: Herbaceous Wetland | numeric | 0 |
| Outdoor environment | 0.052700922 | Land Cover: Mangroves | numeric | 0 |
| Outdoor environment | 0.052700922 | Urbanization Score | numeric | 0 |
| Outdoor environment | 0.052700922 | Water Environment Score | numeric | 0 |
| Outdoor environment | 0.052700922 | Nature Score | numeric | 0 |
| Outdoor environment | 0.052700922 | Agricultural Score | numeric | 0 |
| Outdoor environment | 0.052700922 | Urbanization Category | categorical | 0 |
| Outdoor environment | 0.052700922 | BioIntactness | numeric | 0 |
| Outdoor environment | 0.052700922 | Bird Richness | numeric | 0 |
| Outdoor environment | 0.052700922 | Mammal Richness | numeric | 0 |
| Outdoor environment | 0.052700922 | Amphibian Richness | numeric | 0 |
| Outdoor environment | 0.052700922 | Specific Leaf Area (SLA) | numeric | 0 |
| Outdoor environment | 0.052700922 | Leaf Dry Matter Content (LDMC) | numeric | 0 |
| Outdoor environment | 0.052700922 | Leaf Nitrogen Content (LNC) | numeric | 0 |
| Outdoor environment | 0.052700922 | Gross nutrient balance Nitrogen | numeric | 0.60606061 |
| Outdoor environment | 0.052700922 | Gross nutrient balance Phosphorus | numeric | 0.60606061 |
| Sociocultural | 6.212121212 | Dough Source | categorical | 0 |
| Sociocultural | 6.212121212 | Language | categorical | 0 |
| Sociocultural | 6.212121212 | Normalized Population Density | numeric | 0 |
| Sociocultural | 6.212121212 | Gross Domestic Product (GDP) | numeric | 0.60606061 |
| Sociocultural | 6.212121212 | Perceived Health Benefits | binary | 7.42424242 |
| Sociocultural | 6.212121212 | Baking Motivation: Taste | binary | 7.42424242 |

| | | | | |
|---|---|---|---|---|
| Sociocultural | 6.212121212 | Baking Motivation: Enjoy Baking | binary | 7.42424242 |
| Sociocultural | 6.212121212 | Baking Motivation: Lower Cost | binary | 7.42424242 |
| Sociocultural | 6.212121212 | Baking Motivation: Intolerance/Allergy | binary | 7.42424242 |
| Sociocultural | 6.212121212 | Baking Motivation: Health | binary | 7.42424242 |
| Sociocultural | 6.212121212 | Baking Motivation: Tradition | binary | 7.42424242 |
| Sociocultural | 6.212121212 | Baking Motivation: Hobby | binary | 7.42424242 |
| Sociocultural | 6.212121212 | Baking Motivation: Business/Job | binary | 7.42424242 |
| Sociocultural | 6.212121212 | Baking Motivation: Sustainability | binary | 7.42424242 |
| Sociocultural | 6.212121212 | Baking Motivation: Other Reasons | binary | 7.42424242 |
| Sociocultural | 6.212121212 | Perceived Benefit: Better Digestibility | binary | 7.42424242 |
| Sociocultural | 6.212121212 | Perceived Benefit: Stable Glucose Levels | binary | 7.42424242 |
| Sociocultural | 6.212121212 | Perceived Benefit: Increased Satiety | binary | 7.42424242 |
| Sociocultural | 6.212121212 | Perceived Benefit: Nutrient Availability | binary | 7.42424242 |
| Sociocultural | 6.212121212 | Perceived Benefit: Healthier Ingredients | binary | 7.42424242 |
| Sociocultural | 6.212121212 | Perceived Benefit: Mental Health | binary | 7.42424242 |
| Sociocultural | 6.212121212 | Perceived Benefit: Intolerance/Allergy | binary | 7.42424242 |
| Sociocultural | 6.212121212 | Perceived Benefit: Gut Health | binary | 7.42424242 |
| Sociocultural | 6.212121212 | Perceived Benefit: Other Health Advantages | binary | 7.42424242 |

**Supplementary Table 3. Agreement between clustering algorithms for community class determination ($k = 5$).** Five-cluster solutions were generated using hierarchical clustering (Ward’s linkage), K-means and Gaussian mixture models (GMMs) applied to Bray-Curtis or Jaccard dissimilarity profiles of combined bacterial and fungal communities. Agreement between clustering algorithms was assessed using adjusted Rand indices (ARI) and normalized mutual information (NMI), with higher values indicating greater agreement.

| Dissimilarity | Comparison | ARI | NMI |
|---|---|---|---|
| Bray-Curtis | Hierarchical vs. K-means | 0.461 | 0.596 |
| Bray-Curtis | Hierarchical vs. GMM | 0.461 | 0.596 |
| Bray-Curtis | K-means vs. GMM | 1.000 | 1.000 |
| Jaccard | Hierarchical vs. K-means | 0.164 | 0.290 |
| Jaccard | Hierarchical vs. GMM | 0.164 | 0.290 |
| Jaccard | K-means vs. GMM | 1.000 | 1.000 |

**Supplementary Table 4. Sensitivity of sourdough community clustering ($k = 5$) to dissimilarity metrics across clustering algorithms.** After assigning classes in dissimilarity space, cluster separation was evaluated in the original relative-abundance feature space using silhouette scores, Calinski-Harabasz indices and Davies-Bouldin indices. Higher silhouette and Calinski-Harabasz scores and lower Davies-Bouldin indices indicate better separation.

| Dissimilarity | Clustering algorithm | Silhouette | Calinski-Harabasz | Davies-Bouldin |
|---|---|---|---|---|
| Bray-Curtis | Hierarchical | **0.270** | 108.422 | **1.635** |
| Bray-Curtis | K-means | 0.252 | **125.184** | 1.727 |
| Bray-Curtis | GMM | 0.252 | **125.184** | 1.727 |
| Jaccard | Hierarchical | -0.035 | 1.655 | 15.725 |
| Jaccard | K-means | -0.039 | **1.715** | 14.621 |
| Jaccard | GMM | -0.039 | **1.715** | 14.621 |

**Supplementary Table 5. Functional interpretation of WGCNA metabolite modules derived from LC-MS/MS metabolomics profiles.** Modules were annotated based on the dominant hub metabolites (highest module membership, kME) and shared biochemical classes. Representative hub metabolites are indicated for each module (with top kME values).

| Module | Module name (used in figures) | Representative hub metabolites (top kMEs) | Dominant biochemical annotations of top kMEs |
|---|---|---|---|
| yellow | Dicarboxylic fatty acid module | Hydroxysebacic acid, sebacic acid, 4-oxododecanedioic acid, diethyl sebacate, undecanedioic acid | Dicarboxylic fatty acid metabolism and ω-oxidation |
| turquoise | Proteolysis/peptide pool module | Ile-Trp/Trp-Ile, Leu-Gln, Phe-Pro, Leu-Tyr, Val-Gly-Val | Small peptide accumulation and amino-acid turnover |
| tan | Polyol fermentation module | Mannitol, sorbitol | Sugar alcohol metabolism |
| salmon | C18 unsaturated lipid module | 1-Monolinoleoyl-rac-glycerol, 1-monolinolenin, linoelaidic acid, monoelaidin | Unsaturated lipid hydrolysis and remodeling |
| red | Oxylipin module | HOTrE isomers, 13-hydroxy-octadecatrienoic acid, 9-KODE, oleoylethanolamide | Oxylipin and oxidized lipid metabolism |
| purple | Lysophosphatidylcholine module | LPC 20:1, LPC 17:0, LPC 18:0, LDGTS 16:0 | Lysophosphatidylcholine accumulation |
| pink | Unsaturated glycerolipid module | 2-linoleoylglycerol, glycerol monooleate, MGMG 18:3, DGMG 18:3 | Glycerolipid remodeling |
| midnightblue | Nucleoside turnover module | Adenosine, guanosine, inosine, deoxycytidine | Nucleic acid turnover and salvage metabolism |
| magenta | Linoleate oxylipin module | TriHOME isomers, pinellic acid, glycerophosphocholine | Oxidized linoleate metabolism |
| lightcyan | GABA/kynurenate module | Carboxyethyl-GABA, kynurenic acid, 2-ethyl-L-glutamic acid | Neuroactive amino-acid derivatives |

| | | | |
|---|---|---|---|
| greenyellow | Maltodextrin module | Maltotriose, maltotetraose, disaccharides | Starch degradation and oligosaccharide availability |
| green | Aromatic aminoacid catabolites module | Indole-3-lactic acid, indole-3-acetaldehyde, tryptophol, phenyllactic acid, p-hydroxyphenyllactic acid | Aromatic amino-acid fermentation |
| cyan | Phosphatidylcholine module | PC 34:2, PC 36:3, PC 36:4, PC 16:0/18:2 | Membrane phospholipid composition |
| brown | Lysophospholipid turnover module | LPC 18:2, LPC 18:1, LPC 16:0, LPE 18:2, LPG 18:2 | Lysophospholipid remodeling |
| blue | Flavonoid/phenolic module | Tricin, apigenin, myricetin, isovitexin, sinapoyl derivatives | Plant polyphenol and phenylpropanoid chemistry |
| black | Phenylpropanoid precursor module | Phenylalanine, trans-cinnamic acid, methionine | Aromatic amino-acid precursor metabolism |

**Supplementary Table 6. KEGG pathway identifiers and pathway annotations used for defining aromatic aminoacid metabolism analysis.**

| KEGG pathway identifier | KEGG pathway annotation |
|---|---|
| map00350 | Tyrosine metabolism |
| map00360 | Phenylalanine metabolism |
| map00380 | Tryptophan metabolism |
| map00400 | Phenylalanine, tyrosine and tryptophan biosynthesis |

**Supplementary Table 7. Criteria and thresholds for biosynthetic gene cluster (BGC) classification.** Thresholds and decision criteria used to categorize BGCs as fragmented, known, known-like, or dark matter clusters.

| Category | Criterion | Threshold |
|---|---|---|
| Fragmented | Minimum region length | < 1,000 bp |
| | Near contig edge | Distance to edge = 0 bp |
| | Complete-like override (fraction) | ≥ 0.70 |
| | Complete-like override (absolute) | ≥ 2,500 bp |
| Known (MIBiG) | MIBiG hit present | Yes |
| | Percent identity | ≥ 0 (permissive) |
| | Coverage | ≥ 0 (permissive) |
| | E-value | ≤ 1e300 |
| Known-like (uncurated) | ClusterBlast mean identity | ≥ 70% |
| | ClusterBlast mean coverage | ≥ 70% |
| | ClusterBlast cumulative score | ≥ 1,000 |
| | SubClusterBlast cumulative score | ≥ 500 |
| Dark matter | none | No criteria above met |
